# Exon architecture and alternative splicing program a cellular address book in the disordered tail of the kinase CDKL5

**DOI:** 10.64898/2026.12.17.773390

**Authors:** Andrea Colarusso, Ashish Joshi, Keren Lasker

## Abstract

Kinase localization controls access to substrates and regulatory partners. Long disordered tails flanking kinase domains carry several targeting elements, but how they combine, and whether splicing can do more than add or remove an element, is untested. Here we show that the disordered tail of CDKL5, the kinase mutated in CDKL5 deficiency disorder, links regional chemistry to compartmental localization and short linear motifs to specific protein partners. Its exon boundaries preferentially coincide with changes in charge, a pattern that extends across human kinase disordered regions. A basic stretch encoded by a constitutive exon, Ex16, directs the protein to the nucleus and nucleolus, but when combined with an alternatively spliced neighboring exon, Ex17, it becomes a membrane anchor released within minutes of protein kinase C activation. Inclusion of that exon therefore expands the functions supported by a retained targeting element. Proximity proteomics of the isoform lacking Ex17 reveals CDKL5 proximity to cell junctions, centrosomes and DNA repair factors, as well as to RNA granules following stress, identifying protein neighborhoods beyond the splice-dependent membrane-targeting module. A catalytically inactive mutant largely retains its localization, its protein neighbors and its effects on ZO-2 and YAP1, but fails to phosphorylate RC3H1, separating the scaffolding and catalytic functions of the kinase. Together, these findings reveal how sequence context and alternative splicing diversify kinase targeting by expanding the functions supported by retained disordered sequences.

## Introduction

Many proteins in a cell carry sequences that match a given kinase’s phosphorylation motif, yet the kinase acts on only a subset of them. Recruitment to a particular compartment helps confer this selectivity by bringing the kinase within reach of some substrates while limiting access to others^1^. In some kinases, intrinsically disordered regions (IDRs) flanking the catalytic domain mediate this recruitment through short motifs that bind scaffold proteins. For example, CEP164 binds a motif in the C-terminal tail of tau tubulin kinase 2 (TTBK2) and recruits the kinase to the mother centriole, where it initiates cilium assembly^2^. A disordered tail hundreds of residues long can accommodate several targeting elements. How these elements cooperate or compete to favor one cellular destination over another, and how the resulting pattern of protein interactions changes during stress, remain poorly understood.

Cyclin-dependent kinase-like 5 (CDKL5) is a widely expressed serine/threonine kinase^3,4^. Loss-of-function variants in the X-linked CDKL5 gene cause CDKL5 deficiency disorder (CDD), a developmental and epileptic encephalopathy characterized by seizures that typically begin in the first months of life and by severe delays in motor and cognitive development^5^. In neurons, CDKL5 regulates dendritic microtubule dynamics by phosphorylating the microtubule-associated protein MAP1S^6,7^. At excitatory synapses, a C-terminal PDZ-binding motif anchors CDKL5 to postsynaptic scaffolds such as PSD-95, an interaction that supports dendritic spine development^8,9,10^, and regulates excitation by phosphorylating the Cav2.3 channel^11^. In dividing cells, CDKL5 localizes to centrosomes during mitosis and to the midbody during cytokinesis. Its depletion disrupts spindle organization and cytokinesis^12^. CDKL5 also redistributes in response to cellular signals. In hippocampal neurons, activation of extrasynaptic NMDA receptors drives CDKL5 from the nucleus into the perinuclear cytoplasm^13^. At DNA breaks in actively transcribed genes, CDKL5 phosphorylates transcriptional regulators and helps silence transcription near the lesion, as shown in U2OS cells^14^. CDKL5 is therefore more than a neurodevelopmental protein. It is broadly expressed^4^, and CDD presents with peripheral features, including gastrointestinal dysfunction, hypotonia and likely reduced bone density, that are usually attributed to central nervous system dysfunction but may partly reflect a direct requirement for CDKL5 in other tissues^15,16,17,18^.

CDKL5 harbors an N-terminal kinase domain and a C-terminal IDR (or tail)^19^. The long C-terminal IDR is a candidate for directing CDKL5 to different cellular sites. In the predominant brain isoform, the IDR spans 660 residues, more than twice the length of the approximately 300-residue N-terminal catalytic domain. Indeed, the tau tubulin kinases TTBK1 and TTBK2 share this architecture, and both proteins are enriched in the human cerebral cortex^20,21^. In addition to its postsynaptic targeting motif, the CDKL5 tail contains signals for nuclear import and export^22,23^. Nine exons encode the IDR, and alternative splicing generates four widely expressed isoforms^4^. These isoforms offer a natural test of how changing one segment of the tail alters the distribution of the same catalytic domain.

Here we identify a cellular address book in the CDKL5 IDR that accounts for the main features of its basal localization. In U2OS cells, the isolated IDR reproduces the broad cytoplasmic distribution and nucleolar enrichment of full-length (FL) CDKL5, while the catalytic domain tunes the extent of nuclear and nucleolar partitioning. Several exon boundaries coincide with changes in local charge, a pattern that extends more broadly across 266 IDRs in the human kinome. Conserved short motifs in the CDKL5 IDR match proteins detected by proximity labeling, including the mismatch repair factor MLH1 and the junctional scaffolds ZO-1 and ZO-2. The basic segment encoded by exon 16 promotes nuclear and nucleolar accumulation. When alternative splicing includes the neighboring exon 17, the two segments also cooperate to target CDKL5 to the cell cortex.

The cellular addresses occupied by a single CDKL5 isoform also change with stress. During sodium arsenite exposure, CDKL5 loses proximity to centrosomal and junctional proteins, and during recovery it colocalizes with stress granules and P-bodies and increases its proximity to proteins shared between these RNA granules, including proteins already near the kinase before stress. Kinase-dead CDKL5 retains a broadly similar neighborhood throughout this cycle, differing from wild type only at the level of compartment-associated protein sets. Together, these results support long disordered tails as dynamic address books, in which motifs, regional chemistry and exon architecture jointly determine where a kinase goes. Much of this information is separable from catalysis, which distinguishes CDD variants that inactivate CDKL5 from those that remove it.

## Results

### The CDKL5 IDR is a major determinant of CDKL5 basal localization

Alternative splicing of CDKL5 pre-mRNA generates five protein isoforms, CDKL5_1 to CDKL5_5. The CDKL5_1-4 isoforms are expressed across multiple tissues, with CDKL5_1 being the most abundant in the brain, whereas CDKL5_5 expression is largely restricted to adult testis^4^. We therefore focused on the first four CDKL5 isoforms, using CDKL5_1 as the reference protein, hereafter referred to as CDKL5 unless otherwise indicated (**Fig. 1a**).

**Fig. 1.**
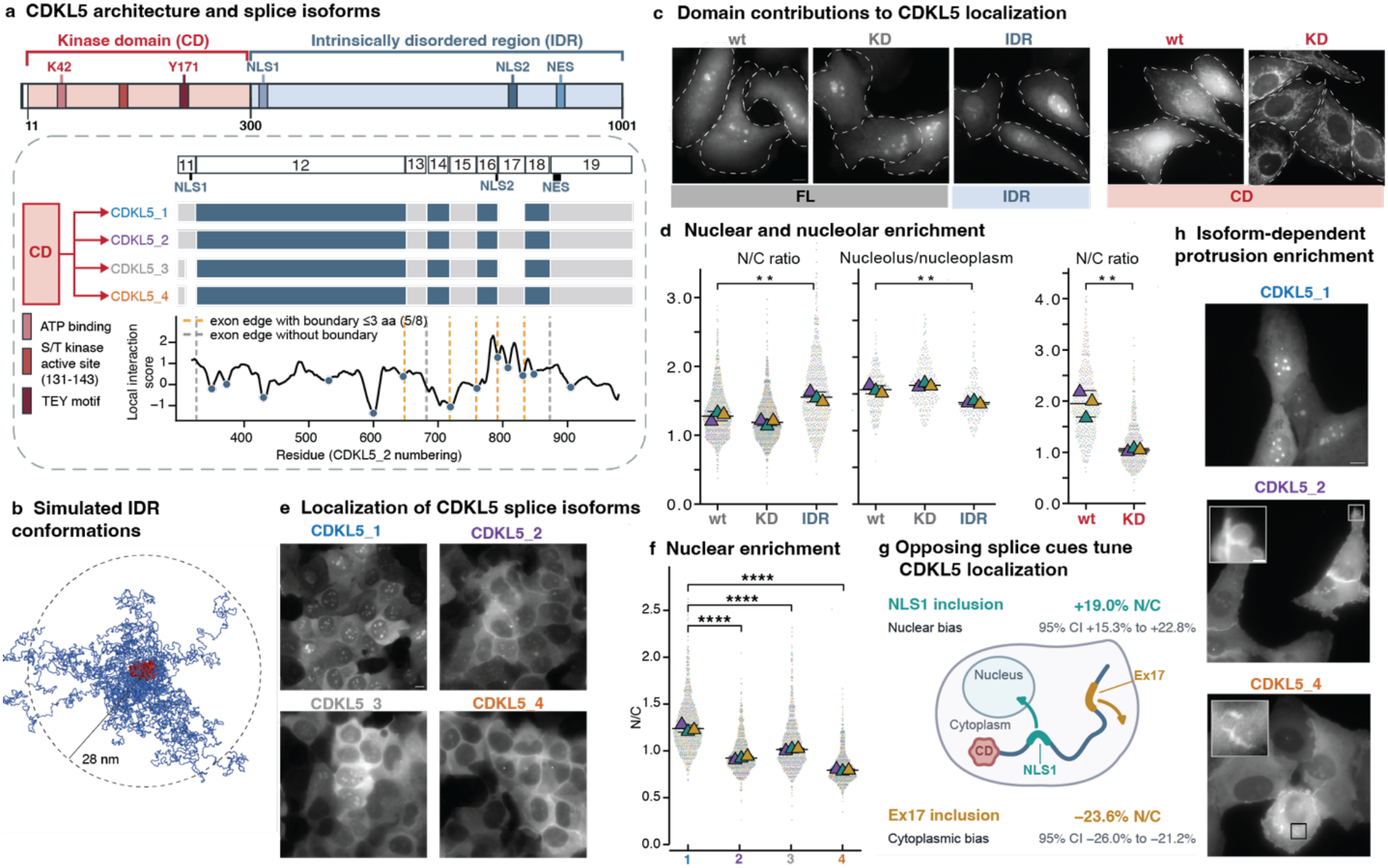
The IDR is a major determinant of basal CDKL5 localization. **a** CDKL5 protein architecture (top), exon organization within the IDR of four splicing isoforms (middle), and local interaction score derived from homotypic intermolecular interaction maps (bottom). Key residues essential for kinase activity and IDR motifs that mediate nuclear import and export signals are highlighted. Residue coordinates are referred to CDKL5_2. Blue circles mark local score minima; vertical dashed lines indicate exon boundaries, with those near minima highlighted in yellow. **b** Overlay of 20 conformations from a CALVADOS simulation ensemble^28^ of the CDKL5 IDR (residues 298-960; blue), aligned on the kinase domain (CD; red). The dashed circle marks a 28-nm radius enclosing 95% of the simulated IDR bead positions. **c** Representative epifluorescence images of U2OS CDKL5 KO cells stably expressing mSc-tagged FL CDKL5, the isolated IDR, or the isolated CD. WT and KD variants are shown for FL and CD constructs. Dashed lines indicate cell outlines. **d** N/C fluorescence ratios for FL and IDR constructs (left), nucleoli-to-nucleoplasm ratios for the same variants (middle) and N/C ratios for CD constructs (right). **e** Representative epifluorescence images of confluent U2OS CDKL5 KO cells stably expressing each of the four mSc-tagged isoforms. **f** N/C ratios for the isoforms shown in **e**. **g** Model of opposing splice-dependent effects on CDKL5 localization. NLS1 inclusion promotes nuclear accumulation, whereas Ex17 inclusion favors cytoplasmic localization. Percentage changes in the N/C ratio and 95% confidence intervals were estimated from an additive model of log₂(N/C) across the four isoforms (**Methods**). **h** Representative images of cells expressing CDKL5_1, CDKL5_2, and CDKL5_4 in low-density cultures. Boxes and enlarged insets highlight CDKL5 accumulation in cellular protrusions. In **d** and **f**, colors distinguish three biological replicates. Triangles represent the median in each sample; the long horizontal bar is the mean of the dish medians and the short bars are ±1 SD of those medians. Statistical comparisons in **d** and **f** used one-way ANOVA on log-transformed ratios followed by Dunnett’s multiple-comparisons test, with FL-WT, CD-WT, and CDKL5_1 as the reference groups for FL/IDR, CD, and isoform comparisons, respectively. **P < 0.01; ****P < 0.0001. Scale bars in **c**, **e**, and **h**, 10 µm. Insert scale bar in **h**, 2 µm.

To identify the main regions of CDKL5 that determine its subcellular localization, we first considered its bipartite architecture. CDKL5 comprises an N-terminal catalytic domain (CD; aa 11-300) with an ATP-binding pocket, a serine/threonine kinase active site and an autophosphorylation site, and an extended C-terminal IDR (aa 301-960 for CDKL5_1 and 301-1001 for the longest isoform, CDKL5_2) containing at least two putative nuclear localization signals (NLS1 and NLS2), and a nuclear export signal (NES; **Fig. 1a**) ^22,23^. Coarse-grained simulations showed that the long IDR samples a broad conformational ensemble around the compact kinase domain and accounts for most of CDKL5’s spatial extent (**Fig. 1b**; **Fig. S1a**). To determine how these regions contribute to basal localization, we generated mScarlet (mSc)-tagged constructs encoding full-length (FL) CDKL5, the isolated CD, or the isolated IDR and examined their localization in proliferating U2OS CDKL5 knockout cells^24^. FL and CD constructs were expressed as wild-type (WT) and kinase-dead (KD) forms, the latter carrying the pathological K42R substitution, which abrogates ATP binding ^25,26^. All constructs were stably expressed using an inducible lentiviral expression system in U2OS CDKL5-knockout cells.

Under basal conditions, FL-WT, FL-KD, and the isolated IDR exhibited similar overall localization patterns, with broad cytoplasmic distribution and enrichment in nuclear foci (**Fig. 1c**). Colocalization with recombinant GFP-NPM1 identified these nuclear foci as nucleoli (**Fig. S1b**). Quantitative analysis nevertheless showed differences between the IDR and FL proteins: the isolated IDR had a higher nuclear-to-cytoplasmic (N/C) ratio and a lower nucleoli-to-nucleoplasm ratio than FL-WT. FL-WT and FL-KD showed no detectable differences in either ratio (**Fig. 1d**). The isolated CD showed a distinct localization pattern. Both CD-WT and CD-KD were depleted from the nucleoli and instead appeared enriched in mitochondria (**Fig. 1c**), with COX8-GFP colocalization supporting this assignment (**Fig. S1c**). CD-WT also showed greater nuclear enrichment than CD-KD, which was distributed more evenly between the nucleus and cytoplasm (**Fig. 1d**). Together, these findings identify the IDR as the major determinant of basal CDKL5 localization. The IDR is sufficient to reproduce the nucleolar accumulation of the FL protein, whereas the catalytic domain contributes to the extent of nuclear and nucleolar enrichment. The similar distributions of FL-WT and FL-KD further suggest that CDKL5 kinase activity is dispensable for basal localization.

### Exon organization dictates compositional biases and subcellular localization of CDKL5 isoforms

Having established that the IDR is a significant determinant of basal CDKL5 localization, we next asked how alternative splicing of this region influences the subcellular targeting of CDKL5. The IDRs of CDKL5 isoforms 1-4 are encoded by exons 11 to 19, with differences arising from two alternative splicing events (**Fig. 1a**, middle panel). An alternative 5’ splice site within exon 11 (Ex11) removes a 17 aa region containing NLS1 from CDKL5_3 and CDKL5_4. A second event controls inclusion of Ex17 (41 aa), which is present only in CDKL5_2 and CDKL5_4^4^. NLS2 lies within the short Ex16 (33 aa), which is shared by all isoforms.

This led us to ask whether short IDR exons encode chemically distinct segments. Using FINCHES, we computed a homotypic interaction map of the CDKL5_2 IDR (residues 298-1001) with a 15-residue sliding window (**Fig. S2a**)^27^. We collapsed this map into a one-dimensional profile of the interaction parameter (ε) by averaging a 15X15 block adjacent to the diagonal at each residue *r*. Each block contains the predicted interactions between the 15 windows centered immediately upstream of *r* and the 15 windows centered at *r* and the following 14 residues (**Fig. S2a** squares and **Methods**). Minima of this profile identify positions with locally more favorable predicted interactions, reflecting increased attraction or reduced repulsion (**Fig. 1a** bottom panel). Using a minimum prominence of 0.25 ε, five of the eight exon edges lay within three residues of an ε minimum, including both junctions flanking the alternatively spliced Ex17. This overlap exceeded expectations under three null models (p = 0.0014-0.0091; **Fig. S2b**) and coincides with shifts in net charge (**Fig. S2c**). Together, these observations suggest that the short IDR exons of CDKL5, including the alternatively spliced Ex17, delimit electrostatically distinct segments. We therefore deleted individual exons selected based on their predicted modularity, alternative splicing, or known localization signals.

Tagged splicing isoforms were first examined in high-density cultures (**Fig. 1e**). Three features were apparent. First, the two Ex17-containing isoforms, CDKL5_2 and CDKL5_4, showed cortical enrichment at cell-cell contacts. Second, CDKL5_1 showed the strongest nuclear accumulation. Third, all four isoforms retained nucleolar localization to varying degrees.

Quantification of N/C ratios revealed the hierarchy CDKL5_1 > CDKL5_3 > CDKL5_2 > CDKL5_4 (**Fig. 1f**). An additive model of log₂(N/C), estimated that NLS1 inclusion increases N/C by 19.0%, whereas inclusion of Ex17 decreases it by 23.6%, with CDKL5_3 as the reference (**Fig. 1g**). Adding an interaction term bounded any departure from independence to −4.6% (95% CI, −9.8% to +0.9%). The two elements therefore act in opposite directions and, within that bound, independently. Thus, the NLS-1 containing segment of Ex11 and Ex17 make opposing and largely additive contributions to CDKL5 distribution, Ex11 increasing nuclear accumulation and Ex17 increasing cytoplasmic/membrane localization.

To determine whether CDKL5_2 and CDKL5_4 membrane enrichment reflected recruitment to cell junctions or more general association with the cell cortex, we examined the isoforms in low-density cultures (**Fig. 1h**). CDKL5_1 did not show pronounced peripheral enrichment. By contrast, CDKL5_2 and CDKL5_4 did. Beyond the expected enrichment at cell contacts, these isoforms showed bright signals in isolated cells at dynamic membrane protrusions (inserts in **Fig. 1h**). Their peripheral localization therefore did not require cell-cell contacts and is more consistent with general cortical enrichment rather than selective recruitment to cell junctional complexes.

Ex17 inclusion is highest in peripheral epithelial and endothelial tissues **(Fig. S2d,e**), so the membrane-anchored form is largely a non-neuronal CDKL5, and a non-neuronal cell line is the appropriate setting in which to characterize it. The correlation between Ex17 inclusion and cortical enrichment identified Ex17 as a candidate determinant of this localization pattern. Notably, CDKL5_2 showed lower nuclear accumulation than CDKL5_1 despite retaining both NLS1 and NLS2, suggesting that the Ex17-containing region can oppose or compete with nuclear accumulation. However, because Ex17 is embedded within the surrounding IDR sequence, this isoform comparison alone does not establish whether Ex17 acts independently or cooperates with neighboring exons. Furthermore, the tissue specificity typical of Ex17 inclusion in mature mRNAs suggests that CDKL5_2 and CDKL5_4 might have specialized functions in peripheral tissues.

### Ex16 and Ex17 cooperate in membrane targeting

The Ex17-containing isoforms CDKL5_2 and CDKL5_4 exhibit high cortical enrichment and lower nucleoplasmic accumulation, even when all nuclear localization signals are preserved (as in CDKL5_2, **Fig. 1a**). Hence, we hypothesized that the residues encoded by Ex17 target the protein to the membrane and compete with its nuclear localization. To assess this aspect, we designed multiple mCherry (mCh) fusions to CDKL5 IDR segments encompassing different combinations of Ex16-17-18 and the NES-containing segment of Ex19. This continuous amino acid stretch contains NLS2 in Ex16, the putative membrane-addressing signal in Ex17, and a NES in Ex19. Since membrane accumulation of CDKL5_2 and CDKL5_4 looked evident in protrusions like apical membrane ruffles (**Fig. 1h**), we imaged these mCh variants at two focal planes, the central area (**Fig. 2a**, top panel) and the top area (**Fig. 2a**, bottom panel). mCh-Ex17 looked indistinguishable from mCh with no appreciable membrane accumulation, while mCh-Ex16-17-18-NES was enriched at the membrane both in the middle and top areas. mCh-Ex16-17-18 accumulated in apical membrane ruffles but showed reduced cortical enrichment in the central plane. The NES may therefore act indirectly by increasing the cytoplasmic pool available for cortical binding. mCh-Ex16-17 still exhibited cortical enrichment, while mCh-Ex17-18-NES showed no appreciable membrane enrichment, suggesting that Ex16 and Ex17 contain the minimal elements for membrane targeting. As expected, mCh-Ex16-18, which skips Ex17 like in CDKL5_1 and CDKL5_3, was excluded from the membrane (**Fig. 2a**).

**Fig. 2.**
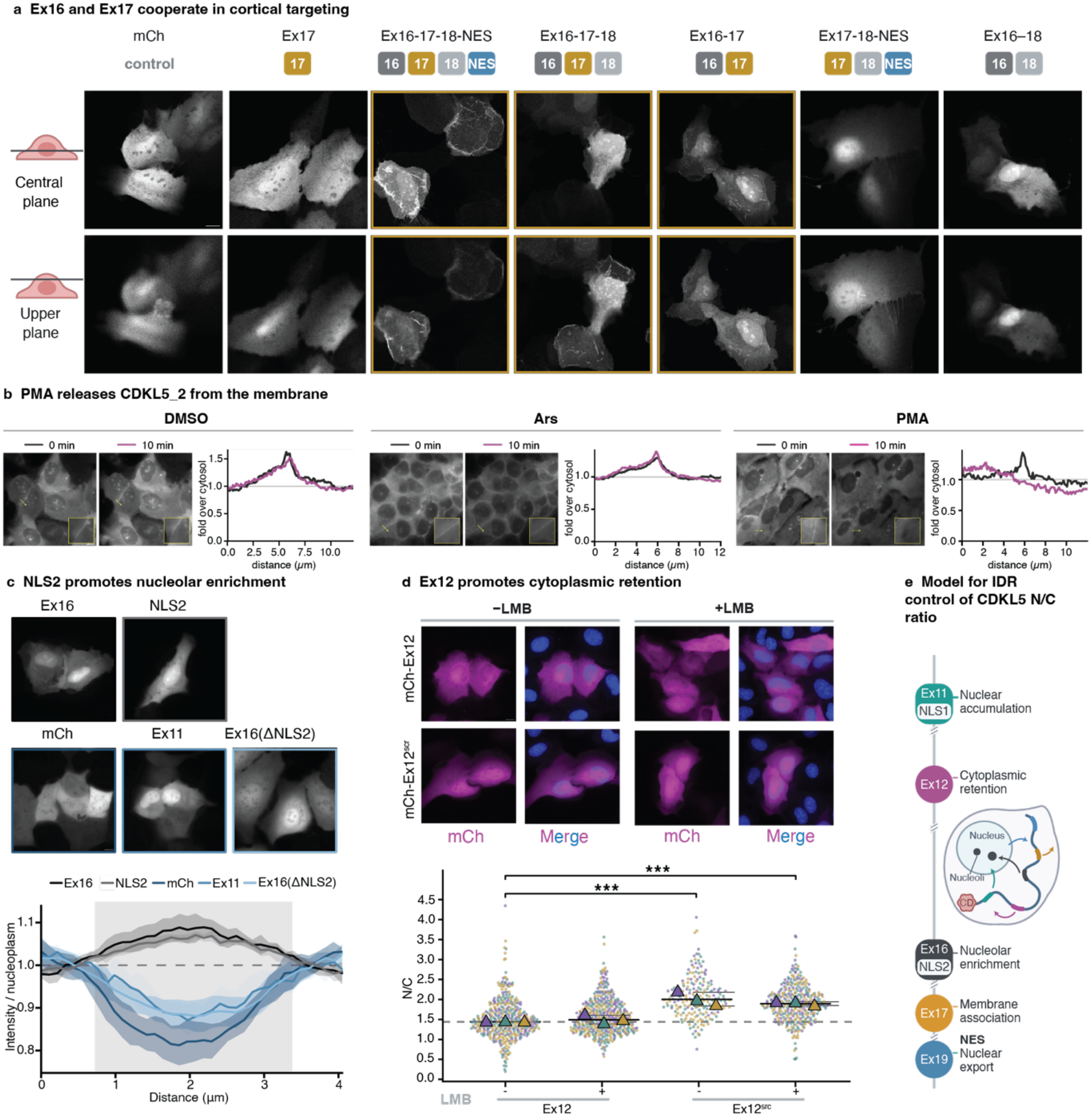
Exon-encoded regions contribute to membrane, nuclear, nucleolar, and cytosolic targeting. **a** Ex16 and Ex17 cooperate in cortical targeting. Representative confocal fluorescence images of U2OS cells transiently expressing the indicated mCh fusion constructs or mCh alone. Schematics above the images indicate the exon-encoded regions present in each construct. Images are shown at central and upper focal planes; gold outlines highlight constructs showing cortical enrichment. **b** Phorbol ester stimulates CDKL5_2 depletion from the plasma membrane. CDKL5 knockout U2OS cells stably expressing CDKL5_2-mSc were treated with DMSO (left), arsenite (middle) or PMA (right) for 10 min. Fluorescence intensity across two contiguous cells (arrows) was normalized to cytosolic intensity. The intensity profiles across two cells for each replicate (n = 3) are represented in black and magenta at 0 and 10 min after treatment, respectively. **c** NLS2 promotes nucleolar enrichment. (left) Epifluorescence microscopy of mCh fusion variants to assess nucleolar targeting. (right) Intensity profiles along 4.0 µm line scans crossing individual nucleoli, normalized to the mean intensity of the flanking nucleoplasm for each scan. Gray shading marks the central window spanning the nucleolus. Lines show the mean of n = 5 cells per construct; shaded bands indicate ± 1 SD. The dashed horizontal line marks a normalized intensity of 1. **d** (top) Ex12 promotes cytoplasmic retention. Representative epifluorescence microscopy of mCh fusion variants to assess cytoplasmic retention in the absence and presence of LMB. (bottom) Quantification of N/C ratios using ordinary one-way ANOVA with Dunnett’s multiple comparisons test after log transformation (reference: mCh-Ex12). Colors distinguish three biological replicates. Triangles represent the median in each sample; the long horizontal bar is the mean of the dish medians, and the short bars are ±1 SD of those medians. **e** Proposed contributions of distinct CDKL5 IDR regions to nucleolar and cytoplasmic partitioning. Ex12 promotes cytoplasmic retention, whereas NLS2 within Ex16 promotes nucleolar enrichment. ***p < 0.001. Scale bars, 10 µm.

Altogether, these results indicate that neither exon acts alone: Ex17 is required but inactive in isolation, Ex16 alone does not confer cortical enrichment, and only Ex16-17 is sufficient. Cortical targeting therefore requires the Ex17 segment together with the adjacent NLS2-containing basic patch of Ex16. This would also explain why CDKL5_2 and CDKL5_4 have lower nuclear localization than the other variants: in these isoforms, Ex16 works both as NLS2 and as a membrane-targeting sequence in conjunction with Ex17.

To identify the sequence determinants underlying cooperative cortical targeting by Ex16 and Ex17 (**Fig. 2a**), we introduced mutations into these regions (**Fig. S3a**). Scrambling Ex16 eliminated cortical enrichment, indicating that sequence organization contributes to targeting. Replacing the six lysines of NLS2 with alanines likewise abrogated membrane targeting, supporting a dual role for NLS2 in nuclear localization and membrane targeting (**Fig. S3b**). Within Ex17, replacing dispersed lysines with alanines or substituting the leucine and phenylalanine residues in a hydrophobic patch (LFPLF) with serines reduced cortical enrichment (**Fig. S3b**). Colocalization with constitutively active Rac1, to induce membrane ruffling and better visualize membrane enrichment^29^, further confirmed that the above-listed mutations impair Ex16-17 cortical localization (**Fig. S4**). Together, these results show that cortical targeting depends on both positively charged and hydrophobic residues within Ex16-17.

Membrane association through combined basic and hydrophobic interactions can be regulated by phosphorylation. In MARCKS and in K-Ras4B, phosphorylation by protein kinase C (PKC) reduces the net positive charge of the basic region and promotes release from the plasma membrane^30,31^. Because Ex16 and Ex17 together provide this architecture, we asked whether CDKL5 membrane association responds to stimulation of this signaling pathway. We therefore treated cells with phorbol 12-myristate 13-acetate (PMA), a phorbol ester that activates PKC by mimicking the endogenous lipid second messenger diacylglycerol^32^. PMA treatment reduces CDKL5_2 enrichment at the plasma membrane within minutes, whereas DMSO and arsenite treatment produced no comparable reduction (**Fig. 2b, S3c**). This rapid redistribution suggests that CDKL5 membrane association may be dynamically regulated by lipid-linked signaling.

### Ex16 codes for nucleolar localization

All CDKL5 isoforms showed nucleolar localization, with the extent of accumulation varying with their overall nuclear abundance (**Fig. 1e**). To identify the IDR element responsible for nucleolar enrichment, we compared mCh fusions to Ex11 and Ex16, which contain NLS1 and NLS2, respectively. Both fragments increased nuclear accumulation, but only Ex16 conferred nucleolar enrichment (**Fig. 2c**). NLS2 alone was sufficient for nucleolar enrichment, whereas deleting it from Ex16 abolished this activity, identifying NLS2 as a dual nuclear and nucleolar localization signal (hereafter NLS2/NoLS).

Nucleolar enrichment nevertheless persisted in both CDKL5(ΔEx16) and CDKL5(ΔEx12-19), which retains the kinase domain and NLS1-containing Ex11 (**Fig. S3d**). These results demonstrate that Ex16 NLS2/NoLS is sufficient to direct nucleolar targeting, but its removal does not abolish nucleolar accumulation of CDKL5. The kinase domain can partition into the nucleoli, probably via interaction with resident binders, which may justify why the IDR has an altered nucleoli/nucleoplasm ratio in comparison with the FL variants (**Fig. 1d**).

### Ex12 encodes a cryptic cytosolic retention signal

Next, we asked whether regions of the CDKL5 IDR beyond the known NES in Ex19 also contribute to cytoplasmic accumulation. We focused on Ex12 because compositional analysis highlighted it as a potentially multifunctional region (**Fig. 1a**). LocNES identified a low confidence NES-like motif near the C-terminus of the Ex12-encoded sequence^33^. Since the motif diverges from the consensus for CRM1-dependent nuclear export, we named it Cytoplasmic Retention Signal (CRS, **Fig. S3e**, top).

Deleting either the Ex12 motif or Ex19 NES increased the nuclear accumulation of mCh-CDKL5, as did deleting Ex12 entirely or both motifs together (**Fig. S3e**). Consistent with this, mCh fusions confirmed cytoplasmic retention associated with Ex12 (mCh-Ex12), but not with a scrambled variant (mCh-Ex12scr). However, CRM1 inhibition with leptomycin B (LMB) did not affect cellular localization of either variant (**Fig. 2d**). This result suggests that Ex12 either harbors an unconventional NES, or a CRS that causes cytoplasmic accumulation via binding with specific partners. Together, these results support a model in which distinct IDR regions direct CDKL5 partitioning: Ex12 promotes cytoplasmic retention, whereas NLS2/ NoLS within Ex16 promotes nucleolar enrichment (**Fig. 2e**).

### Mapping CDKL5 proximity and proximal phosphorylation by compartment, stress phase and kinase activity

Our data show that CDKL5 is broadly distributed in the cell, that catalytic activity is largely dispensable for regulating cellular localization, and that the IDR plays a major role in directing the protein to different compartments (i.e., nucleoplasm, cytoplasm, nucleoli, and cellular cortex). At this point, we wanted to determine which partners CDKL5 engages, how they change dynamically after a stimulus, and whether catalytic activity is dispensable once the cell is stressed. To answer these questions, we used multiple proximity labeling experiments as a tool to probe the CDKL5 proxiome (**Fig. S5a**).

First, we used two complementary miniTurbo (mT) proximity-labeling^34^ designs to separate compartment-specific associations from differences associated with kinase activity. For compartment-specific profiling, CDKL5-mT fusions were directed to the nucleus or cytosol using an NLS or NES and compared with correspondingly targeted mT controls lacking CDKL5 (**Fig. S5a,** left). Second, to probe dynamical changes, the cell lines were subjected to sodium arsenite (Ars) stress, which is reversible and allowed the resolution of the CDKL5 WT proxiome in three phases: basal, stress, and recovery (**Fig. S5b)**. Third, for activity-dependent profiling, untargeted WT and KD CDKL5-mT fusions were compared directly (**Fig. S5a**, right). Having already defined the compartment-specific proxiomes with the first experiment, WT and KD samples were directly compared without spatial references to maximize sensitivity for the detection of small differences. While the segregated proxiome experiments were only used to isolate, identify and quantify proximal proteins to each bait, the WT vs KD experiment was also used to quantify differential phosphosites on proximal proteins **(Fig. S5c**). This design allows us to identify two classes of CDD-associated aberrations: changes in proxiome composition reflecting mislocalization or altered binding, and changes in the phosphorylation state of proximal proteins, whether due to the loss of direct CDKL5-dependent phosphorylation or to broader pathway-level dysregulation.

### The basal cytosolic CDKL5 proxiome is enriched in centrosomal and junctional scaffold proteins

Epifluorescence imaging confirmed the expected localization of each protein variant in the four cell lines used for compartment-specific proximity labeling (**Fig. S6a**). The free-mT controls initially showed higher expression that led to stronger biotinylation signals than the CDKL5 fusions (**Fig. S6b**). We therefore matched bait and control expression levels by fluorescence-activated cell sorting (FACS) before every preparative experiment (**Fig. S6c**). Coomassie-stained gels show the streptavidin-enriched samples prepared for cytosolic and nuclear proteomics (**Fig. S6d,e**).

Under basal conditions, 345 proteins were significantly enriched over the compartment-matched control (log₂FC ≥ 0.58, q_mod < 0.05; **Supplementary Data 1**). Of these, the 164 highest-confidence hits (log₂FC > 1) resolved into three main clusters (centrosome/cilia, plasma membrane, and cell junction), and four minor clusters (cytoskeleton, nucleoli, lamellipodia, and protein homeostasis) (**Fig. 3a**). The centrosomal cluster was the largest and contained the direct CDKL5 substrate CEP131^24^ consistent with the established role of CDKL5 at cilia and in cell division^12,35^. The junctional cluster is the more informative one. It contains canonical tight junction, adherens junction, and desmosomal components, together with the direct substrate DLG5^24^.

**Fig. 3.**
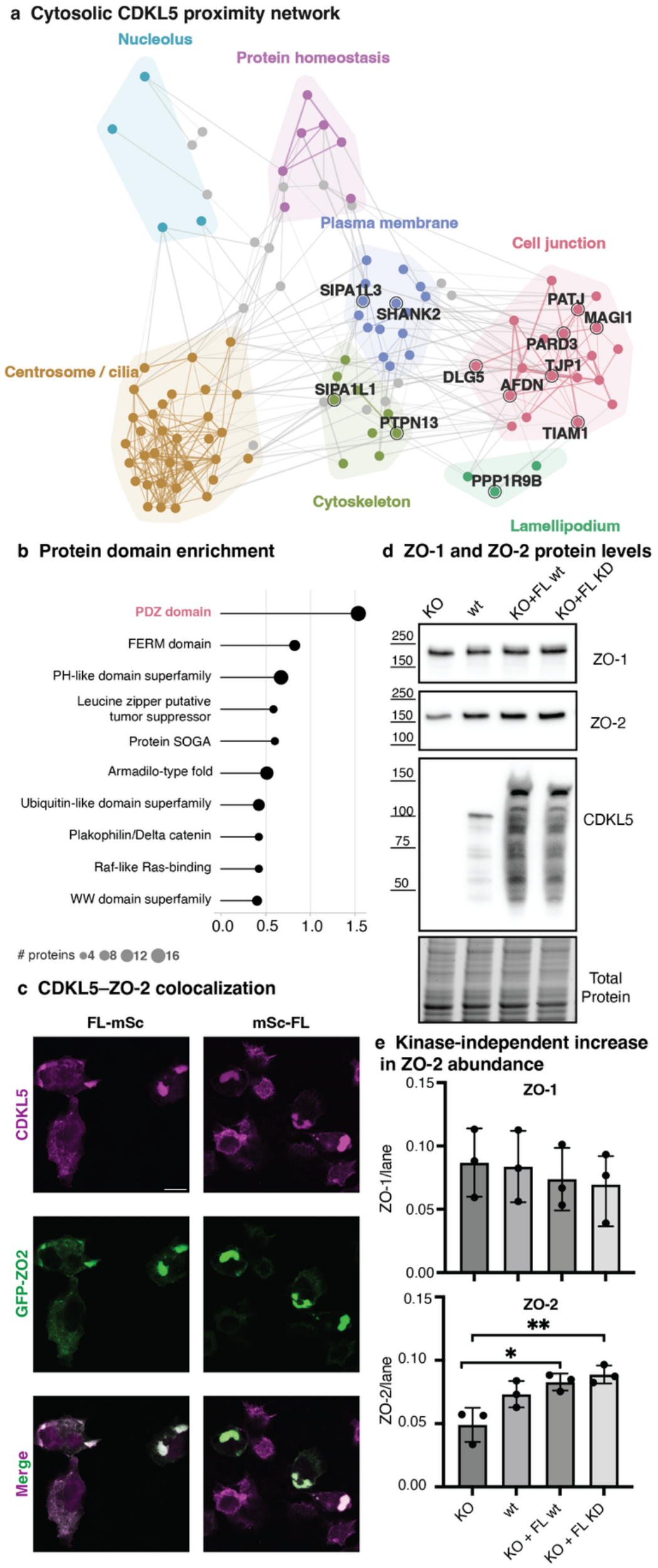
CDKL5 proxiome in the cytosol|. **a** High-confidence proximity interaction network (log₂FC ≥ 1, q_mod < 0.05) surrounding cytosolic CDKL5 using STRING Cellular Component scores. Edge thickness indicates association confidence. Nodes are colored by Gene Ontology Cellular Component annotations; only groups containing at least three proteins are colored, with remaining nodes shown in gray as unassigned. **b** STRING Protein Domains analysis (InterPro) of cytosolic proximal proteins ranked based on the Signal feature, i.e. the weighted harmonic mean between the observed/expected ratio and -log(FDR). **c** HEK293T cells were co-transfected with GFP-ZO-2 and either FL-mSc or mSc-FL. Scale bar, 10 µm. **d** Immunoblot analysis of lysates from U2OS WT, CDKL5 KO, and CDKL5 KO with the addback of either FL WT or FL KD. α-ZO-1, α-ZO-2, and α-CDKL5 antibodies were used to detect junctional proteins and CDKL5, while stain-free detection was used for total protein normalization. **e** Densitometric quantification of ZO-1 (top) and ZO-2 (bottom), normalized to total protein. Statistical significance was assessed by one-way ANOVA followed by Tukey’s multiple-comparisons test (n = 3). Asterisks indicate significant differences in ZO-2 abundance. *, adj. p < 0.05; **, adj. p < 0.01.

Domain enrichment highlighted two modes of membrane association (**Fig. 3b**). PDZ domains were the most overrepresented class (15/151, FDR 5.8 × 10⁻⁸) and occurred in scaffolds that engage the cytoplasmic tails of transmembrane proteins. FERM and the PH-like superfamily, which mediate direct lipid binding, were also enriched. CDKL5 is therefore embedded in membrane-apposed scaffolds in two ways, through direct phospholipid binding and through transmembrane protein tails^36^.

The Hippo pathway integrates signals from cell junctions and the cytoskeleton to regulate cell proliferation through the transcriptional coactivators YAP1 and WWTR1^37^. In the CDKL5 proxiome, Hippo regulators were distributed across the junctional and cortical clusters, but the core kinase cassette was absent, and YAP1 and WWTR1 were depleted relative to the control^38^. The cytosolic proxiome therefore meets Hippo signaling at its junctional input rather than at the kinase core.

The PDZ enrichment is notable because CDKL5 ends in a canonical PDZ-binding motif, ^958^TAL^9^^60^ ^9,10^. However, canonical PDZ recognition requires a free terminal carboxylate, so the C-terminal mSc fusion is expected to occlude this motif. Nevertheless, both FL-mSc and mSc-FL were recruited to GFP-ZO-2-positive condensates in HEK293T cells^39^ (**Fig. 3c**). Assuming the C-terminal tag occludes the motif, this indicates that the PBM is not the only determinant of CDKL5 association with junctional scaffolds, consistent with reports at postsynaptic sites^10^.

We then asked whether this proximity has a functional consequence. Endogenous ZO-2 accumulated more in the presence of CDKL5, reaching significance when either WT or KD CDKL5 was re-expressed in the knockout U2OS cell line, while ZO-1 was unchanged across all conditions (**Fig. 3d,e**). CDKL5 may therefore stabilize some junctional proteins independently of its catalytic activity, although this should be tested in a cell type with mature junctions.

### Stress shifts cytosolic proximity toward RNA granules

Across the stress cycle, the CDKL5 cytosolic neighborhood was largely maintained: 247 of 448 proteins were proximal in all three conditions, and the condition-specific sets were small (**Fig. S7a**). Stress therefore redistributes emphasis within the existing neighborhood rather than exchanging partners. To resolve changes of that size, we ranked every protein by its change in enrichment relative to basal and tested gene sets on that quantity (**Supplementary Data 2**).

The categories that moved were those that define the resting proxiome (**Fig. S7b**). Centriolar, centrosomal and ciliary basal body terms fell in both phases and did not recover, and junctional and membrane terms fell during stress. Only one category moved in the opposite direction. Proximity to cytoplasmic ribonucleoprotein granule proteins rose during stress and reached significance at recovery. Condensate reference protein sets showed the same trend: the set shared between stress granules and P bodies was enriched at recovery but not during stress (**Fig. 4a**). Because the ranking includes every quantified protein, we asked whether the gain came from outside the proxiome. Restricting the comparison to the fourteen set members already proximal at basal, their median change at recovery was +0.15 against −0.06 for all other basal hits (p = 0.019, permutation test), so proteins CDKL5 already contacts move closer (**Fig. 4b**).

**Fig. 4.**
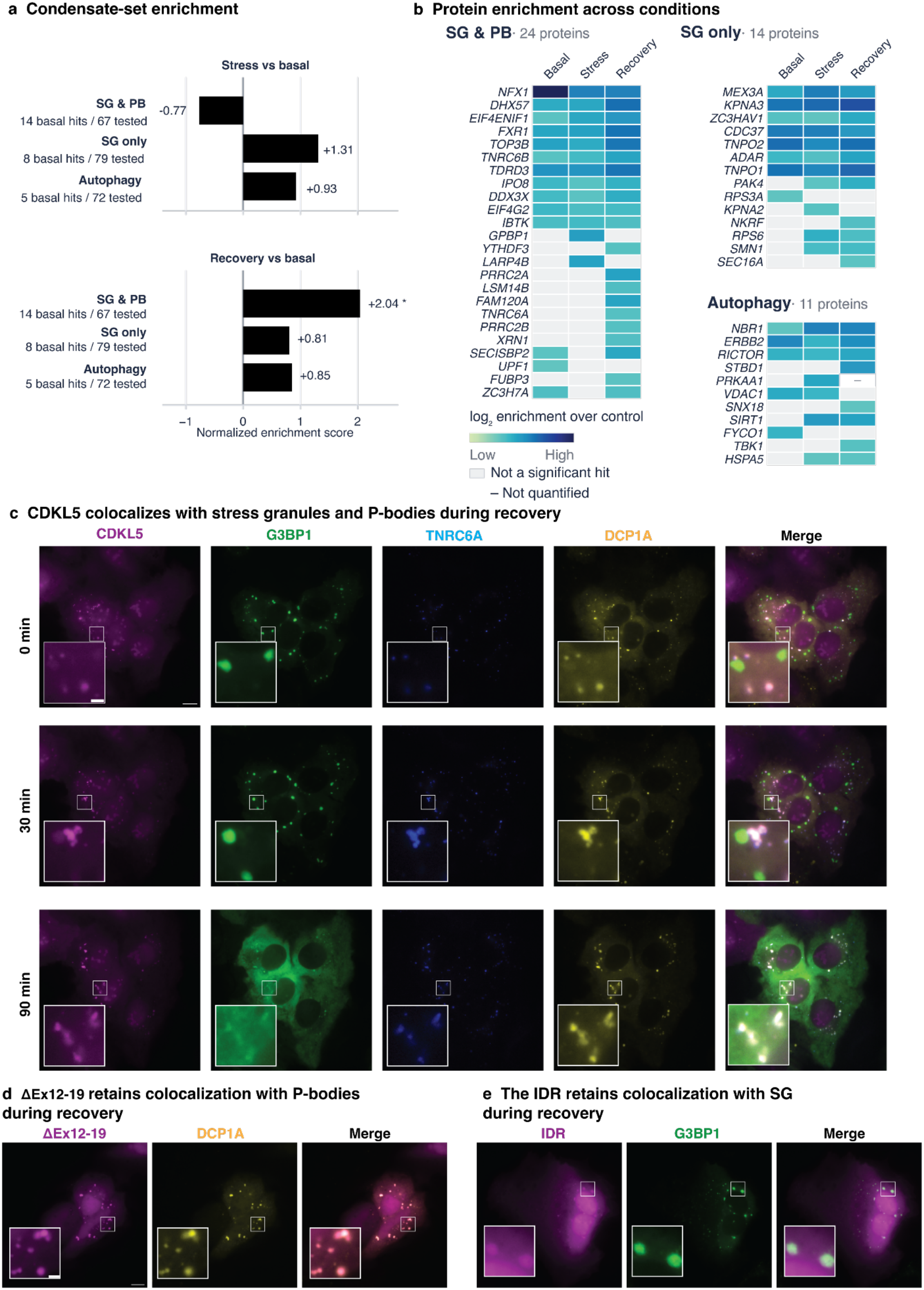
CDKL5 colocalizes with stress granules and P bodies, and its proximity to condensate proteins increases as they resolve|. **a** Targeted gene-set shift analysis of the cytosolic CDKL5 proxiome. Pre-ranked gene set enrichment analysis (fgsea) of three published reference sets, ranked on Δlog_2_FC (the change in CDKL5-versus-control enrichment relative to the basal condition) across all 1,779 quantified proteins. **(top)** stress versus basal; **(bottom)** recovery versus basal. Bars show the normalized enrichment score; labels give the number of set members that were CDKL5 hits at basal, and the number of set members quantified and tested (basal hits / tested). Benjamini-Hochberg correction was applied across the three targeted tests only. *Adjusted p < 0.05; SG & PB at recovery, adjusted p = 1.4 × 10⁻⁵, all other comparisons adjusted p ≥ 0.24. SG, stress granule; PB, P-body. **b** Log_2_ enrichment over the free mT control at basal, stress and recovery for every reference-set member that was a significant CDKL5 hit (log_2_FC ≥ 0.58, q < 0.05) in at least one condition. Within each set, proteins that were hits in all three conditions are listed first, followed by the remaining proteins, with each group ordered by the larger of |Δlog_2_FC| at stress and at recovery. Color encodes the log_2_ fold change over control in that condition on a linear scale from 0 to 2; grey, not a significant hit in that condition; –, not quantified in that condition. **c** Representative live epifluorescence images of full-length WT CDKL5–mSc (magenta) co-expressed with GFP-G3BP1 (green), mTagBFP2-TNRC6A (blue) and miRFP760nano-DCP1A (yellow) during recovery from Ars stress. CDKL5 accumulates in cytoplasmic puncta that overlap with TNRC6A- and DCP1A-positive bodies and G3BP1-positive stress granules. By 90 min, G3BP1 is largely diffuse, whereas CDKL5 remains associated with P-bodies. Insets show the boxed regions. **d** The isolated CDKL5(ΔEx12-19) colocalizes with DCP1A-positive P-bodies. **e** The isolated CDKL5 IDR colocalizes with G3BP1-positive stress granules. Scale bars, 10 µm; insets, 2 µm.

Live cell imaging showed that CDKL5 has a weak association with P-bodies at the end of the stress cycle (**Fig. S8a**) and colocalizes with both P-bodies and stress granules during recovery (**Fig. 4c**). Particularly, the kinase migrated with P-bodies in the perinuclear zone during the whole experiment, while association with stress granules was appreciable just before their dissolution (30 min row in **Fig. 4c**). The isolated CD fused with a short portion of the IDR, CDKL5(ΔEx12-19), also colocalized with DCP1A-positive P-bodies (**Fig. 4d**), and the isolated IDR colocalized with G3BP1-positive stress granules (**Fig. 4e**) during recovery from stress. Both regions therefore retain the capacity to associate with RNA granules when expressed outside the full-length protein, indicating that this targeting capacity extends beyond the disordered tail. A TNRC6A overexpression experiment showed that CDKL5-enriched P bodies accumulated near the nuclear envelope after stress and lost fluorescence recovery after photobleaching, indicating a more solid state (**Fig. S8b-d**). These assemblies colocalized with NBR1 and SQSTM1/p62 during recovery (**Fig. S8e,f**). In the proximity data, NBR1 was the only autophagy receptor whose enrichment increased at recovery, and the Human Autophagy Database set as a whole did not shift, indicating a selective rather than a general engagement of autophagy receptors. Together, these observations connect CDKL5 to RNA-granule remodeling during recovery, when stress granules disperse and P-body assemblies associate with autophagy receptors.

### Nuclear CDKL5 is proximal to nucleolar and repair factors

The nuclear proxiome comprised 111 proximal proteins, of which 74 retained enough high-confidence edges to be drawn (**Fig. 5a**). The largest cluster by far was nucleolar, with 28 proteins covering pre-rRNA processing and ribosome biogenesis, consistent with the nucleolar localization of FL CDKL5 by epifluorescence (**Figs. 1c and S1b**). The centrosomal cluster was much smaller but carried the highest enrichment in the network, led by the direct substrate CEP131^24^; the centriolar satellite scaffold PCM1 was among the most enriched proteins in the whole dataset but fell below the connectivity threshold and is not drawn. A cell junction cluster was recovered from the nuclear bait as well, mirroring the cytosolic finding, and smaller kinetochore and nuclear speckle clusters completed the network.

**Fig. 5.**
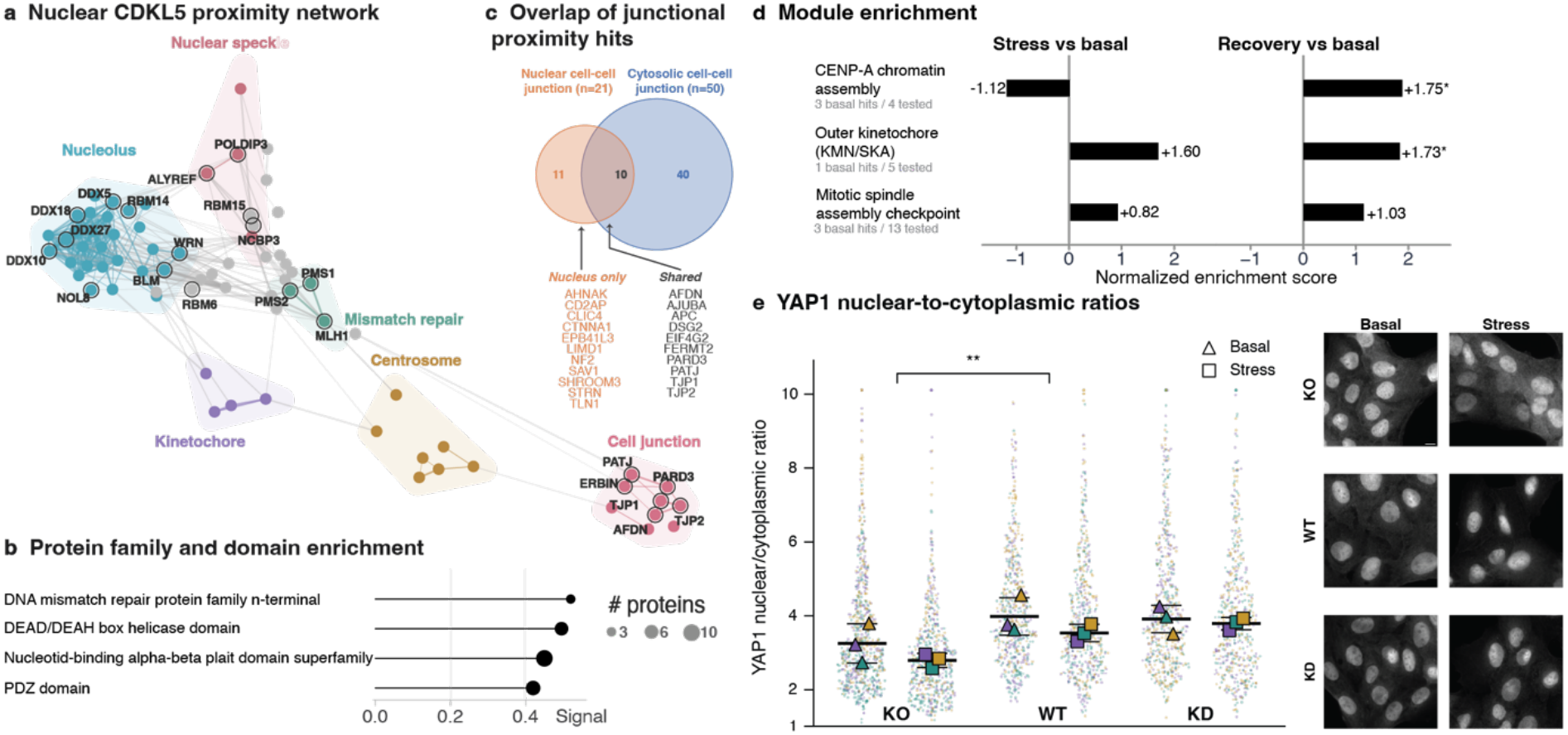
The nuclear CDKL5 proxiome. **a** STRING association network of high-confidence proteins proximal to nuclear CDKL5 (log₂FC ≥ 1, q_mod < 0.05, combined score ≥ 400). Of 111 proximal proteins, 104 mapped to STRING; excluding nodes with fewer than two edges left the 74 proteins displayed. Edge thickness indicates association confidence. Nodes are colored by Gene Ontology Cellular Component annotations; only groups containing at least three proteins are colored, with remaining nodes shown in gray as unassigned. **b** InterPro protein family and domain enrichment analysis of all 104 STRING-mapped proteins, ranked by Signal, the weighted harmonic mean of Strength and −log(FDR). Point size indicates the number of proteins annotated to each family or domain. **c** Overlap of cell-cell junction proteins proximal to nuclear (n = 21) and cytosolic (n = 50) CDKL5, using log₂FC ≥ 0.58 and q_mod < 0.05. Numbers indicate protein counts in each region; nuclear-only and shared proximity hits are listed below the diagram. **d** Pre-ranked gene-set enrichment analysis of targeted Gene Ontology terms associated with centromere assembly and mitotic regulation. The 871 quantified proteins were ranked by their change in proximity enrichment relative to basal (Δlog₂FC). Bars show the normalized enrichment scores for stress and recovery versus basal. Labels give the number of set members that were CDKL5 hits at basal and the number quantified. Benjamini-Hochberg correction was restricted to the targeted tests; *, adjusted *P* < 0.05. Inner kinetochore (GO:0000939) contained no quantified proteins and is not shown. **e** YAP1 nuclear-to-cytoplasmic (N/C) fluorescence ratios (left) and representative immunofluorescence images (right) in CDKL5-knockout (KO) cells or cells expressing WT or kinase-dead (KD) CDKL5, under basal conditions and during arsenite stress. Colors distinguish three biological replicates; triangles and squares denote basal and stress condition medians, respectively. The long horizontal bar is the mean of the dish medians, and the short bars are ±1 SD of those medians. Statistical significance was assessed by two-way ANOVA with CDKL5 background and condition as factors, followed by Dunnett’s multiple-comparison test against WT; **, adjusted P < 0.01. Scale bar, 10 µm.

Beyond these modules, the nuclear proxiome contained a cohort of replication and DNA repair factors. It included the three mismatch repair proteins MLH1, PMS1 and PMS2, which form the MutLα and MutLβ heterodimers, and the mismatch repair N-terminal fold was the most strongly enriched domain across the network^40^(**Fig. 5b**). Seven further replication-associated factors reached high confidence (log₂FC 1.29-2.05, all q < 0.001): the replication-stress mediator CLSPN, the replisome component MCM10, the 5′ exonuclease DCLRE1A, the RecQ helicases BLM and WRN, and BRCA1 and BRCA2 (**Supplementary Data 3**). The cohort was selective rather than a generic repair signature: the MutS arm was not recruited, with MSH6 significantly depleted relative to the control, as was the single-stranded DNA-binding factor RPA1. CDKL5 has recently been shown to be recruited to transcription-coupled double-strand breaks, where it phosphorylates Elongin A^14^; its proximity to MutLα/β, to both RecQ helicases and to the BRCA1/BRCA2 axis places it at a second genome surveillance interface.

CDKL5 was proximal to distinct sets of junction-associated proteins in the cytosol and nucleus, with 50 cytosolic and 21 nuclear hits, of which 10 were shared and 11 were detected only in the nucleus (**Fig. 5c**). These profiles connect CDKL5 to distinct regulatory levels of Hippo signaling. Cytosolic-specific hits include the direct YAP regulators AMOT and AMOTL1, the Scribble polarity module (SCRIB, LLGL1, DLG1), and structural components including OCLN, CGN and the plakophilins^38^. Nuclear-specific hits act upstream of the kinase cassette: NF2/Merlin, the MST adaptor SAV1, the STRIPAK component STRN, the LATS inhibitor LIMD1 and the mechanotransducer CTNNA1^41^. Neither core Hippo kinases nor YAP1 were identified as proximity hits in either compartment. Nuclear and cytosolic CDKL5 therefore engage Hippo signaling at different levels, without contacting the kinases.

### Stress remodels nuclear CDKL5 contacts but not its control of YAP1

Following the nuclear proxiome through a cycle of Ars stress and recovery gave a different picture from the cytosol. The neighborhood contracted and did not recover, from 223 proteins at basal to 201 during stress and 185 at recovery (**Fig. S9a**).

The categories that moved were again those that define the resting network (**Fig. S9b, Supplementary Data 4**). Centriolar, centrosomal and cortical terms fell in both phases and did not recover, and junctional terms became significant only at recovery. Between 73% and 88% of the leading-edge proteins of these terms were themselves CDKL5 hits at basal, so the withdrawals are driven by proteins the kinase demonstrably contacts rather than by background drift. The nucleolar hub, the nuclear speckle cluster, and the replication and repair modules were unchanged throughout.

A single term rose, chromosome, and only at recovery. It is broad and weakly supported: only 8 of its 65 leading-edge proteins were CDKL5 hits at basal. Among the eight that CDKL5 does contact, however, the three largest shifts were MIS18BP1, MIS18A and HJURP, which together license and deposit new CENP-A^42^. We therefore tested that machinery directly (**Fig. 5d**). CENP-A-containing chromatin assembly rose specifically at recovery (normalized enrichment score +1.75, adjusted p = 0.0021) and not during stress, while mitotic spindle assembly checkpoint signaling was unchanged in both phases. Outer kinetochore also rose at recovery (+1.73, adjusted p = 0.0149), but only one of its five quantified members was a CDKL5 hit at basal and that protein showed the smallest shift, so this term is driven by proteins the kinase does not contact. The effect is therefore specific to the deposition machinery among the terms tested (**Fig. S10**).

Hippo signaling is an axis CDKL5 engages from both compartments, and it engages a different part of it in each. In the cytosol, it contacts the junctional and cortical inputs while the core kinase cassette is absent; in the nucleus it contacts a complete MST-LATS regulatory module, and the junctional proteins shared between compartments are those with established roles in YAP regulation. Unlike the centrosomal and cortical contacts, these did not change across the stress cycle, and CDKL5 was never proximal to YAP1 itself.

CDKL5 nevertheless sets the YAP1 distribution. We quantified the N/C YAP1 ratio in CDKL5 knockout, WT and KD cells, before and during stress (**Fig. 5e**). Genotype was a significant factor, and stress phase was not: CDKL5-expressing cells maintained a higher nuclear YAP1 fraction than knockout cells in both conditions, and WT and KD were indistinguishable. CDKL5 therefore sets the YAP1 distribution constitutively, through contacts made in both compartments, and does so without catalytic activity.

### Conserved IDR islands encode motifs matching proxiome partners

To ask whether discrete sequence elements could mediate the compartment-specific interactions above, we aligned the IDR CDKL5_2 (residues 298-1001) with six vertebrate orthologs and searched them for short linear motifs)^19^. Nineteen conserved islands covered 268 residues, 38% of the IDR, and overlapped all seven experimentally validated sequence elements (**Fig. 6**; **Supplementary Data 5**). We scanned the IDR against the ELM (eukaryotic linear motifs) catalogue^43^, retained matches whose motif-specific residues fell within these residues, and prioritized them by class-based rarity. This analysis yielded nine candidate sites. Seven carry an experimentally supported element: five previously described, and two identified in this study. The five previously described elements serve as positive controls for the pipeline, since validated elements took no part in island calling or motif scoring. The remaining two sites have no prior experimental support. These matches provide sequence and proximity evidence; they do not establish direct binding through the indicated motif.

**Fig. 6.**
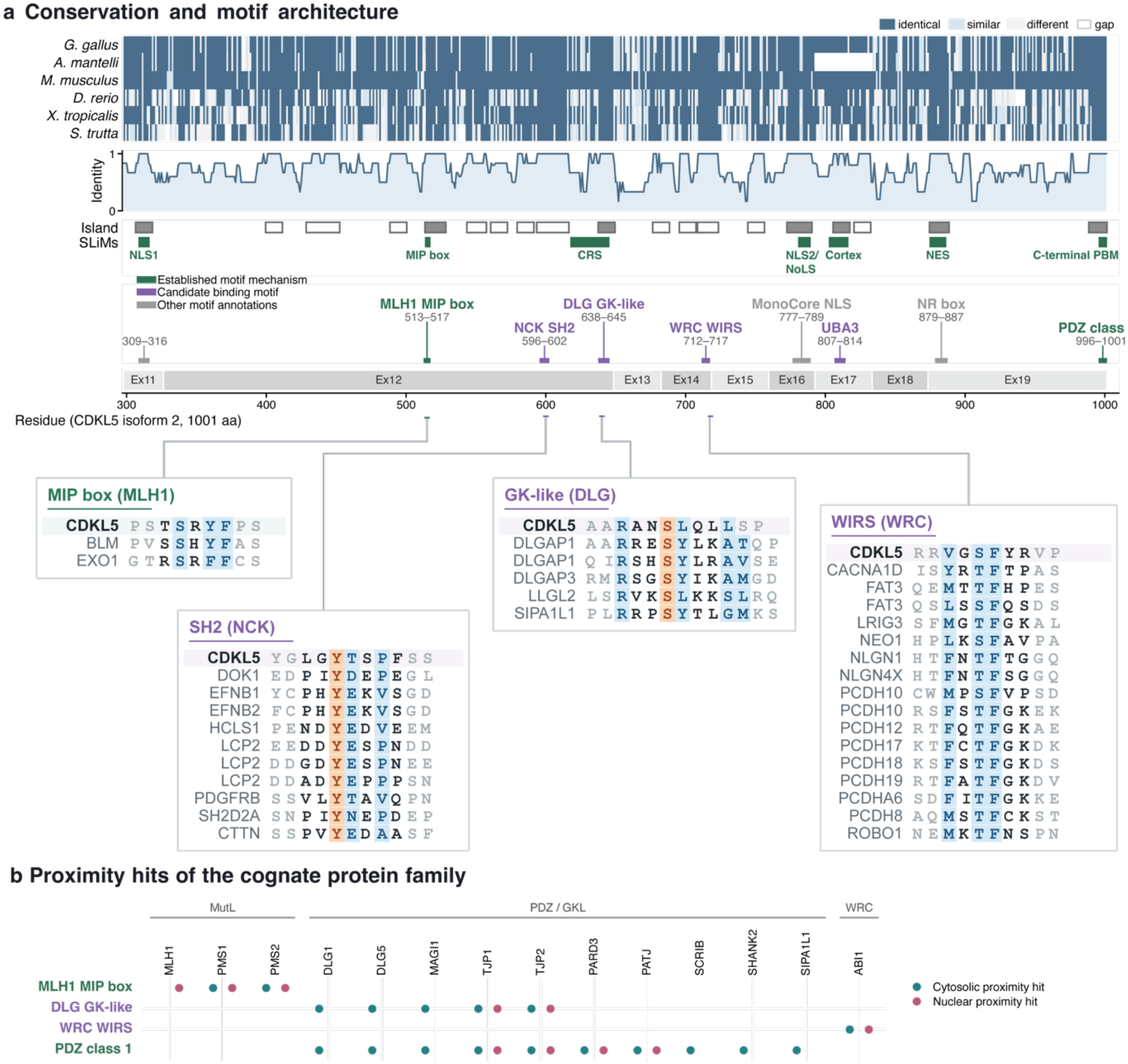
Conserved islands and short linear motifs in the CDKL5 IDR. **a** Sequence conservation and motif organization of the CDKL5_2 IDR. Six vertebrate orthologs were aligned to the human reference: dark blue, identical residues; pale blue, similar residues; light grey, different residues; white, alignment gaps. The identity profile was smoothed with a 7-residue median filter. Nineteen conserved islands span 268 residues (38% of the IDR). Filled boxes overlap experimentally supported sequence elements shown in green below; open boxes indicate islands without such annotations. Nine ELM motif matches retained after conservation filtering and a class-based chance-expectation cutoff of ≤0.342 are shown above the exon structure. Green denotes established motif mechanisms; purple, candidate binding motifs; grey, nuclear localization annotations. Floating callouts compare CDKL5 sequences with corresponding motifs in representative known ligands. Blue highlights residues specified by the motif patterns; orange marks positions requiring phosphorylation for recognition of the corresponding motif class. Residue numbering follows CDKL5_2. **b** Proximity hits in protein families or complexes associated with the indicated motif classes. Blue and pink dots indicate proteins recovered as hits with cytosolic and nuclear CDKL5 baits, respectively. These associations provide proximity evidence without establishing direct binding through the indicated motif. PBM, PDZ-binding motif.

The highest-ranked match was an MLH1-binding MIP box at 513-517 (0.017 expected by chance), with all three motif-specified positions invariant across the orthologs. MLH1 was recovered in the nuclear proxiome together with its associated mismatch repair proteins PMS1 and PMS2. Independent peptide-binding experiments also support recognition of this CDKL5 sequence by MLH1^44^. The analysis additionally recovered the established C-terminal PDZ Class 1 binding motif (0.019 expected), consistent with the enrichment of PDZ-domain proteins in both proxiomes (**Figs. 3b** and **5b**).

Other matches suggested possible recognition mechanisms for functionally supported regions. Within the CRS, residues 638-645 matched a phosphorylation-dependent ligand recognized by guanylate kinase-like (GKL) domain of MAGUK scaffolds^45^ (0.026 expected). The cognate scaffolds DLG1, DLG5, MAGI1, MPP5, TJP1 and TJP2 are present in the cytosolic proxiome, with TJP1 and TJP2 also recovered in the nucleus. A WIRS motif at residues 712–717 (0.156 expected) fell within a conserved island^46^. However, ABI1 was the only WAVE regulatory complex subunit recovered across the two compartments, no more than expected by chance for a complex of this size. The proximity data therefore provide no independent support for this assignment, which remains provisional.

Both elements identified in this study, the Ex12 CRS and the cortex-addressing hydrophobic sequence (LFPLFNSK), lie within strongly conserved islands. For the CRS, the overlapping GK-like ligand match offers a plausible recognition mechanism, since MAGUK scaffolds carrying this domain are present in the cytosolic proxiome. For LFPLFNSK, no ELM class accounted for its cortical activity and the overlapping match is most likely coincidental; its conservation therefore supports the element itself without specifying a recognition mechanism.

### Wild-type and kinase-dead CDKL5 show similar localization with compartment-level proximity differences

To test whether CDKL5 catalytic activity shapes its own proximity environment, we compared the proxiome of WT and KD CDKL5-mT under basal conditions, Ars stress, and recovery, and analyzed the phosphopeptide fraction of the same material in parallel (**Fig. S5**). Both baits retained the broad subcellular distribution of CDKL5-mSc lacking mT (**Fig. S11a**). Although expressed at lower levels than this reference, the WT fusion retained activity toward EB2 Ser222^7^, and both baits supported biotin-dependent protein labeling (**Fig. S11b**).

The WT-KD comparison revealed coordinated differences between compartment-associated protein sets. Pre-ranked GSEA identified nuclear RNA-processing proteins preferentially enriched toward WT, whereas centrosomal and ciliary proteins ranked toward KD (**Fig. S12a, Supplementary Data 6**). These patterns were robust to adjustment of the ranking statistic for detected peptide intensity: most significant sets remained significant, enrichment scores before and after adjustment correlated at *r* = 0.997, and no set changed direction (**Fig. S13**). Thus, the comparison identified distributed differences in compartment representation.

These differences did not resolve into individual proteins passing a 5% FDR threshold among the 4,726, 4,659 and 4,682 proteins tested in basal, stress and recovery conditions, respectively (**Fig. 7a**). Likewise, no individual phosphosite passed this threshold among the corresponding 2,049, 1,836 and 2,038 sites tested (**Fig. S14a,b, Supplementary Data 7**). Among the 24 quantified sites matching the CDKL5 consensus RPXS/T in each condition^7,24^, none reached nominal *p* < 0.05, and the class showed no detected shift between WT and KD (permutation *p* = 0.67, 0.36 and 0.71, respectively).

**Fig. 7.**
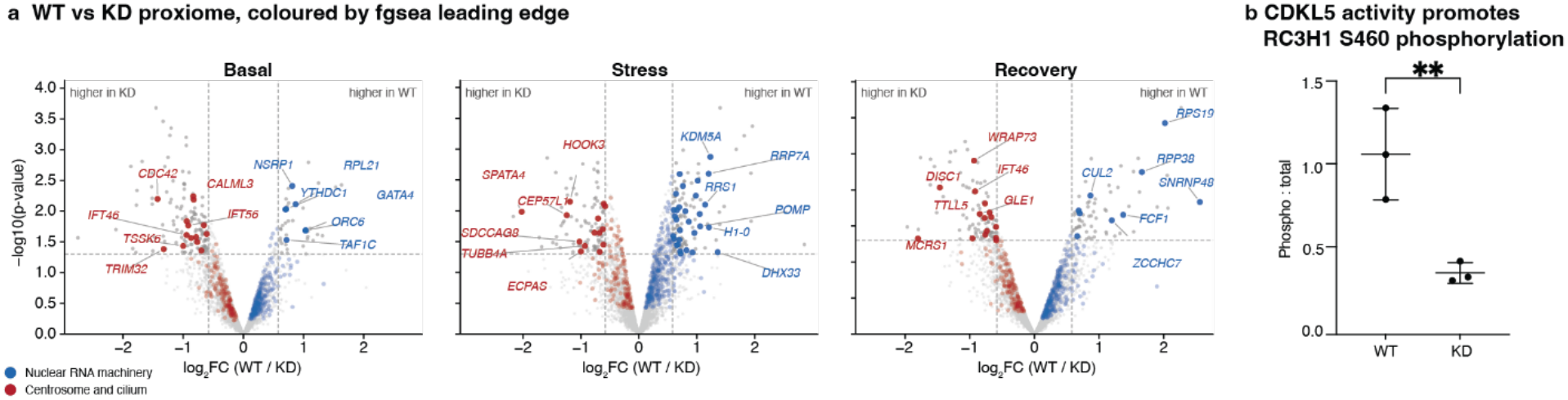
Compartment-associated proximity patterns and CDKL5-dependent RC3H1 phosphorylation. **a** Volcano plots comparing WT and KD CDKL5 proxiomes under basal conditions, arsenite stress and recovery. Positive log₂ fold changes indicate higher proximity to WT; negative values indicate higher proximity to KD. Proteins are colored by membership in fgsea leading-edge subsets associated with nuclear RNA machinery (blue) or centrosomes and cilia (red); other proteins are grey. Solid colored points meet nominal P < 0.05 and |log₂ fold change| > 0.58; dashed lines mark these thresholds. No protein reaches q ≤ 0.05 in any condition. **b** MS quantification of RC3H1 S460 phosphorylation in streptavidin precipitates, normalized to total RC3H1 abundance. Points represent individual measurements (*n* = 3 per genotype); bars show mean ± SD. Two asterisks denote *P* < 0.01, lognormal Welch’s t-test. Source data are provided in **Supplementary Data 6**.

The KD enzyme behaved as expected: autophosphorylation of the activation loop^24,47^, was roughly three-fold lower than WT in all three conditions (Y171 log_2_ fold change +1.65, +1.42 and +1.23; Y168 +2.05, +1.48 and +1.62; **Fig. S12b**), confirming that the mutant is catalytically inactive in cells. Phosphorylation was detected within four of the conserved motifs, with different implications in each case (**Fig. S12b**). The GK-like ligand in the CRS requires phosphorylation of the serine at the motif-specified position for binding^45^, and S641 was phosphorylated in every condition. The SH2 NCK match instead requires a phosphotyrosine^48^, which we did not detect at Y598, consistent with the absence of NCK-family proteins from both proxiomes (**Fig. 6b**). The MIP box and the WIRS motif specify unmodified residues at the positions we found phosphorylated (Y516 and S714), where modification would be expected to disrupt binding rather than permit it^46,49^. Together with the imaging data, these results indicate that catalytic activity is not required for CDKL5 to occupy its normal compartments or to assemble a broadly similar protein neighborhood, while leaving reproducible compartment-level differences between the two forms. No effect of catalytic activity on the phosphorylation state of proximal proteins was detected at the depth sampled here. This is consistent with a partial separation of the kinase and scaffolding functions of CDKL5, with the latter largely preserved in the KD variant.

### CDKL5 promotes RC3H1 S460 phosphorylation during stress

Proximity labelling recovered known CDKL5 substrates efficiently. Of 17 previously reported substrates, 6 were quantified in the cytosolic and 8 in the nuclear dataset, and 4 of each were proximal hits in at least one condition, against background hit rates of 19.4% and 25.5% (combined p = 0.0045, **Table 1**)^14,24^. However, no RPXS/T phosphosites were enriched in the WT proxiome relative to KD CDKL5. This may reflect the limited depth and replication of the proximal phosphoproteome, in which only 24 consensus sites were quantified per condition. Alternatively, or in addition, CDKL5 may reside stably where its scaffolding function is required while engaging substrates transiently, so that substrate phosphorylation is poorly captured by proximal phosphoproteomics.

**Table 1.** Known CDKL5 substrates in U2OS cells detected in our proximity labeling experiments. * = hit. EB2, MAP1S, EP400, ZNF592, RPL13, TNRC18, ZKSCAN8, TTDN1 were not quantified in either compartment^14,24^.

| **Substrate** | **Cytosol (basal/stress/rec)** | **Nucleus (basal/stress/rec)** |
|---|---|---|
| CEP131 | +2.41* +1.70* +2.12* | +3.23* +1.71* +1.49* |
| DLG5 | +2.12* +1.81* +1.92* | not quantified |
| CLSPN | +0.59* +0.84* +0.87* | +2.05* +1.82* +1.72* |
| ZC3HAV1 | +0.63* +0.59* +0.85* | +1.34* +1.11* +0.88* |
| PPP1R26 | not quantified | +1.74* +2.15* +2.15* |
| ELOA | not quantified | +0.48 +0.47 +0.28 |
| ZC3H14 | −0.10 +0.55 +0.11 | +0.51 +0.43 +0.52 |
| SMTN | not quantified | −0.06 +0.36 +0.36 |
| HNRNPF | −0.02 +0.14 +0.01 | −0.00 −0.11 +0.41 |

Because no site in the proximal phosphoproteome reached significance, we used that dataset only to prioritize a candidate for direct testing. RC3H1 S460 ranked highest among the consensus sites and was selected on that basis. This site matches the RPXS consensus and was among the 24 consensus sites quantified (**Fig. S14a** and **Supplementary Data 7**); RC3H1 is an mRNA-decay factor associated with stress granules and P bodies^50^. It was significantly enriched over the free-mT control in the cytosolic proxiome across all three phases (q = 0.018, 0.015, 0.007), although its foldchange remained below the threshold used to define hits (**Supplementary Data 1**).

We transiently expressed V5-SBP-RC3H1 in cells stably expressing WT or KD CDKL5 and exposed them to Ars stress for 30 min, the condition in which the WT-versus-KD difference at S460 was largest in the discovery data (**Fig. S14a,b)**. RC3H1 was isolated by streptavidin precipitation, and its phosphorylation levels were measured by MS. Coomassie-stained and anti-V5 immunoblotting showed comparable RC3H1 recovery across replicates (**Fig. S14c**). After normalization to total RC3H1 abundance, S460 phosphorylation was approximately threefold higher in WT than in KD cells (**Fig. 7b**), supporting a role for CDKL5 catalytic activity in promoting RC3H1 S460 phosphorylation during stress.

## Discussion

Long disordered tails can encode multiple targeting signals. How those signals are organized along the sequence, and whether splicing does more than include or exclude them, has not been established. The CDKL5 tail contains two kinds of functional elements: short motifs, defined by residues at specific positions, which select a partner and therefore a structure, and longer regions defined by distributed chemical properties, which select an environment^51^. Exon architecture partitions the chemical regions, whereas motif positions bear no relation to exon boundaries. Splicing acts on both nonetheless: it can remove a segment that happens to carry a motif or change what a retained element does. Together these elements direct nuclear, nucleolar, cytoplasmic and cortical targeting, with a further contribution from the folded kinase domain that, like the elements themselves, does not require catalytic activity **(Fig. 8a**).

**Figure 8.**
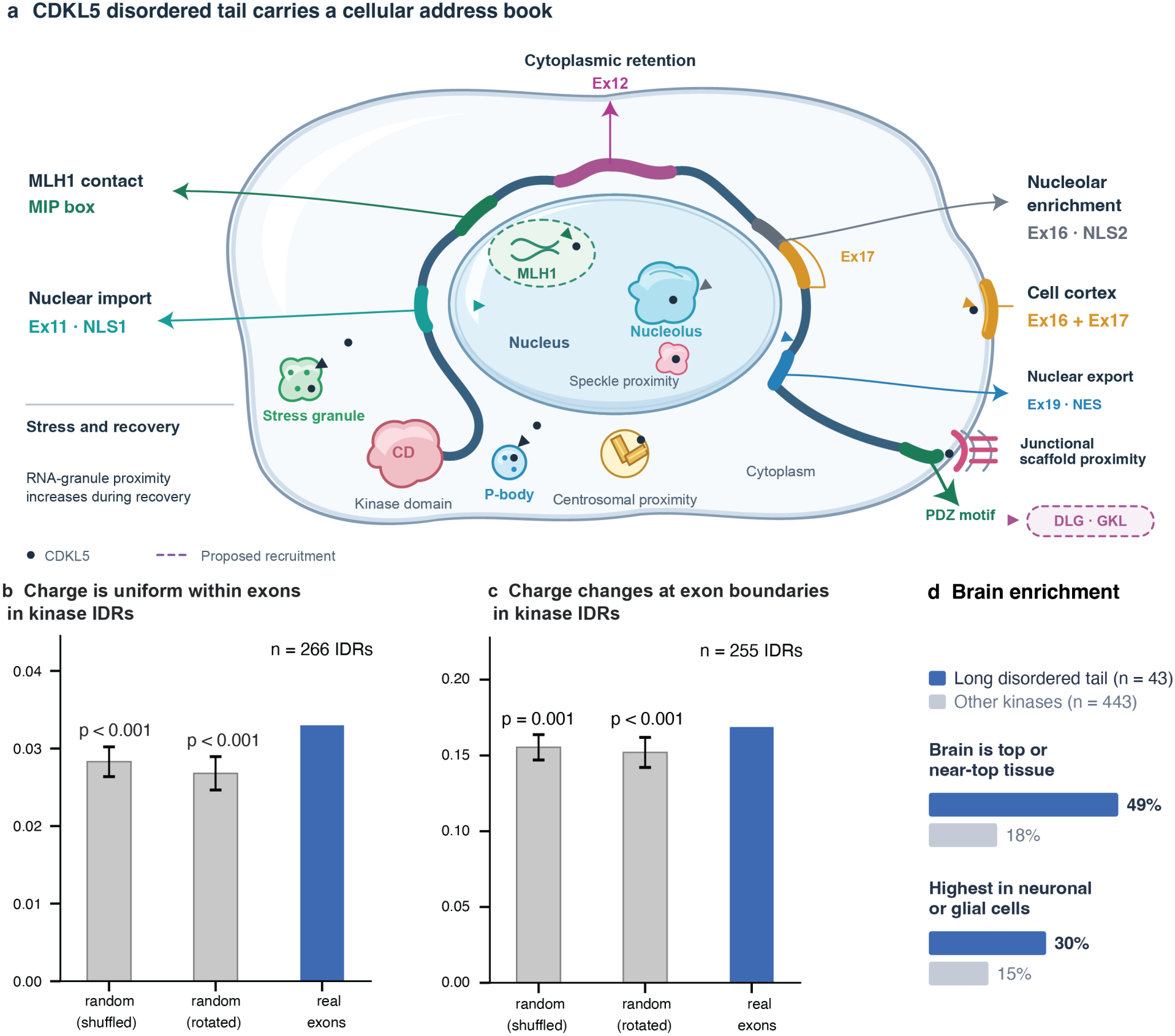
Multiscale organization of the CDKL5 cellular address book. **a** An integrated model of cellular addressing by the CDKL5 disordered tail. Colored segments mark localization and interaction elements; black circles represent CDKL5. Solid arrows illustrate localization cues and recovery-associated recruitment, whereas dashed arrows and enclosures indicate proposed recruitment mechanisms. Binding of the CDKL5 MIP-box peptide to MLH1 has been independently validated⁴³, but its contribution to recruitment in cells remains unresolved. The predicted DLG/GKL interaction and its recruitment role remain unvalidated. Stress granules and P-bodies illustrate increased CDKL5 proximity to RNA granules during recovery. Tail geometry is schematic, and the model integrates observations across isoforms and cellular states. **b-c** Exons partition kinase disordered regions into segments of distinct net charge. **b** Fraction of per-residue charge variance explained by exon membership (one-way ANOVA R²; n = 266 IDRs). **c** Mean absolute change in net charge per residue (|ΔNCPR|) across exon edges, computed from the 15 residues on each side (n = 255 IDRs; only edges with both windows inside the region). Blue, values obtained with the real exon boundaries, averaged across IDRs. Grey bars, the same statistic after randomizing exon positions in each IDR, either by shuffling exon order (preserving exon lengths) or by rotating the exon boundaries circularly along the IDR (preserving their spacing); bars show the mean of 10,000 randomizations and error bars ± 1.96 S.D. of the randomized distribution. P values (above grey bars) are one-sided empirical p-values for real versus randomized exons. **d** Brain and cell-type expression of kinases with long disordered tails. Human kinases with ≥300 predicted disordered residues C-terminal to the catalytic domain (blue; *n* = 43) are compared with other kinases (gray; *n* = 443). Bars show the percentage of kinases for which brain is the highest or near-highest expression tissue (top), or expression is highest in neuronal or glial cells (bottom).

Short linear motifs (SLiMs) provide specific recognition sites within the CDKL5 address book^52^. Nine SLiM matches passed conservation filtering across the IDR, including nuclear localization signals and candidate binding motifs (**Fig. 6**). NLS1 and NLS2/NoLS promote nuclear accumulation^22,23^, while the NLS2/NoLS-containing Ex16 basic patch also confers nucleolar enrichment (**Fig. 2c**). Independent peptide-binding experiments validated MIP box as an MLH1-binding motif^44^, consistent with the nuclear mismatch-repair neighborhood recovered here (**Figs. 5a,b and 6b**). Beyond these short motifs, a larger poly (ADP-ribose) (PAR)-binding region provides a separate route to DNA-associated contacts, supporting recruitment to damage sites in actively transcribed chromatin^14^.

Two further motifs point to the same class of partner. The C-terminal PDZ-binding motif (PBM) connects CDKL5 to cortical junction and polarity scaffolds^9,10^. PDZ-domain proteins are also enriched in the CDKL5 proximity network (**Fig. 3a,b**), which was labelled by a bait whose C-terminus was blocked by mScarlet^53^. Hence, enrichment is unlikely to depend on the PMB motif alone. The second motif lies in Ex12 and may link cytoplasmic retention to the same scaffolds. The Ex12 CRS overlaps a predicted ligand for the guanylate kinase-like (GK-like) domain of DLG-type MAGUKs, a module that binds its ligands only when they are phosphorylated^45^. Phosphorylation at S641, a predicted recognition residue (**Fig. S13b and Supplementary Data 7**), and proximity to DLG1, DLG5, MAGI1, MPP5, ZO-1, and ZO-2 provide complementary indirect support for scaffold-mediated retention (**Figs. S12b and 3a**). Because DLG proteins carry both PDZ and GK domains, these two motifs offer independent routes to one scaffold family, which may explain why CDKL5 remains proximal to many MAGUKs and co-condenses with ZO-2 even when its PBM is occluded (**Fig. 3**). CRS deletion increases nuclear accumulation, whereas LMB does not alter Ex12-reporter localization under the tested conditions (**Figs. S3e and 2d**), supporting a cytoplasmic retention mechanism that complements CRM1-dependent export activity mediated by the C-terminal NES^22^ (**Fig. 8a**). Direct binding and motif substitutions are needed to establish whether the proposed GKL interaction contributes to retention.

Exon architecture organizes the CDKL5 IDR into chemically coherent units. The FINCHES local interaction profile partitions the region into roughly fourteen stretches averaging fifty residues, whose boundaries correspond to changes in local net charge (**Figs. 1a** and **S2**). Exon structure follows this partition. Seven of the nine IDR exons encode 29 to 41 residues, comparable in length to the chemical stretches, and exon boundaries fall preferentially at the charge transitions that define them. Ex12 and Ex19 are the exceptions, encoding 322 and 128 residues and spanning several stretches and short motifs, and both are constitutive. The relationship is not particular to CDKL5: across 266 disordered regions of the human kinome, exon membership explains about 17% more of the per-residue charge variance than randomized exon layouts (**Fig. 8b**), and net charge changes more across real than randomized exon edges (0.169 versus 0.155 and 0.152 in 255 regions; **Fig. 8c**). The enrichment is modest, so exon boundaries serve here as a guide to where regional chemistry is worth testing rather than as a definition of function. Four segments of CDKL5 meet that criterion, with chemical and exon boundaries coinciding: Ex13-14, Ex15, Ex16 and Ex17 (**Fig. 1a**).

We tested two of them in combination. Ex16 and Ex17 together form a cortical targeting element. Ex16 ends in a contiguous stretch of six lysines and Ex17 contributes a hydrophobic patch and a few scattered lysines, the features an inner-leaflet anchor requires^54,55^. Disrupting either of these features abolishes membrane targeting (**Figs. 2a, S3a, b** and **S4**). Scrambling Ex16 also abolishes it while leaving composition unchanged, so arrangement is required. Activation of protein kinase C with phorbol ester releases the protein from the membrane within minutes (**Figs. 2b** and **S3c**), which is the behavior of an electrostatic anchor. The same arrangement anchors MARCKS and K-Ras4B, where a contiguous basic stretch and an adjacent hydrophobic element bind the inner leaflet cooperatively and phosphorylation within the stretch reverses the interaction^31,54^.

The SLiMs we identified are organized independently of this chemical partition. Their positions show no enrichment at chemical or exon boundaries (**Fig. 6**). Ex16 is an exception. Its basic stretch satisfies the classical monopartite nuclear/nucleolar localization signal^56^, but in a homopolymeric run no reading frame is privileged, so the signal is specified by the number of contiguous basic residues rather than by residue identity at defined positions. This same property makes it a membrane anchor in conjunction with Ex17. NLS2/NoLS can therefore be read both as a SLiM and as part of a chemical module. Importin-α and the inner leaflet cannot engage the same lysines simultaneously, so membrane binding should mask the signal, and anything that weakens the anchor should expose it^57^. We have not demonstrated this competition directly, but alternative splicing provides a natural test.

CDKL5 has two main alternatively spliced IDR exons: the second half of Ex11 containing NLS1, and Ex17. In the first case, splicing adds or removes a function, nuclear localization. In the second, it sets which of two competing uses of Ex16 prevails. Inclusion of Ex17 lowers the nuclear:cytoplasmic ratio by 24%, which is what strengthening an anchor adjacent to an import signal would do (**Fig. 1g**). This differs from the described mode of splicing-mediated rewiring in disordered regions, which adds or removes binding motifs^58^; here Ex17 inclusion instead rewires the function of its neighbor from a SLiM for nuclear functions to a chemical module for membrane association. The four CDKL5 isoforms realize all combinations of NLS1 and Ex17, suggesting fine-grained functional specialization, from the abundant and nuclear CDKL5_1, with functional NLS1 and NLS2/NoLS, to the cytosolic and membrane-associated CDKL5_4, which lacks NLS1 and whose NLS2/NoLS is rewired toward membrane targeting (**Fig. 1**). Ex17-containing isoforms are expressed mainly in peripheral epithelial and endothelial tissues (**Fig. S2d,e**).

Peripheral association does not require Ex17. CDKL5_1 lacks this exon but retains the PBM and the Ex12 CRS and was proximal to plasma membrane and cell junction proteins in the cytosolic network (**Fig. 3a,b**). Ex17-dependent cortical targeting therefore supplements other routes to the cell periphery, and splicing tunes the balance among addresses rather than switching peripheral association on or off. The two kinds of element divide the work: a motif selects a partner and therefore a structure, such as cell junctions in epithelia or the postsynaptic density in neurons, while the chemical element here selects the acidic inner leaflet without specifying what is on it. A protein carrying both can be delivered broadly and retained where a partner is present.

Stress changes this address book without replacing the neighborhood. Centrosomal, centriolar, cortical and junctional associations generally weakened, while nucleolar, nuclear-speckle and replication-repair neighborhoods remained comparatively stable (**Figs. 3-5; Figs. S7 and S9**). Recovery increased proximity to CENP-A deposition machinery in the nucleus and cytoplasmic RNA-granule proteins, often strengthening contacts already present at rest (**Figs. 4a,b, 5d, S10**). During recovery, CDKL5 colocalized with stress granules shortly before their dissolution. Persistent perinuclear P-body-associated assemblies instead showed reduced fluorescence recovery and colocalization with autophagy receptors (**Figs. 4 and S8**). These observations distinguish transient RNA granule association from persistent assemblies. Whether CDKL5 contributes to granule dissolution, and whether the persistent assemblies are cleared by autophagy, is untested here, although CDKL5 has recently been implicated in the autophagic clearance of protein aggregates^59^, which makes an analogous role at RNA granules worth testing. Substantial spatial organization persists in kinase-dead (K42R) CDKL5. WT and K42R proteins showed similar nuclear and nucleolar distributions, and both supported increased ZO-2 abundance and higher YAP1 N/C ratios relative to knockout cells (**Figs. 1c,d, 3d,e and 5e**). Their proxiomes nevertheless differed at the gene-set level, with nuclear RNA-processing proteins ranking toward WT and centrosomal and ciliary proteins toward KD (**Fig. 7a**). No individual protein or phosphosite passed the stated FDR threshold, which limits attribution to particular partners. Together, the localization and cellular phenotypes support a partial separation of positioning and organizational effects from catalysis, while preserving the evidence for coordinated compartment-level differences. This extends to a non-neuronal setting the observation that K42R retains CDKL5-PSD95 co-condensation and synaptic targeting, whereas C30W and C291Y perturb condensate properties and synaptic organization in distinct ways^10^. CDKL5 loss alters the transcript profile of junctional genes in zebrafish and mouse^60,61^. The increase in ZO-2 abundance reported here is a parallel observation at the protein level, in the opposite direction of perturbation, and whether the two reflect one mechanism would need future investigation.

The kinase domain nonetheless contributes to CDKL5 localization. The isolated IDR does not reproduce the nuclear/cytoplasmic or nucleolar partitioning of the full-length protein (**Fig. 1d**), and both CDKL5(ΔEx12-19) and CDKL5(ΔEx16) remain nucleolar despite lacking the Ex16 NoLS (**Fig. S3d**), so part of that retention must come from the kinase domain. Because full-length wild-type and kinase-dead proteins are indistinguishable in exactly these two ratios, the contribution is independent of catalysis within the intact protein. The isolated minimum catalytic domain cannot be used to test this directly. Detached from the IDR, it is depleted from nucleoli and accumulates in mitochondria in a pattern consistent with misfolding^62^, and it is the only context in which wild-type and kinase-dead forms differ in distribution (**Figs. 1c,d**). We read that difference as conformational fragility of the fragment rather than as evidence that activity governs placement of the intact protein. What the kinase domain binds in the nucleolus is not known, but the nuclear proxiome offers candidates: its largest cluster is nucleolar and contains the DEAD-box helicases DDX5, DDX10, DDX18 and DDX27 alongside NPM1, and DEAD/DEAH box helicase domains were the second most enriched domain family across that network (**Figs. 3a,b**). DEAD-box helicases are pervasive protein kinase interactors, binding members of all major Ser/Thr kinase families, with DDX18 among those reported to contact ten or more kinases^63,64^. The address book is therefore not contained entirely in the disordered tail.

Kinases with long disordered C-terminal tails, including CDKL5, are enriched for brain-biased expression. Of 486 human kinases, 43 carry at least 300 predicted disordered residues C-terminal to the catalytic domain. Brain was the highest- or near-highest-expressing tissue for 49% of these kinases, compared with 18% of kinases without such tails (Fisher’s exact p = 1 × 10⁻⁵; Human Protein Atlas consensus data). This enrichment persisted after adjustment for protein length (**Fig. S15**). Among the remaining 443 kinases, greater protein length was not associated with brain bias. Extended disorder elsewhere in the protein also showed no comparable enrichment: only 4 of 26 kinases with ≥300 disordered residues outside the C-terminal tail were brain-biased (15%), close to the kinome background frequency. Consistent with the tissue-level analysis, highest expression in neuronal or glial cells was more common among long-tail kinases (30% versus 15%; p = 0.018; **Fig. 8d**). Together, these comparisons suggest that brain-biased expression is associated specifically with extended C-terminal disorder, beyond its association with protein length.

Studies of other kinases illustrate how disordered sequences regulate both targeting and catalytic responses. In TTBK2, neighboring motifs engage CEP164 and EB proteins, with CEP164 binding inhibiting EB1 engagement without stimulating autophosphorylation^65^. In CaMKII, variation in the disordered linker changes the balance between activating and inhibitory autophosphorylation^66^. Together with our findings for CDKL5, these examples highlight how disordered sequences contribute to kinase positioning, partner selection and activity.

Loss of CDKL5 has consequences beyond loss of its catalytic activity. The two main classes of CDD variants differ in exactly this way. Many missense variants in the catalytic domain abolish activity^24^, while the protein and its targeting elements remain. Truncating variants instead trigger nonsense-mediated decay and leave no protein at all, so everything the disordered tail contributes is lost with it^67^. The effects on ZO-2 abundance and YAP1 distribution provide readouts for comparing these two situations in peripheral cell models, and for asking whether peripheral CDKL5 function contributes to the gastrointestinal and autonomic disturbances reported in CDD^15^. These experiments were carried out in a single non-neuronal cell line. That choice matches the isoforms under study, since Ex17 inclusion is low in the brain, but it leaves two questions open: whether the Ex16 segment behaves the same way in neurons, where CDKL5_1 predominates, and the basic poly-Lysine stretch in Ex16 should be free to act as an import signal, and whether the ZO-2 and YAP1 effects occur in cells with mature junctions. The first carries a specific prediction: without Ex17, the same residues should favor nuclear and nucleolar accumulation, and no broad cortical function should be detectable.

Together, our results support long IDRs as dynamic cellular address books. Exon architecture partitions the chemical regions, and splicing acts on whatever a spliced exon contains: it can remove an element outright, as for NLS1, or change which of two competing uses of the same residues prevails, as for Ex16. A tail built this way can be read at two levels at once: chemistry delivers the kinase to a compartment, and motifs retain it where a partner is present. Because most of that information is read without catalysis, an inactive CDKL5 retains much of what the tail specifies, whereas a protein that is never made loses it along with activity (**Fig. 8a**).

## Acknowledgments

We thank members of the Lasker and Tutino laboratories for stimulating discussions, and the Scripps Research and Duke University proteomics cores for assistance with proximity proteomics and phosphoproteomics. We thank John Rouse (University of Dundee) for the U2OS Flp-In T-Rex CDKL5 knockout cell line and the Wiseman laboratory (Scripps Research) for the COX8–GFP plasmid. A.C. and K.L. acknowledge support from the University of Pennsylvania Orphan Disease Center on behalf of the Loulou Foundation CDKL5 Program of Excellence Pilot Grant Program (Award Number: CDKL5-24-104-01,02).

## Supplementary information

Supplementary Figures S1-S15

Supplementary Table 1

