## Supplementary information for "Exon architecture and alternative splicing program a cellular address book in the disordered tail of the kinase CDKL5"

*Correspondance: klasker@scripps.edu


#### Supplementary information

Supplementary Figures S1-S15
Supplementary Table 1
Methods
Supplementary References

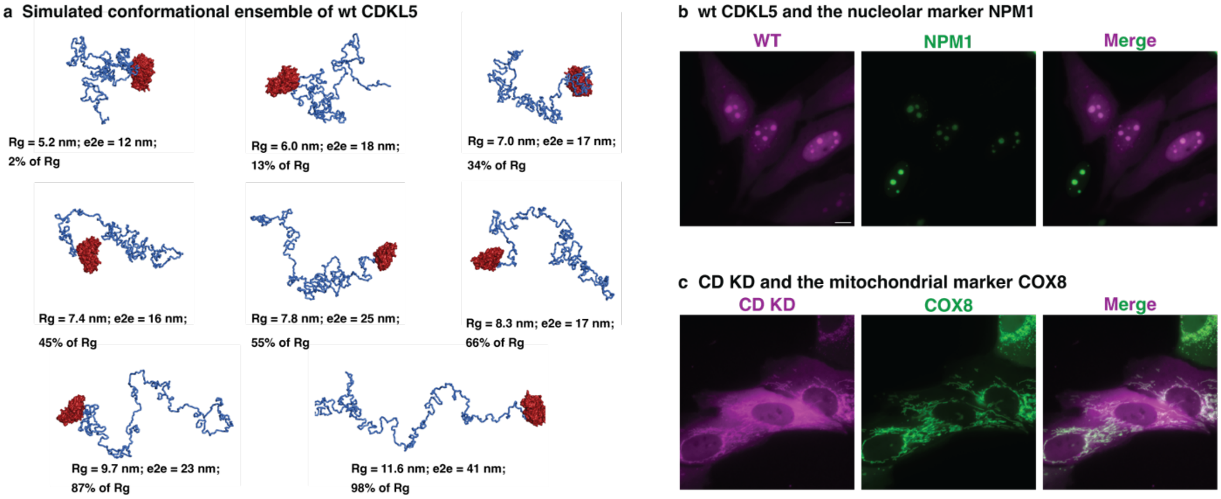


**Fig. S1| A flexible C-terminal IDR dominates the dimensions of CDKL5; nucleolar localization of WT CDKL5 and mitochondrial association of its KD catalytic domain. a** Representative conformations of FL CDKL5 (residues 1-960) from coarse-grained molecular dynamics simulations (CALVADOS 3, one bead per residue; three independent replicas of 61-73 ns at 298 K and 150 mM ionic strength). The kinase domain (red, residues 1-297; AlphaFold model AF-O76039-F1 fitted to the simulated beads) was held folded by pLDDT/PAE-scaled Gō restraints, whereas the C-terminal IDR (blue, residues 298-960) was unrestrained. Conformers were selected at evenly spaced percentiles of the IDR radius-of-gyration (Rg) distribution over 5,865 pooled production frames and are shown at a common scale; each is annotated with its IDR Rg, the end-to-end distance of the IDR (e2e, residue 298 to 960) and its percentile in the Rg distribution. Across the ensemble the IDR has Rg = 7.8 ± 1.8 nm (mean ± SD) versus 2.0 nm for the kinase domain. The two regions did not make persistent contacts beyond the domain junction. **b** Representative epifluorescence microscopy images of U2OS CDKL5 KO cells stably expressing FL-mSc WT CDKL5 and transiently expressing GFP-NPM1 for 18 hours for nucleolar labeling. **c** Representative epifluorescence microscopy images of U2OS CDKL5 KO cells stably expressing CD-mSc KD and transiently expressing COX8-GFP for 18 hours for mitochondria labeling. In **b** and **c**, CDKL5 constructs are shown in magenta and organelle markers in green. Scale bar, 10 µm.

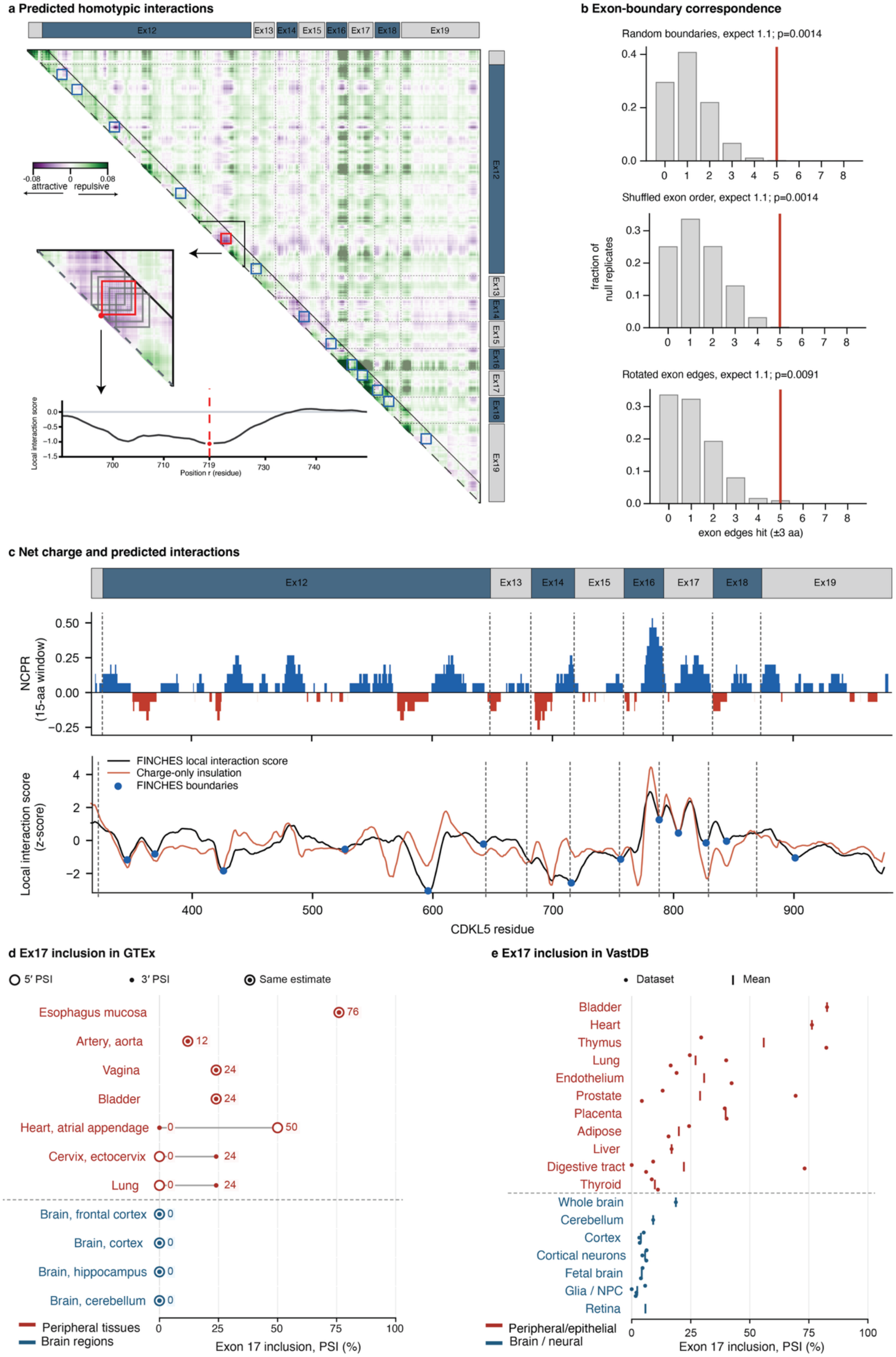

a Predicted homotypic interactions
Ex12
Ex13
Ex14
Ex15
Ex16
Ex17
Ex18
Ex19
Ex12
Ex13
Ex14
Ex15
Ex16
Ex17
Ex18
Ex19
-0.08 0 0.08
attractive repulsive
Local interaction score
0.0
−0.5
−1.0
−1.5
700 710 719 730 740
Position r (residue)
b Exon-boundary correspondence
Random boundaries, expect 1.1; p=0.0014
0.4
0.2
0.0
0 1 2 3 4 5 6 7 8
Shuffled exon order, expect 1.1; p=0.0014
fraction of null replicates
0.3
0.2
0.1
0.0
0 1 2 3 4 5 6 7 8
Rotated exon edges, expect 1.1; p=0.0091
0.3
0.2
0.1
0.0
0 1 2 3 4 5 6 7 8
exon edges hit (±3 aa)
c Net charge and predicted interactions
Ex12
Ex13
Ex14
Ex15
Ex16
Ex17
Ex18
Ex19
NCPR (15-aa window)
0.50
0.25
0.00
−0.25
Local interaction score (z-score)
4
2
0
−2
FINCHES local interaction score
Charge-only insulation
FINCHES boundaries
400 500 600 700 800 900
CDKL5 residue
d Ex17 inclusion in GTEx
5′ PSI
3′ PSI
Same estimate
Esophagus mucosa 76
Artery, aorta 12
Vagina 24
Bladder 24
Heart, atrial appendage 0 50
Cervix, ectocervix 0 24
Lung 0 24
Brain, frontal cortex 0
Brain, cortex 0
Brain, hippocampus 0
Brain, cerebellum 0
Peripheral tissues
Brain regions
0 25 50 75 100
Exon 17 inclusion, PSI (%)
e Ex17 inclusion in VastDB
Dataset
Mean
Bladder
Heart
Thymus
Lung
Endothelium
Prostate
Placenta
Adipose
Liver
Digestive tract
Thyroid
Whole brain
Cerebellum
Cortex
Cortical neurons
Fetal brain
Glia / NPC
Retina
Peripheral/epithelial
Brain / neural
0 25 50 75 100
Exon 17 inclusion, PSI (%)

**Figure S2| Predicted interaction boundaries in the CDKL5_2 IDR and tissue-dependent inclusion of exon 17.** **a** FINCHES[1] homotypic self-interaction map of the CDKL5_2 IDR (residues 298-1001, Mpipi force field, 15-residue sliding windows). Each cell is the mean-field interaction parameter ($\varepsilon$) between two 15-residue windows. Purple, $\varepsilon < 0$, attractive; green, $\varepsilon > 0$, repulsive. The exon structure is shown above and to the right; dotted lines mark exon edges. The local interaction score (**Fig. 1a**) uses only the diagonal band between the two black lines, i.e. window pairs up to 29 residues apart. Squares show, at each module boundary, the 15 × 15 block averaged by the insulation score: the 15 windows upstream against the 15 windows downstream. **b** Number of exon edges within ±3 residues of a boundary expected under three null models. The vertical red line shows that five hits were found in the CDKL5_2 IDR. **c** Contribution of net charge. Top: net charge per residue (NCPR) in centered 15-residue windows; blue, net positive; red, net negative. Bottom: FINCHES local interaction score (black) and the same score computed from a net-charge-only map (red; NCPR_i × NCPR_j), both z-scored to allow comparison of shape (Pearson $r = 0.64$). Dashed lines, exon edges. **d-e** Percentage spliced in (PSI) of Ex17 in CDKL5 mRNA across peripheral (salmon) and cerebral (blue) tissues at the 5’ and 3’ splicing sites in the GTEx database[2] (**d**) and in multiple datasets in VastDB[3] (**e**).

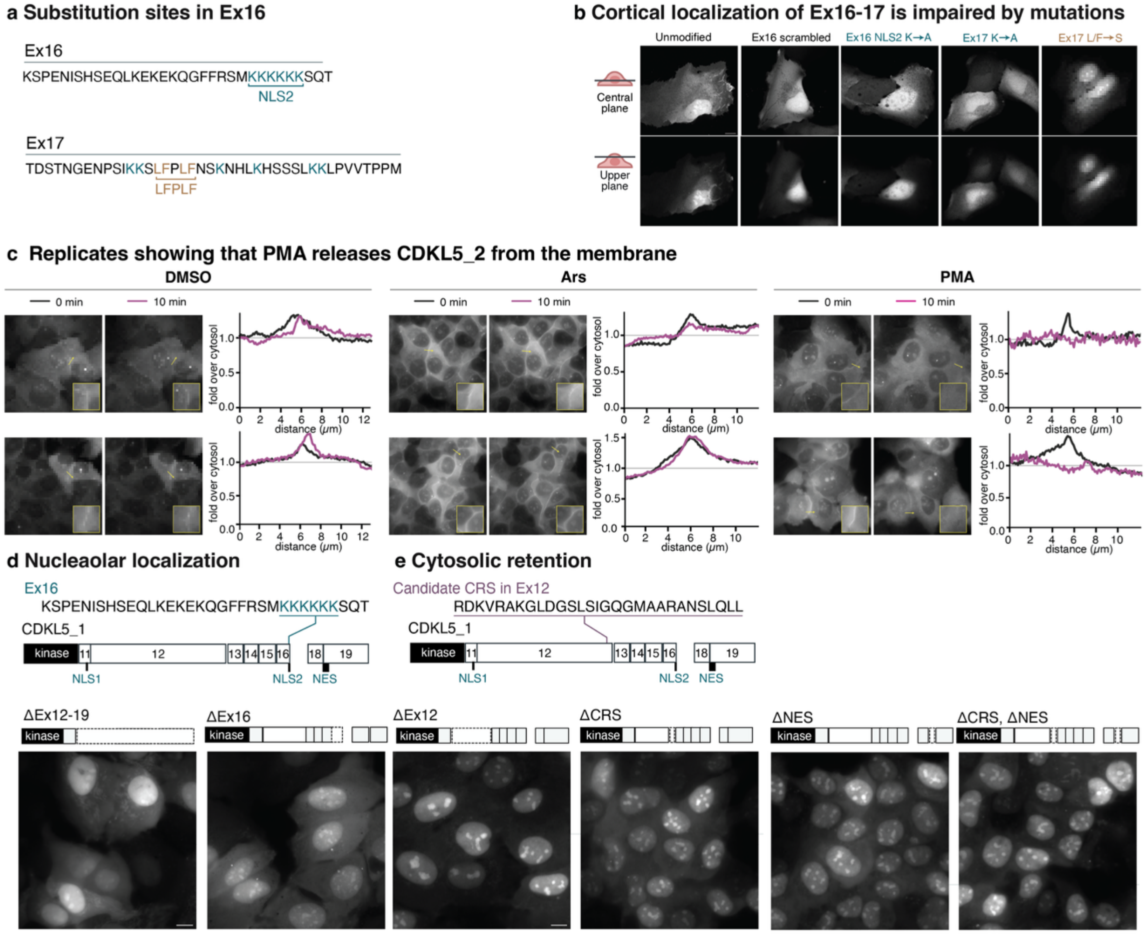



**Fig. S3| Sequence determinants of CDKL5 membrane, nuclear, nucleolar, and cytosolic targeting.** **a** Amino acid sequence encoded by Ex16 and Ex17. Teal marks lysine residues replaced by alanine in the six-lysine nuclear localization signal in Ex16 (NLS2) and at dispersed sites in Ex17. Orange marks the four leucine and phenylalanine residues replaced by serine within the Ex17 LFPLF motif. **b** Representative confocal microscopy images of U2OS cells transiently expressing mCh fused to Ex16-17 variants to assess membrane targeting. Mutants include a scrambled version of Ex16, K to A substitutions in Ex16, K to A substitutions in Ex 17, and hydrophobic L/F to S in a specific sequence of Ex17 (LFPLF). The central plane (top row) and upper plane (bottom row) show the lateral cortex and apical membrane ruffles, respectively. **c** Replicates of **Fig. 2b** showing that PMA but not DMSO or Ars induces CDKL5_2 release from the membrane in 10 min. **d** Construct schematics and representative epifluorescence images of mSc-tagged CDKL5 isoform 1 variants lacking Ex12-19 or Ex16. Nucleolar enrichment remains visible in both cases. **e** Schematics and corresponding fluorescence images of variants lacking Ex12, the candidate CRS in Ex12, the NES in Ex19, or both the CRS and NES. Dashed outlines in **c** and **d** indicate deleted segments. Scale bars in **c** and **d** and **e**, 10 µm.

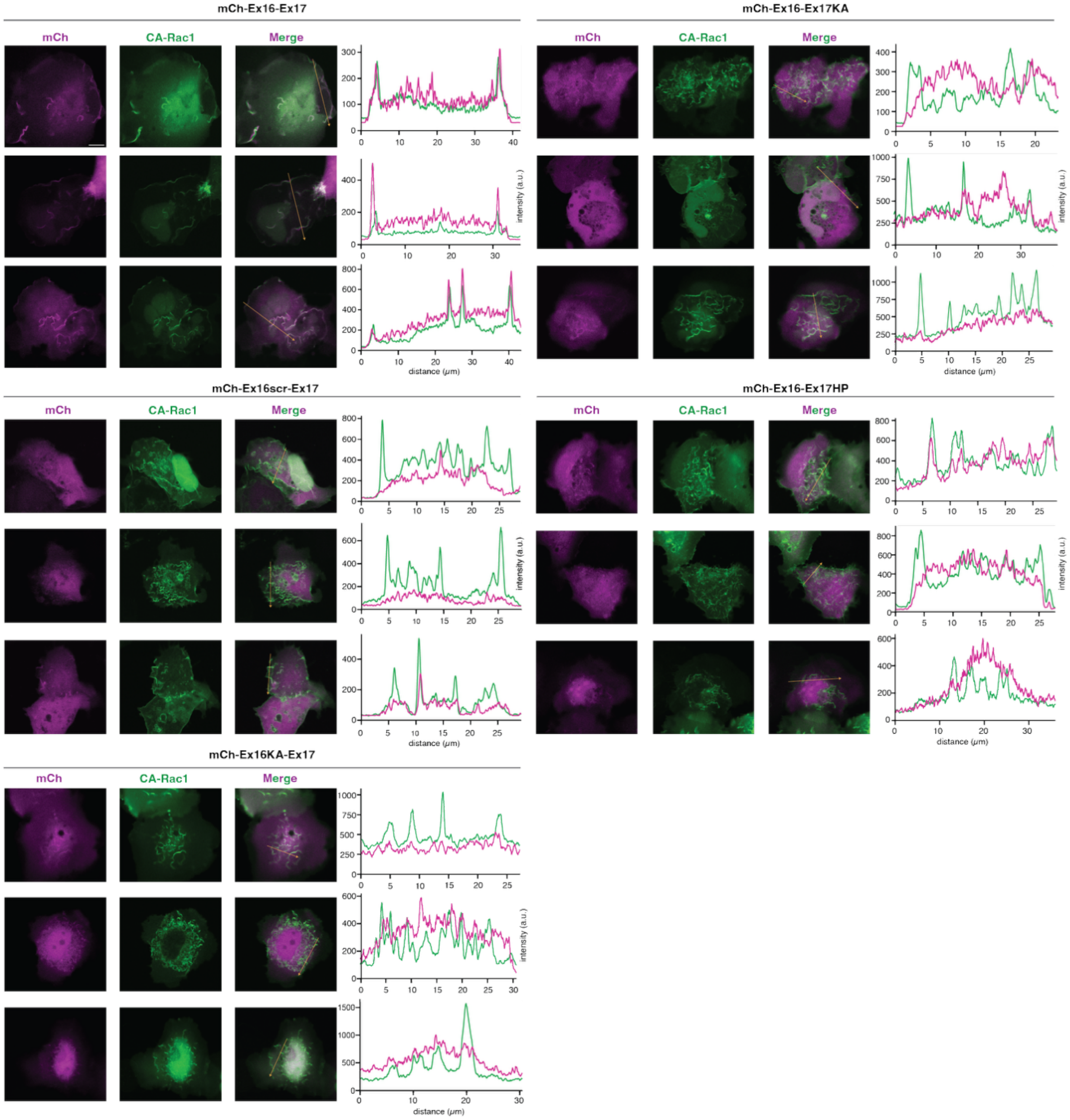


**Fig. S4| Mutants to study CDKL5 addressing at membrane ruffles.** The mCh-Ex16-17 mutant variants in **Fig. S3a** were co-expressed with constitutively active Rac1, and colocalization at the membrane ruffles was evaluated at the apical plane. Three cells for each construct are shown. Scale bar10 μm.

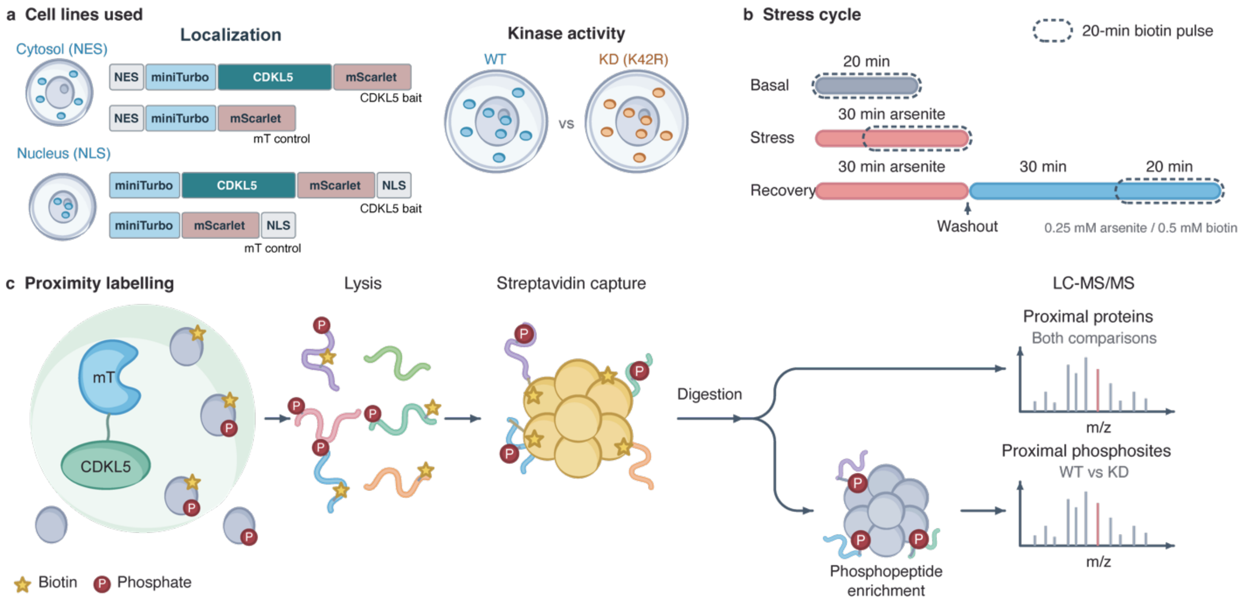


**Fig. S5| Experimental workflow for mapping CDKL5-proximal proteins and phosphosites|** **a** Two independent comparisons in U2OS CDKL5-KO cells expressing mT fusion proteins. Localization profiling compares cytosolic NES-mT-CDKL5-mSc or nuclear mT-CDKL5-mSc-NLS with the corresponding NES-mT-mSc or mT-mSc-NLS control. Kinase-activity profiling compares untargeted CDKL5-mT-mSc WT with the KD K42R variant. NES, nuclear export signal; NLS, nuclear localization signal. **b** Separate cultures receive a 20-min biotin pulse under basal conditions, during the final 20 min of a 30-min Ars treatment, or after 30 min of recovery following Ars washout. Recovery samples are collected 50 min after washout. Ars and biotin concentrations are 0.25 mM and 0.5 mM, respectively. Dashed outlines indicate biotin-labelling windows. **c** Following lysis, biotinylated proteins are captured with streptavidin and digested. Liquid chromatography-tandem mass spectrometry (LC-MS/MS) quantifies CDKL5-proximal proteins in both comparisons. The WT-versus-KD comparison additionally undergoes phosphopeptide enrichment using a $TiO_2$ resin for proximal phosphosite analysis. Phosphosite changes are normalized to proximal protein abundance where available. Gold stars indicate biotin; circles containing P indicate phosphate. Spectra are schematic.

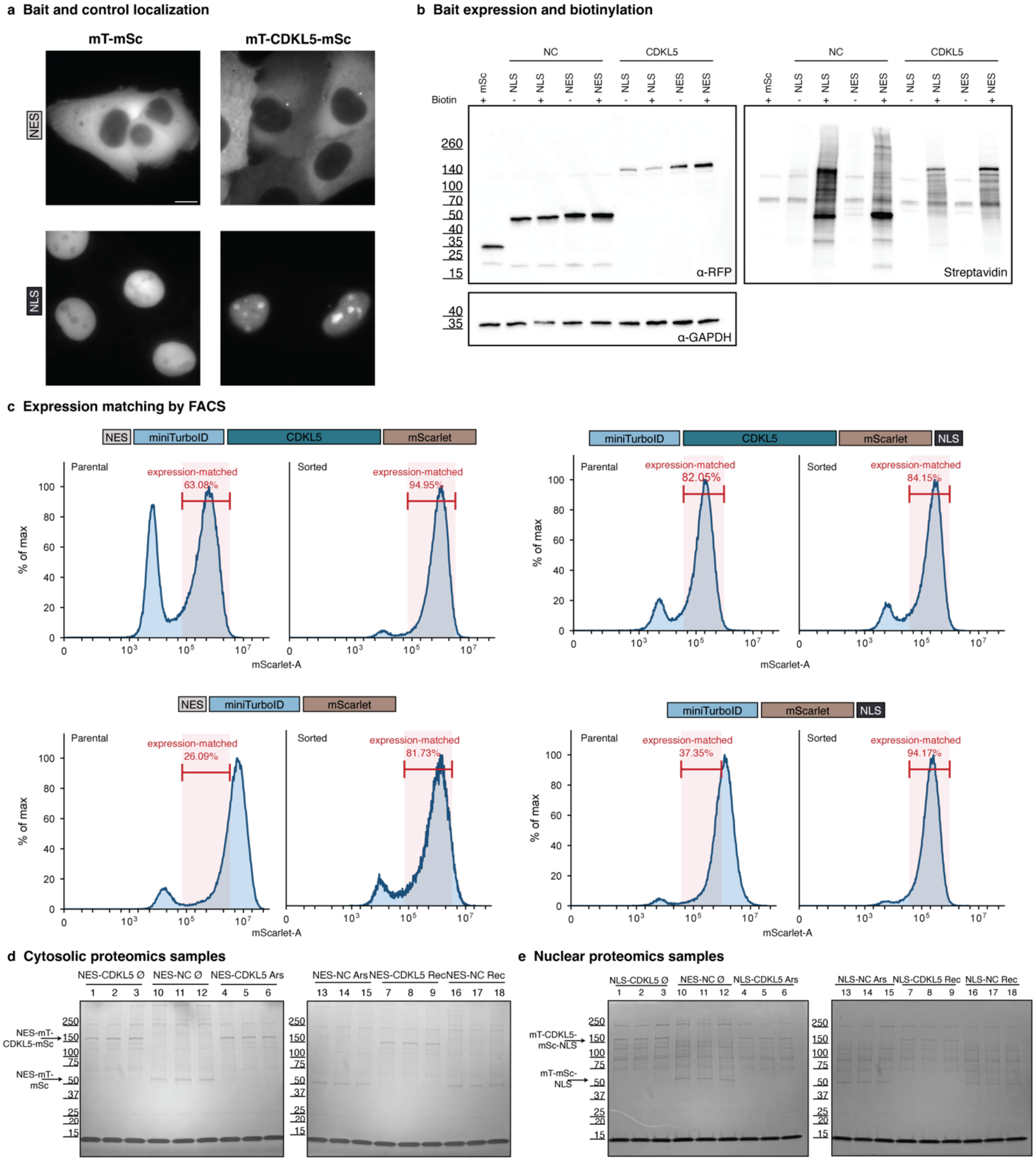


**Fig. S6| Optimization of compartment-targeted miniTurboID-CDKL5 baits in U2OS CDKL5 KO cells.** **a** Representative epifluorescence images of cells stably expressing NES-tagged (top) or NLS-tagged (bottom) negative-control (left) and CDKL5 (right) baits. Scale bar, 10 μm. **b** Immunoblot analysis of parental (unsorted) cell populations cultured with (+) or without (−) exogenous biotin. Cells expressing mSc alone served as an additional control. Anti-RFP detects the bait proteins, anti-GAPDH serves as a loading control, and streptavidin-HRP detects biotinylated proteins. **c** Flow cytometry of mSc fluorescence before and after FACS sorting. Cytosolic and nuclear constructs occupy the left and right halves, respectively, with CDKL5 baits above and negative controls below. Each pair shows parental (left) and sorted (right) populations. Shaded regions indicate the expression-matched gates used for sorting; percentages denote the cells within each gate. Histograms are normalized to their maximum (% of max). **d,e** Coomassie-stained SDS-PAGE gels of 10% of each streptavidin-resin eluate prepared for mass spectrometry from cytosolic (**d**) and nuclear (**e**) labeling experiments. Each set contains 18 samples: three biological replicates of CDKL5 and negative-control baits under basal (Ø), stress (Ars), and recovery (Rec) conditions. Arrows indicate bait proteins; the band at approximately 15 kDa corresponds to streptavidin released from the resin. Molecular masses are indicated in kDa. NC, negative control; mT, miniTurboID.

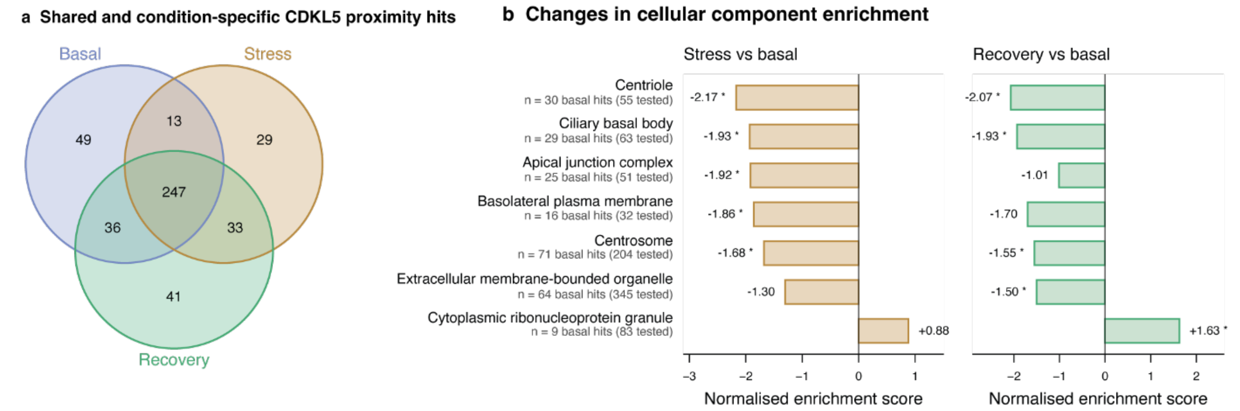


**Fig. S7| Remodeling of the cytosolic CDKL5 proxiome during stress and recovery| a** Venn diagram of the dynamic proxiome of cytosolic CDKL5. **b** Discovery gene-set shift analysis. Pre-ranked GSEA on Δlog2FC across Gene Ontology Cellular Component terms; 192 terms met the size and specificity criteria, and redundant terms were collapsed against their leading-edge overlap. Bars show the normalized enrichment score for stress versus basal (left) and recovery versus basal (right); labels give the number of set members that were CDKL5 hits at basal and, in parentheses, the number tested. Benjamini-Hochberg correction was applied across all 192 tests; *adjusted $p < 0.05$. Centriole, $p = 4.5 \times 10^{-4}$ and $3.8 \times 10^{-3}$; ciliary basal body, $p = 5.3 \times 10^{-3}$ and $4.4 \times 10^{-3}$; apical junction complex, $p = 0.013$ and 0.95; basolateral plasma membrane, $p = 0.034$ and 0.077; centrosome, $p = 5.3 \times 10^{-3}$ and 0.016; extracellular membrane-bounded organelle, $p = 0.14$ and $6.2 \times 10^{-3}$; cytoplasmic ribonucleoprotein granule, $p = 0.99$ and 0.042 (stress and recovery respectively).

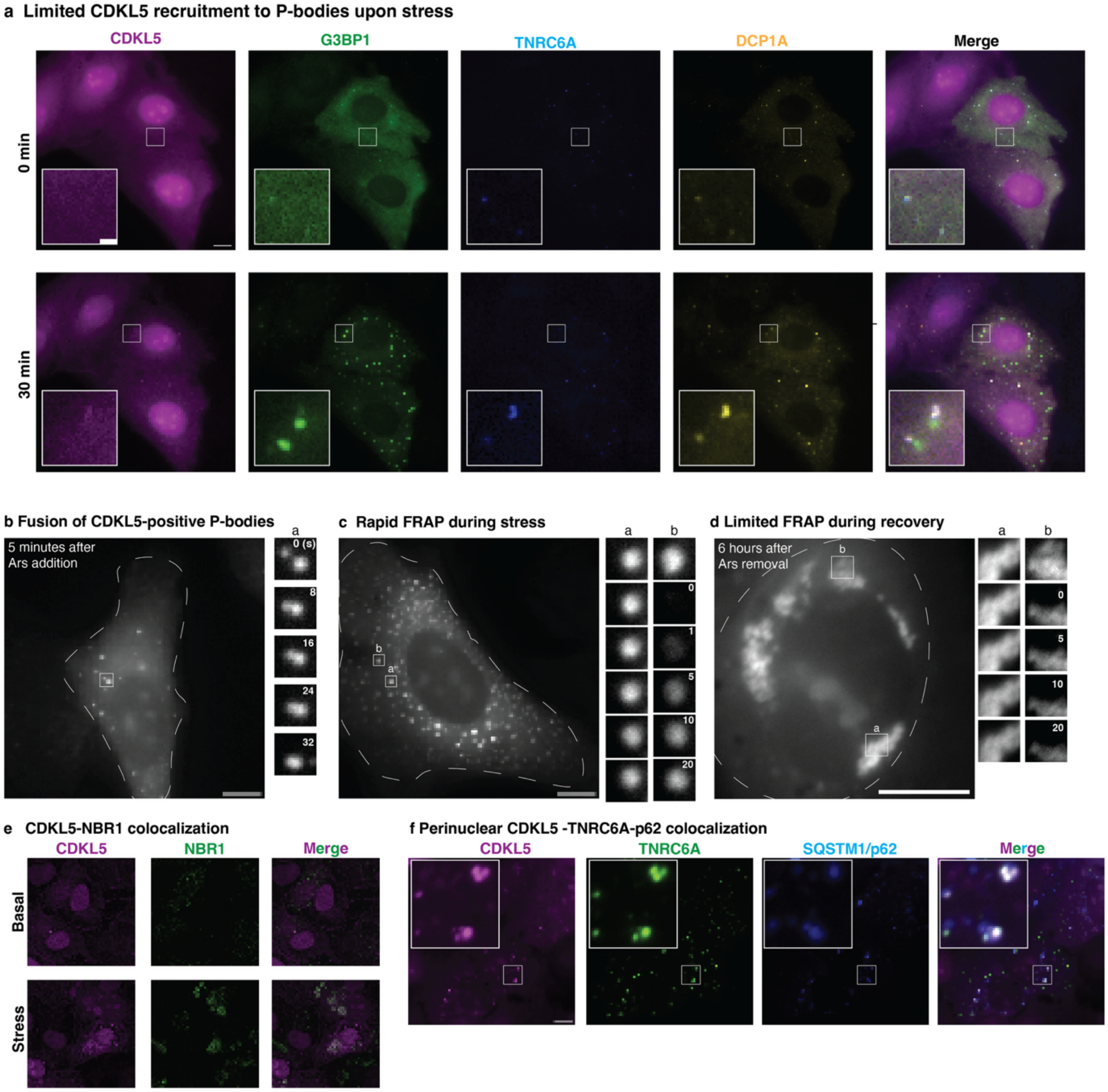


**Fig. S8| Stress-dependent dynamics of CDKL5-positive RNA granules and colocalization with autophagy receptors| a** Representative live epifluorescence images of full-length WT CDKL5–mSc (magenta) co-expressed with GFP-G3BP1 (green), mTagBFP2-TNRC6A (blue) and miRFP760nano-DCP1A (yellow), at 0 and 30 min of Ars stress. **b-d** CDKL5 was visualized using WT FL CDKL5 fused at its C-terminus to mSc expressed in U2OS CDKL5 KO cells during overexpression of TNRC6A-GFP to trigger CDKL5 recruitment to P bodies. Dashed lines indicate approximate cell boundaries. **b (left)** representative cell after five minutes of Ars treatment. **(right)** time-lapse images of the boxed region, showing fusion of two CDKL5-positive P-body condensates. **c (left)** Representative cell after five minutes of Ars treatment. **(right)** FRAP of two CDKL5-positive P bodies showing rapid recovery. **d (left)** Representative cell six hours after Ars washout, showing CDKL5-positive P bodies aggregating around the nuclear envelope. **(right)** FRAP of two CDKL5 positive P bodies showing little recovery. **e** CDKL5 and endogenous NBR1 do not show colocalization in the basal state but colocalize in Ars-treated cells after BafA1 supplementation. **f** Perinuclear colocalization of FL-mSc WT (magenta), GFP-TNRC6A (green), and BFP-SQSTM1/p62 (cyan) after 3 h of recovery. Insets show enlargements of the boxed regions. Scale bar, 10 µm.

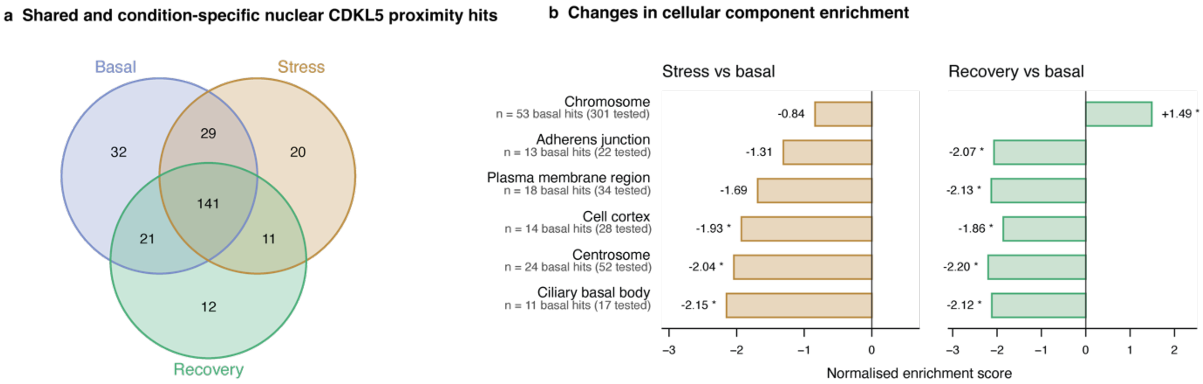



**Fig. S9| Remodeling of the nuclear CDKL5 proxiome during stress and recovery. a** Overlap of nuclear CDKL5 hits across the three conditions. **b** Discovery gene-set shift analysis across GO Cellular Component terms, redundant terms collapsed, Benjamini-Hochberg across all terms tested; *adjusted $p < 0.05$.

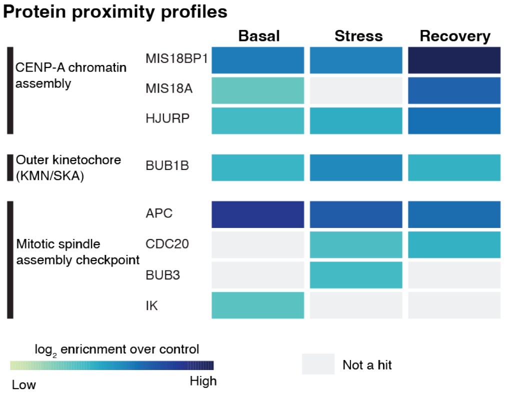



**Fig. S10| Proximity of nuclear CDKL5 to centromere assembly and mitotic regulatory proteins during the stress response.** Heatmap of proximity-enrichment profiles under basal, arsenite stress and recovery conditions for proteins associated with CENP-A assembly, the outer kinetochore and the spindle checkpoint. Proteins shown met the proximity-hit criterion in at least one condition. Color indicates $log_2$ fold enrichment relative to the free miniTurbo control; gray indicates that the protein did not meet the hit criterion in that condition.

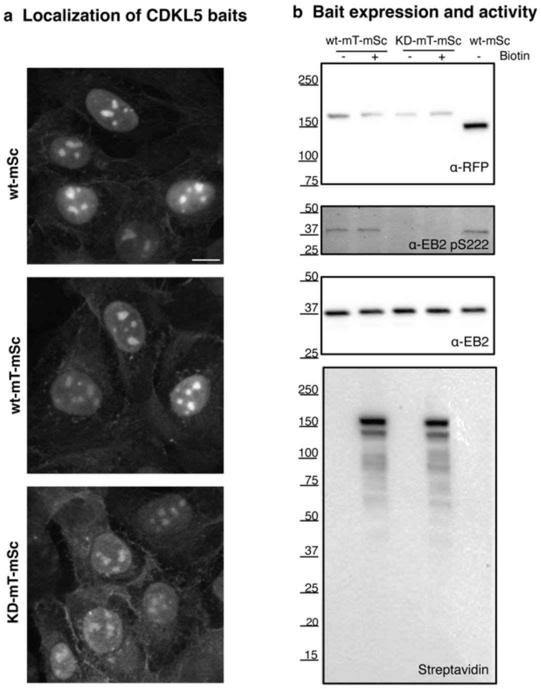


**Fig. S11| Evaluation of localization, expression, and activity of CDKL5 baits for differential proximity phosphoproteomics.** **a** U2OS CDKL5 KO stably expressing mT-tagged CDKL5 bait variants (middle, bottom). WT-mSc lacking miniTurbo served as the localization reference (top). **b** Immunoblot analysis of lysates from cell lines expressing the bait proteins cultured with (+) or without (−) added biotin. α-RFP was used to detect the baits (top), α-EB2 and α-EB2 pS222 to assess catalytic activity (middle), and streptavidin to detect biotinylated proteins (bottom). Scale bar, 10 µm. Molecular masses are indicated in kDa.

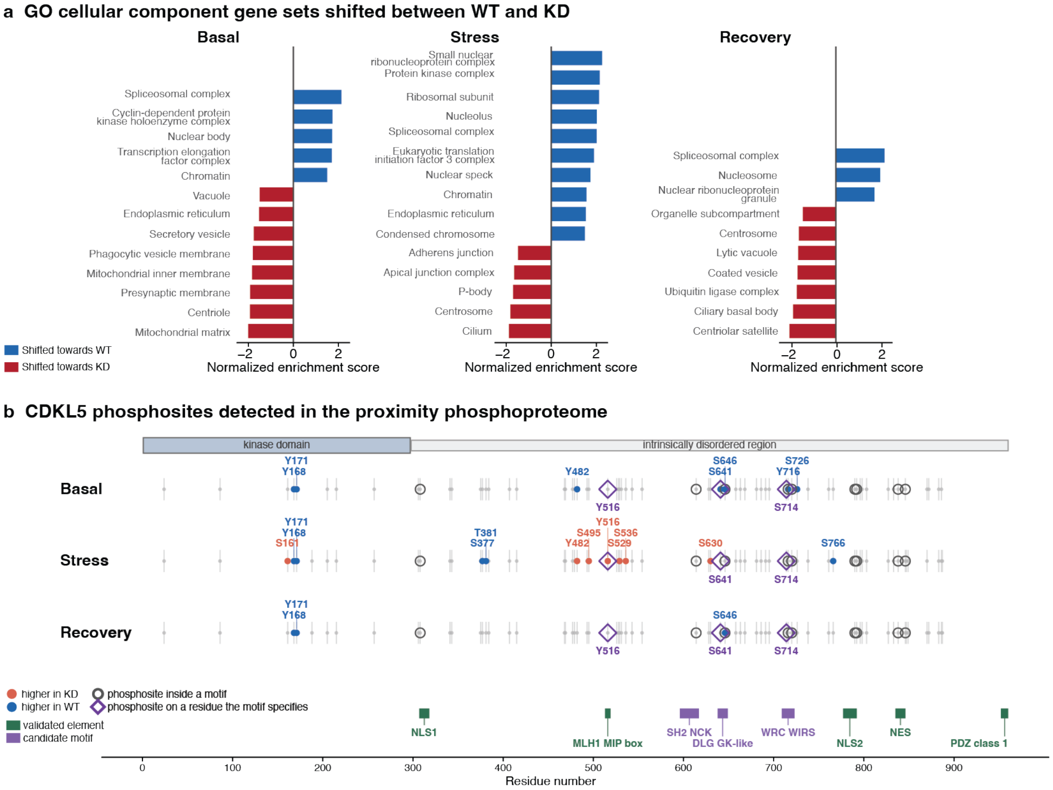


**Fig. S12 | Compartment-level enrichment and CDKL5 phosphosite differences between WT and KD.** **a** Pre-ranked gene-set enrichment analysis of GO Cellular Component terms under basal conditions, arsenite stress and recovery. All quantified proteins were ranked by limma moderated *t*-statistics without a cutoff. Positive normalized enrichment scores indicate enrichment towards WT (blue); negative scores indicate enrichment towards KD (red). Benjamini–Hochberg correction was applied separately within each condition and displayed categories are significant according to adj. $p < 0.05$. **b** CDKL5 phosphosites detected in the proximity phosphoproteome, mapped to the canonical sequence (UniProt O76039). Colored points indicate sites differing between WT and KD at nominal $P < 0.05$ and $|\log_2 \text{ fold change}| > 0.58$: blue, higher in WT; orange, higher in KD. Grey points indicate other detected sites. Open grey circles mark phosphosites within motifs at positions unconstrained by the motif pattern; purple diamonds mark phosphosites at motif-specified positions. Validated sequence elements (green) and candidate motifs (purple) are shown below. Phosphorylation at motif-specified positions may be required for binding, as proposed for the DLG GK-like ligand[4], or inhibit binding, as predicted for MIP-box Y516[5] and WIRS S714[6]. Source data are provided in **Supplementary Data 6 and 7**.

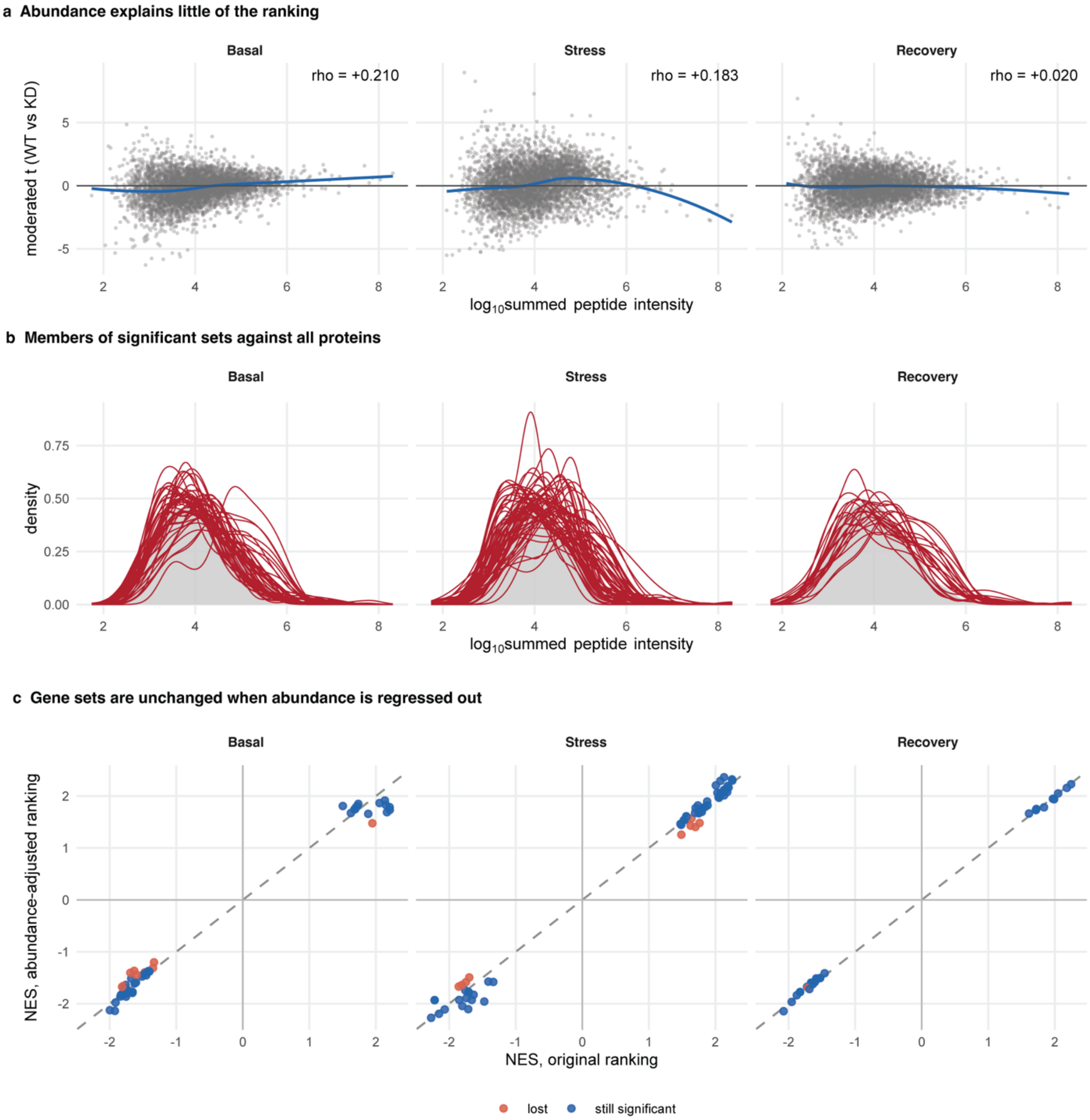


**Fig. S13| The compartment-level shift is not explained by protein abundance.** Abundance is the summed intensity of detected peptides per protein per condition; all panels are split by condition (basal, stress, recovery). **a** The gene-set ranking statistic (limma moderated $t$) against $log_{10}$ abundance for every quantified protein. The two are only weakly related (Spearman $\rho$ = +0.210, +0.183 and +0.020), so abundance explains little of the ranking. **b** Distribution of $log_{10}$ abundance for proteins belonging to significant gene sets (red) against all quantified proteins (grey). Significant sets are not simply collections of abundant proteins. **c** Normalized enrichment score on the original ranking against the score obtained after regressing the ranking statistic on $log_{10}$ abundance by loess and repeating the analysis on the residuals. Points on the dashed diagonal are unaffected by the adjustment; color indicates whether a set remained significant. Of 140 sets significant on the unadjusted ranking, 120 (86%) remained significant after adjustment, enrichment scores before and after correlated at $r = 0.997$, and no set changed sign.

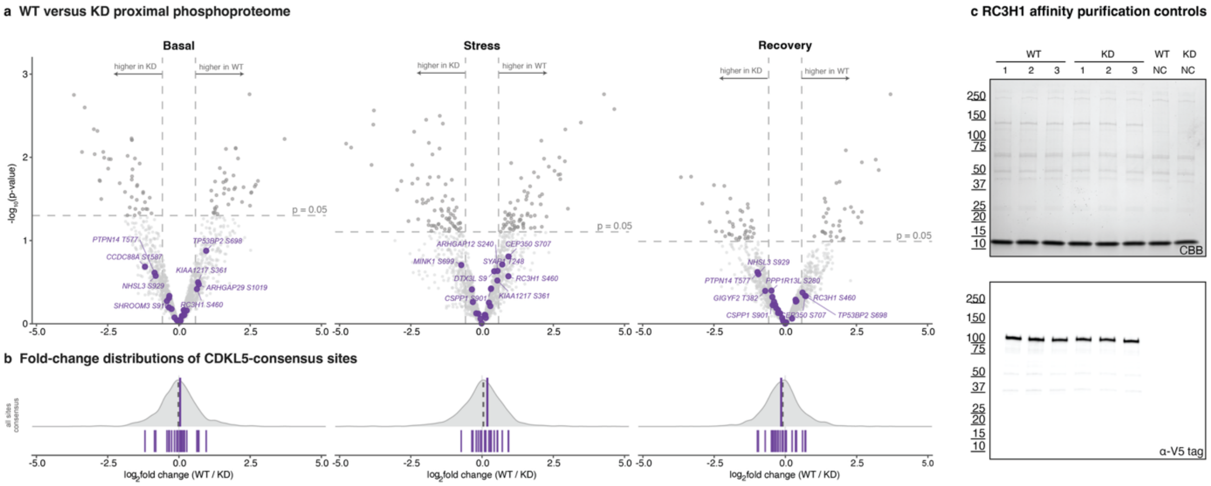


**Fig. S14| CDKL5-consensus phosphosite analysis and RC3H1 affinity-purification controls.** **a** Volcano plots comparing WT and kinase-dead (KD) CDKL5 proximal phosphoproteomes under basal conditions, arsenite stress and recovery. Phosphosites matching the CDKL5 consensus RPXS/T are highlighted in purple; other sites are grey. Positive $\log_2$ fold changes indicate higher abundance in WT; negative values indicate higher abundance in KD. Dashed lines mark nominal $P = 0.05$ and $|\log_2 \text{ fold change}| = 0.58$. Consensus sites constitute approximately 1.2% of quantified sites. No phosphosite reaches $q \leq 0.05$ in any condition. **b** Fold-change distributions of all quantified phosphosites (grey densities), with individual consensus sites shown as purple ticks. Consensus-site distributions were compared with the remaining sites by permutation testing. **c** Coomassie brilliant blue (CBB)-stained SDS-PAGE gel (top) and α-V5 immunoblot (bottom) analyses of streptavidin-precipitated V5-SBP-RC3H1 after expression in either CDKL5 WT or KD stable cell lines and Ars exposure. NC: negative control, empty vector.

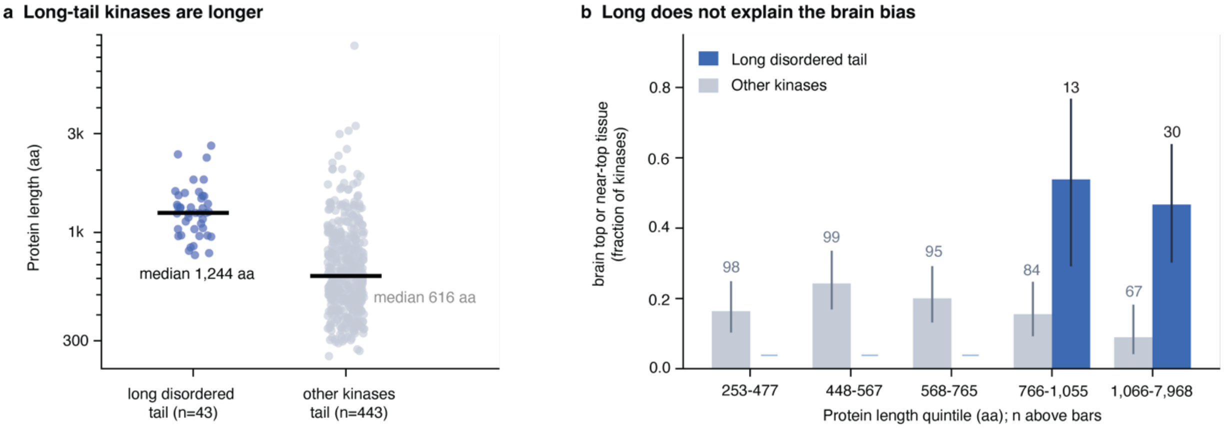


**Fig. S15 | Protein length and brain-biased expression of kinases with long disordered C-terminal tails.** **a** Protein lengths of human kinases with ≥300 predicted disordered residues C-terminal to the catalytic domain (long-tail kinases; blue, n = 43) and all other kinases (grey, n = 443). Each point represents one kinase; horizontal bars indicate group medians (1,244 and 616 amino acids, respectively). **B** Fraction of brain-biased kinases within each protein-length quintile, defined across all 486 kinases. Brain-biased expression was defined as brain nTPM ≥0.85 × the maximum across tissues (Human Protein Atlas tissue-consensus data; eight CNS regions pooled). Colors are as in **a**; quintile boundaries are indicated on the x axis. Dashes indicate the absence of long-tail kinases in the three shortest quintiles. Numbers above bars indicate total kinases per group and quintile; error bars show Wilson 95% confidence intervals. Brain-biased expression is more frequent among long-tail kinases within both two longest quintiles.

| ID | Plasmid | Purpose | Source |
| --- | --- | --- | --- |
| pLL498 | pLVX-TetOne-Puro-CDKL5-mScarlet WT | Imaging of CDKL5_1 | This work |
| pLL501 | pLL501_pLVX-TetOne-Puro-CDKL5-mScarlet KD | Imaging of CDKL5_1 Kinase Dead | This work |
| pLL515 | pLVX-TetOne-Puro-K2-mScarlet | Imaging of CDKL5 Catalytic Domain | This work |
| pLL516 | pLL516_pLVX-TetOne-Puro-K2-mScarlet KD | Imaging of CDKL5 Catalytic Domain Kinase Dead | This work |
| pLL517 | pLVX-TetOne-Puro-IDR-mScarlet | Imaging of CDKL5 IDR | This work |
| pLL968 | pLVX-TetOne-Puro-CDKL5_2-mScarlet | Imaging of CDKL5_2 | This work |
| pLL965 | pLVX-TetOne-Puro-CDKL5_3-mScarlet | Imaging of CDKL5_3 | This work |
| pLL978 | pLVX-TetOne-Puro-CDKL5_4-mScarlet | Imaging of CDKL5_4 | This work |
| pLL626 | 17578-GFP-NPM WT | Imaging of NPM1 | Addgene |
| pLL731 | mitoGFP | Imaging of mitochondria | Wiseman lab |
| pLL1146 | pcDNA3_mCherry | Transient expression of mCherry | This work |
| pLL1148 | pcDNA3-mCherry_Ex17 | Imaging of aa 793-633 of CDKL5_2 | This work |
| pLL1176 | pcDNA3-mCherry_Ex16_17_18_NES | Imaging of aa 760-888 of CDKL5_2 | This work |
| pLL1222 | pcDNA3-mCherry_Ex16_17_18 | Imaging of aa 760-873 of CDKL5_2 | This work |
| pLL1226 | pcDNA3-mCherry_Ex16_17 | Imaging of aa 760-633 of CDKL5_2 | This work |
| pLL1228 | pcDNA3-mCherry_Ex17_18_NES v2 | Imaging of aa 793-888 of CDKL5_2 | This work |
| pLL1227 | pcDNA3-mCherry_Ex16_18 v2 | Imaging of aa 760-832 of CDKL5_1 | This work |
| pLL1280 | pcDNA3-mCherry_Ex16sc_17 | pLL1226 with scrambled Ex16 | This work |
| pLL1281 | pcDNA3-mCherry_Ex16_KA_Ex17 | pLL1226 with K to A mutations in Ex16 | This work |
| pLL1282 | pcDNA3-mCherry_Ex16_17_KA | pLL1226 with K to A mutations in Ex17 | This work |
| pLL1283 | pcDNA3-mCherry_Ex16_17_HP_Pol | pLL1226 with LFPLF to SSPSS mutation in Ex17 | This work |
| pLL1313 | 12981-pcDNA3-EGFP-Rac1-Q61L | Induction and imaging of membrane ruffles | Addgene |
| pLL1253 | pcDNA3_mCherry_Ex11 | Imaging of aa 276-326 of CDKL5_1 | This work |
| pLL1259 | pcDNA3_mCherry-Ex16 | Imaging of aa 760-792 of CDKL5_1 | This work |

| | | | |
|---|---|---|---|
| pLL1276 | pcDNA3_mCherry-NLS2 | Imaging of aa 781-792 of CDKL5_1 | This work |
| pLL1275 | pLL1275_pcDNA3_mCherry-Ex16(dNLS2) | with deletion of NLS2 | This work |
| pLL513 | pLVX-TetOne-Puro-CD-mScarlet wt | Imaging of CDKL5(ΔEx12-19) | This work |
| pLL969 | pLVX-TetOne-Puro-CDKL5(d779-792)-mScarlet | Imaging of CDKL5(ΔNLS2) | This work |
| pLL1261 | pLVX-TetOne-Puro-CDKL5-mScarlet dEx16 | Imaging of CDKL5(ΔEx16) | This work |
| pLL1221 | pcDNA3-mCherry_Ex12 | Imaging of aa 327-648 of CDKL5_1 | This work |
| pLL1265 | pcDNA3-mCherry_Ex12scrmb | Imaging of scrambled aa 327-648 of CDKL5_1 | This work |
| pLL887 | pLVX-TetOne-Puro-CDKL5(d327-648)-mScarlet | Imaging of CDKL5(ΔEx12) | This work |
| pLL966 | pLVX-TetOne-Puro-CDKL5(d617-645)-mScarlet | Imaging of CDKL5(ΔCRS) | This work |
| pLL970 | pLVX-TetOne-Puro-CDKL5(d831-845)-mScarlet | Imaging of CDKL5(ΔNES) | This work |
| pLL981 | pLVX-TetOne-Puro-CDKL5(d617-645_831-845)-mScarlet | Imaging of CDKL5(ΔCRS ΔNES) | This work |
| pLL586 | pLVX-TetOne-Puro-mScarlet | mScarlet negative control | This work |
| pLL588 | pLVX-TetOne-Puro-MiniTurbo-CDKL5-mScarlet-NLS | Nuclear confined CDKL5 for MiniTurboID | This work |
| pLL589 | pLVX-TetOne-Puro-NES-MiniTurbo-CDKL5-mScarlet wt | Cytosolic confined CDKL5 for MiniTurboID | This work |
| pLL593 | pLVX-TetOne-Puro-MiniTurbo-mScarlet-NLS | Nuclear confined MiniTurboID | This work |
| pLL594 | pLVX-TetOne-Puro-NES-MiniTurbo-mScarlet | Cytosolic confined MiniTurboID | This work |
| pLL1080 | pcDNA3.1-CDKL5-mScarlet | Transient CDKL5 overexpression in HEK293T | This work |
| pLL1081 | pcDNA3.1-mScarlet-CDKL5 | Transient CDKL5 overexpression in HEK293T | This work |
| pLL1064 | 27422_pEGFP-C3-ZO-2 | Transient ZO-2 overexpression in HEK293T | Addgene |
| pLL629 | 135997_pEGFP-C1-G3BP1-WT | Transient expression of G3BP1 | Addgene |
| pLL642 | 25035-pT7-EGFP-C1-HsTNRC6A | Transient expression of TNRC6A | Addgene |
| pLL641 | 153972-GFP-Dcp1a | Transient expression of Dcp1a | Addgene |
| pLL793 | pRK5-mTagBFP2-SQSTM1 | Transient expression of SQSTM1 | This work |
| pLL1307 | pLVV-EF1α-PGK-Puro-CDKL5-mScarlet WT | Constitutive expression of CDKL5 WT | This work |
| pLL1030 | pCDNA5-FRT-TO-FR_DCP1a-G_G3BP1-B_GW182 | Stable expression of RNA condesnsate markers | This work |

| | | | |
|---|---|---|---|
| pLL906 | pLVX-TetOne-Puro-CDKL5-Flag | Expression of CDKL5 in YAP experiment | This work |
| pLL907 | pLVX-TetOne-Puro-CDKL5-Flag KD | Expression of CDKL5 KD in YAP experiment | This work |
| pLL967 | pLVX-TetOne-Puro-CDKL5-MiniTurboID-mScarlet | CDKL5 for whole cell MiniTurboID | This work |
| pLL979 | pLVX-TetOne-Puro-CDKL5-MiniTurbo-mScarlet KD | CDKL5 KD for whole cell MiniTurboID | This work |
| pLL1180 | 148637_pT7-V5-SBP-C1-HsRoquin1_AE | Roquin-1 overexpression for IP | Addgene |

**Supplementary Table 1.** List of plasmids used in this work.

### Methods

#### Plasmid construction

All cloning steps were performed via PCR and standard Gibson assembly. Codon-optimized CDKL5_1-mScarlet WT (CDKL5-mSc) cDNA was obtained by synthesis from Twist Bioscience and cloned into a pTwist-Puro plasmid. For stable expression, the same gene was subcloned into the Lenti-X-Tet-One System Vector (pLVX-TetOne, Takara Bio USA, Inc.). The other CDKL5 isoforms were generated via either deletion or insertion of exon-specific fragments. The Kinase Dead (KD) and deletion mutants were generated via site-directed mutagenesis. For some studies, the C-terminal mScarlet sequence was replaced by a Flag tag.

For compartmentalized proximity labeling experiments, a mT encoding sequence was cloned at the 5’ end of the CDKL5-mSc gene into the pLVX-TetOne plasmid. Then either a 5’ NES or a 3’ NLS was added to the coding sequence. The corresponding negative controls were generated by deletion of the CDKL5 gene.

For the differential proximity labeling and spatial phosphoproteomics experiments, the mT sequence was cloned between the CDKL5 genes (either WT or KD) and mSc.

All the mCherry-IDR fusions were transiently expressed using a pcDNA3.1 backbone.

Biomolecular condensates and the cell membrane were labeled with the following Addgene plasmids: GFP-NPM WT (#17578) for the nucleoli, pEGFP-C3-ZO-2 (#27422) for the tight junctions, pEGFP-C1-G3BP1-WT (#135997) for stress granules, pT7-EGFP-C1-HsTNRC6A (#25035), and GFP-Dcp1a (#153972) for P-bodies, pcDNA3-EGFP-Rac1-Q61L (#12981) for constitutive active (CA) Rac1. For the labeling of SQSTM1, the GFP sequence in pRK5-mEGFP-SQSTM1-WT (#194582) was replaced by mTagBFP2.

The COX8-GFP plasmid was a kind gift from the Wiseman lab (The Scripps Research Institute).

For the stable co-expression of CDKL5 variants with multiple RNA granules markers, CDKL5-mSc WT, CDKL5-mSc KD, and mSc alone were cloned into the lentiviral pLVV-EF1α-PGK-Puro plasmid (Snapgene), while the miRFP670nano3-DCP1A_P2A_eGFP-G3BP1_T2A_mTagBFP2-GW182 tricistronic cassette was cloned in the pcDNA5/FRT/TO integrative plasmid (Invitrogen).

Roquin-1 overexpression for immunoprecipitation was achieved with the pT7-V5-SBP-C1-HsRoquin1_AE plasmid (#148637, Addgene). The complete list of plasmids used in this work is in **Supplementary Table 1**.

#### Cell lines and culture conditions

For this study, HEK293T, U2OS Flp-In T-Rex, and U2OS Flp-In T-Rex CDKL5 KO cell lines were used[7,8]. The latter was a kind gift from John Rouse (University of Dundee, UK). All the cell lines were cultured at 37 °C with 5% $CO_2$ in Dulbecco’s Modified Eagle Medium (DMEM) with 4.5 g/L glucose, L-glutamine and sodium pyruvate, supplemented with 100 U/mL penicillin, 100 µg/mL streptomycin, and 10% fetal bovine serum (Corning).

Most of the CDKL5 and mT-derived genes were expressed using lentiviral plasmids. The recombinant and the virus packaging plasmids, psPAX2 (#12260, Addgene) and pMD2.G (#12259, Addgene) were co-transfected into HEK293T cells. After 48 h, the viral particles were harvested and 0.45 µm-filtered before infecting U2OS Flp-In T-Rex CDKL5 KO cells in the presence of 8 µg/mL polybrene. After 16 hours, the culture medium was replaced with fresh DMEM, and after 24 h, recombinant cells were selected with 2 µg/mL puromycin for one week.

Bait and control lines were matched for expression before proximity labelling. Populations were sorted on a Beckman Coulter MoFlo Astrios using the mScarlet signal, and expression was verified after expansion on a NovoCyte Quanteon analyser (Agilent) 24 h after induction with 1 µg/mL doxycycline. Gating was debris exclusion on FSC-A versus SSC-A, followed by singlet gates on FSC-A versus FSC-H and SSC-A versus SSC-H; gate parameters were derived from the parental NES-mT-CDKL5-mSc sample and held fixed for all samples. An expression-matched window was defined as mScarlet-A 71,047–3,359,551, spanning the 1st to 99th percentile of the mScarlet-high peak of the sorted NES-mT-CDKL5-mSc line. After sorting, median mScarlet-A differed between bait and control by 1.09-fold in the cytosolic pair (900,872 versus 979,184) and 1.19-fold in the nuclear pair (259,114 versus 218,101), compared with 3.5-fold and 3.0-fold in the parental populations, with the control higher in both. For transient expression in microscopy experiments, cells in a 35 mm Mattek glass dish were transfected with 0.5-1.0 µg of plasmids for 24 hours before imaging.

For transient expression in pulldown experiments of Roquin1, U2OS Flp-In T-Rex CDKL5 KO cell lines with stable integration of either the pLVX-CDKL5 WT or KD plasmids were seeded in 100 mm Petri dishes. Recombinant expression was induced with 1 µg/mL doxycycline for 24 hours when the dishes were 80% confluent. Contextually, transient transfection of pT7-V5-SBP-C1-HsRoquin1_AE was performed with 6 µg plasmid.

Integration into the Flp-In T-Rex site was achieved by co-transfecting 9 µg pOG44 plasmid (#209087, Addgene) with 1 µg pcDNA 5/FRT/TO plasmid carrying the insert of interest in an 80% confluent U2OS Flp-In T-Rex CDKL5 KO 100 mm dish culture. After 24 hours, selection was performed with 100 µg/mL hygromycin B for 10 days until appearance of single colonies that were further selected via FACS.

#### Cell treatment and proximity labeling

FACS-sorted cell lines were expanded in the presence of 0.25 µg/mL puromycin in T175 flasks. Then, recombinant expression was induced with 1 µg/mL doxycycline for 24 hours when the flasks were 80% confluent. For the basal proxiome, 0.5 mM biotin was added to cell cultures for 20 min before harvest. For the stress condition, the cell lines were exposed to 0.25 mM Ars for 30 min, and labeled during the last 20 min. To label recovery-dependent proximal proteins, 30 min stress was triggered, and then each culture was washed three times with fresh medium before being exposed to standard culture medium. Biotin was finally added after 30 min, and the cells were collected after the 20 min labeling window. Cell harvest was performed with 7 mL 0.05% Trypsin (Gibco) and 23 mL of complete medium. After centrifugation (500*g*, 5 min), cells were resuspended in 1 mL PBS, pelleted again (500*g*, 5 min), and stored at – 80 °C after PBS aspiration.

#### Sample preparation for proteomics experiments

Biotinylated proteins obtained from the mT experiments were processed using a modified protocol from Schreiber et al., 2024[9]. Frozen cellular pellets were resuspended in modified RIPA buffer (50 mM TrisHCl pH 7.5, 150 mM NaCl, 1 mM EGTA, 1.5 mM $MgCl_2$, 1% NP-40 equivalent, 0.1% SDS) supplemented with the cOmplete EDTA-Free protease inhibitor cocktail (Roche) and the Pierce Halt Phosphatase Inhibitor (ThermoFisher Scientific), using 10 µL buffer per milligram of pellet. Suspensions were sonicated at 4 °C (three cycles of 10 s on, 5 s off) at 30% amplitude with a Model Q500 Sonicator (Qsonica, CT USA) equipped with a 1/16 in diameter probe (#4417, Qsonica) and a microtip coupler (#4421, Qsonica). Then, each sample was supplemented with 250 U benzonase (Millipore Sigma) and incubated for 15 min at 4 °C on a rotator. Finally, the SDS concentration was brought to 0.4%, and the samples were agitated for 5 min at 4 °C. After centrifugation (20,000*g*, 20 min, 4 °C), equal volumes from all normalized supernatants were processed for affinity purifications.

For precipitation of biotinylated proteins, all centrifugation steps were performed under the same conditions (400*g*, 1 min, 4 °C). A streptavidin Sepharose High Performance affinity resin (Cytiva, 80% slurry) was washed three times with 1 mL modified RIPA buffer and then resuspended in the same buffer to achieve a 50% resin slurry. 36 µL of 50% resin slurry was added to ~ 1 mL of soluble lysate fractions and incubated for 3 hours at 4 °C with mild agitation. After intermediate centrifugation and supernatant aspiration steps, the resin was washed with 1 mL of modified RIPA buffer, then SDS-Wash buffer (50 mM Tris-HCl, pH 7.5, 2% SDS), and finally two other washes with modified RIPA buffer. After the last centrifugation step, elution was performed in two steps. 50 µL 4x Laemmli buffer (277.8 mM TrisHCl, pH 6.8, 44.4% glycerol, 4.4% SDS, 200 mM DTT) was added to the resin and incubated at 95 °C for 5 min. Tubes were then moved to ice for 2 min and centrifuged (1,500*g*, 1 min, 20 °C). The supernatant was preserved, and the resin resuspended with a further 50 µL 4x Laemmli buffer before a final centrifugation (1,500g, 1 min, 20 °C). The supernatant was pooled with the first eluate.

Roquin1 enrichment was performed similarly, exploiting the N-terminal streptavidin-binding peptide in the V5-SBP-C1-HsRoquin1 construct. In this case, cellular pellets were resuspended in 1 mL NET buffer (50 mM TrisHCl pH 7.5, 150 mM NaCl, 1 mM EGTA, 1.5 mM MgCl2, 0.1%Triton X-100)[10] supplemented with Pierce Protease and Phosphatase Inhibitor Mini Tablets, EDTA-free (ThermoFisher Scientific), and 250 U benzonase and incubated in a tube rotator for 30 min at 4 °C. After centrifugation (20,000*g*, 20 min, 4 °C), the supernatants were incubated with prewashed 40 µL streptavidin resin and incubated for 1 hour at 4 °C with mild agitation. Then, suspensions were centrifuged and the supernatants discarded. Finally, the resin was washed three times with 1 mL NET buffer before elution with 70 µL 4x Laemmli buffer at 95 °C for 5 min.

#### MS identification and quantification of proxiome samples

Proximity labeling samples were precipitated by methanol/chloroform and redissolved in 8 M urea/100 mM TEAB, pH 8.5. Proteins were reduced with 5 mM tris(2-carboxyethyl)phosphine hydrochloride (TCEP, Sigma-Aldrich) and alkylated with 10 mM chloroacetamide (Sigma-Aldrich). Proteins were digested overnight at 37 °C in 2 M urea/100 mM TEAB, pH 8.5, with trypsin (Promega). The digested peptides were labeled with 18-plex TMTpro (Thermo) according to manufacturer’s instructions; pooled samples were fractionated by basic pH reversed phase (Thermo) and dried. Fractionated peptides were resuspended in 0.1% formic acid in water, centrifuged and transferred to autosampler vials for injection.

The TMT labeled samples were analyzed on a Fusion Eclipse mass spectrometer (Thermo) controlled by Thermo Xcalibur. Fractionated samples were injected directly into a 25 cm, 100 µm ID column packed with BEH 1.7 µm C18 resin (Waters) and separated at a flow rate of 300 nL/min on a Vanquish Neo LC (Thermo). Buffer A and B were 0.1% formic acid in water and 0.1% formic acid in 80% acetonitrile, respectively. A gradient of 5–15% B over 32 min, an increase to 30% B over 120 min, an increase to 45% B over 30 min and held at 90% B for 18 min was used, for a total run time of 200 min. Peptides were eluted from the tip of the column and nanosprayed directly into the mass spectrometer by application of 2.8 kV at the back of the column. The Eclipse was operated in a data dependent mode. Full MS1 scans were collected in the Orbitrap at 120k resolution. The cycle time was set to 3 s, and within these 3 s the most abundant ions per scan were selected for CID MS/MS in the ion trap. MS3 analysis with multinotch isolation (SPS3) was utilized for detection of TMT reporter ions at 60k resolution[11]. Monoisotopic precursor selection was enabled and dynamic exclusion was used with exclusion duration of 60 s.

Protein and peptide identification were done with Integrated Proteomics Pipeline – IP2 (Integrated Proteomics Applications, version 6.0.1). Tandem mass spectra were extracted from raw files using RawConverter version 1.1.0.18[12] and searched with ProLuCID version 1.4.2[13] against UniProt human database. The search space included all fully-tryptic and half-tryptic peptide candidates. Carbamidomethylation on cysteine and TMTpro on lysine and peptide N-term were considered as static modifications. Data was searched with 50 ppm precursor ion tolerance and 600 ppm fragment ion tolerance. Identified proteins were filtered using DTASelect version 2.1.4[14] utilizing a target-decoy database search strategy to control the false discovery rate to 1% at the protein level[15]. Quantitative analysis of TMT was done with Census version 2.51[16] filtering reporter ions with 20 ppm mass tolerance and 0.6 isobaric

#### MS identification and quantification of biotinylated and phosphorylated samples in differential phospho-proxiomics and Roquin1 pulldown

Biotinylated proteins were reduced with 10 mM dithiolthreitol for 15 min at 80 °C, alkylated with 20 mM iodoacetamide for 20 min at room temperature, then supplemented with a final concentration of 1.2% phosphoric acid and 695 µL of S-Trap (Protifi) binding buffer (90% MeOH/100mM TEAB). Proteins were trapped on the S-Trap micro cartridge, digested using 1 ug of sequencing grade trypsin (Promega) for 1 hr at 47C, and eluted using 50 mM TEAB, followed by 0.2% FA, and lastly using 50% ACN/0.2%FA. 10% of the sample was used for the unbiased analysis; 90% of the sample was enriched for phosphopeptides. All samples were then lyophilized to dryness.

**Phosphopeptide Enrichment.** Samples were resuspended in 80% acetonitrile and 1% TFA before $TiO_2$ enrichment. Each sample was subjected to complex TiOx enrichment (using a competitive modifier) using GL Biosciences $TiO_2$ tips and manufacturer-recommended protocols. All samples were frozen and lyophilized to dryness. Samples were resuspended in 100 uL of 1% TFA/2% acetonitrile with 1.25 fmol/µL of pre-digested yeast ADH and a sample pool QC (SPQC) was made from a small portion (10%) of each individual sample. 40% of each sample was then subjected to quantitative LC/MS/MS using an EvoSep One UPLC coupled to a Thermo Orbitrap Astral high resolution accurate mass tandem mass spectrometer (Thermo). Briefly, each sample loaded EvoTip was eluted onto a 1.5 µm EvoSep 150um ID x 15cm performance (EvoSep) column using the SPD30 gradient at 55C. Data collection on the Orbitrap Astral mass spectrometer was performed in a data-independent acquisition (DIA) mode of acquisition with a r=240,000 (@ m/z 200) full MS scan from m/z 380-980 (unbiased) or 380-1080 (phos) with a target AGC value of 4e5 ions. Fixed DIA windows of 4m/z (unbiased) or 5 m/z (phos) from m/z 380 to 980 (unbiased) or m/z 380 to 1080 (phos) DIA MS/MS scans were acquired in the Astral with a target AGC value of 5e4 and max fill time of 6 ms (unbiased) or 8 ms (phos). HCD collision energy setting of 27% was used for all MS2 scans.

**Quantitative Data Analysis.** Following two sets of UPLC-MS/MS analyses (18 test samples +3 SPQC samples) for each unbiased and phosphopeptide analysis, each dataset was imported into Spectronaut v20 (Biognosis)and relative peptide abundance was measured based on MS2 fragment ion area under the curve. The MS/MS data was searched against a SwissProt Human database (downloaded in Dec 2024), a common contaminant/spiked protein database (bovine albumin, bovine casein, yeast ADH, etc.), and an equal number of reversed-sequence “decoys” for false discovery rate determination. A spectral library was created from the individual samples using directDIA within Spectronaut (1% qvalue FDR). Pulsar database search parameters included fixed modification on Cys (carbamidomethyl), variable modification on Met (oxidation) and Ser/Thr, and Tyr (phosphorylation) with PTM localization enabled[17].

#### Immunofluorescence microscopy and live cell imaging

For immunofluorescence, cells were plated onto 12 mm fibronectin-coated (1 $\mu g/cm^2$) coverslips and cultured for 2 days. If needed, recombinant expression was induced with 1 µg/mL doxycycline for 24 hours prior to the experiment. Treatments included autophagy inhibition with 100 nM bafilomycin A for 24 hours (negative control with an equal volume of DMSO), stress with 0.25 mM Ars for 30 min (negative control with an equal volume of PBS), inhibition of CRM1-dependent nuclear export with 20 nM leptomycin B for 3 hours (negative control with an equal volume of ethanol), and 100 nM PMA for 10 min.

Cells were fixed with 4% paraformaldehyde (PFA) in PBS for 15 min at room temperature and quenched with 0.1 M glycine in PBS for 5 min. After three washes with PBS, cells were permeabilized with PBS, 0.1% Triton X-100 for 10 min and blocked with PBS, 5% normal goat serum, 0.1% Tween-20 for 1 hour. Primary antibodies were incubated in PBS, 1% BSA, 0.1% Tween-20 overnight at 4 °C. Cells were next washed with PBS three times and incubated with 1:500 diluted secondary antibodies: Anti-mouse IgG (H+L), F(ab')2 Fragment Alexa Fluor® 488 Conjugate (#4408, Cell Signaling) and Anti-rabbit IgG (H+L), F(ab')2 Fragment Alexa Fluor® 594 Conjugate (#8889, Cell Signaling). After three PBS washes, nuclei were stained with 300 nM DAPI and washed three times again. Coverslips were finally mounted on a slide with ProLong Glass Antifade Mountant (#P36982, ThermoFisher Scientific). Images were collected using either a Nikon Ti2-E automated inverted microscope with a NIS Elements software version 5.42.03, or a Zeiss LSM 880 Airyscan Confocal laser scanning microscope with a ZEN Black software version 2.3. Primary antibodies used for IF include: mouse anti-NRB1 monoclonal antibody (sc-130380, Santa Cruz Biotechnology, 1:500), and rabbit anti-YAP monoclonal antibody (#14074, Cell Signaling, 1:100).

For live cell imaging, nuclei were stained with 1 µg/mL of Hoechst 33342 in DMEM and incubated at 37 °C with 5% $CO_2$ for 15 min. After three washes with PBS, fresh Fluorobrite DMEM (ThermoFisher Scientific) supplemented with 10% FBS and GlutaMax (ThermoFisher Scientific) was added. Images were collected using either a Nikon Ti2-E automated inverted microscope with a NIS Elements software version 5.42.03, or a Zeiss LSM 880 Airyscan Confocal laser scanning microscope with a ZEN Black software version 2.3 both equipped with a live-cell maintenance system to keep samples at 37 °C with 5% $CO_2$.

#### SDS-PAGE and immunoblotting

For routine analysis, cells were grown in six-well plates and recombinant expression induced with 1 µg/mL doxycycline for 24 hours before the experiment. At confluency, cells were collected using 0.05% Trypsin, washed twice with PBS and then frozen at – 80 °C before processing. Cells were resuspended in 70 µL RIPA buffer (50 mM Tris-HCl, pH 8.0, 150 mM NaCl, 1% NP-40 equivalent, 0.1% SDS, 0.5% sodium deoxycholate) and incubated on ice for 30 min before centrifugation (20,000*g*, 20 min, 4 °C). Clarified lysates were then denatured with 4x Lemmli Buffer and 40 mM DTT at 80 °C for 5 min. Eluted samples from precipitation experiments were similarly denatured. Equal amounts of samples were resolved with SDS-PAGE and transferred to PVDF membranes for immunoblotting.

The primary antibodies used in this study were rabbit anti-RFP (#600-401-379, Rockland, 1:1000), HRP-conjugated streptavidin (#S911, Invitrogen, 1:1000), HRP-conjugated anti-GAPDH (#HRP-60004, Proteintech, 1:1000), mouse anti-ZO-1 (#33-9100, ThermoFisher Scientific, 1:1000), rabbit anti-ZO-2 (#2847, Cell Signaling, 1:1000), mouse anti-CDKL5 (#sc-376314, Santa

Cruz Biotechnology, 1:1000), mouse anti-MAPRE2/EB2 (#mab71717, Covalab, 1: 2000), rabbit anti-EB2 pS222 (#pab01032-P, Covalab, 1:2000), mouse anti-V5-tag (#80076, Cell Signaling, 1:1000). The secondary antibodies include HRP-conjugated anti-rabbit (#7074, Cell Signaling, 1:5000) and anti-mouse (#7076, Cell Signaling, 1:5000). All immunoblot images were collected using a Bio-Rad ChemiDoc MPimage system. All immunoblots were quantified with Image Lab 6.1 software. Uncropped gel images were included in the Source Data file, and the quantification were presented in **Supplementary Data 8**.

#### Microscopy

##### *Image analysis*

Nuclei, whole cells, and nucleoli were segmented with Cellpose 4.2.1.1[18] using custom Python scripts. Nuclei were segmented from the DNA channel (DAPI or Hoechst), whole cells from the cy3/mCherry and DNA channels together, and nucleoli from the NPM1-GFP channel within the nuclear mask. Cytoplasm was defined as the cell mask minus its nucleus, and nucleoplasm as the nuclear mask minus its nucleoli. Background was estimated for each image and channel as the mode of the pixel-intensity histogram and subtracted from every compartment mean before ratios were calculated.

The nuclear-to-cytoplasmic ratio was calculated per cell as (mean nuclear intensity - background) / (mean cytoplasmic intensity - background). Nucleolar enrichment was calculated within each nucleus as the ratio of mean nucleolar to mean nucleoplasmic intensity.

Nucleolar line profiles were measured in Fiji along 4.0 µm lines drawn across individual nucleoli, five cells per construct, and normalized to the mean intensity of the flanking nucleoplasm, taken as the outer 20% of each scan.

##### *Statistics*

Dishes were treated as independent replicates, with three dishes per condition. Per-cell values were summarized as the median of each dish, and conditions were compared across dish medians. In general, one-way ANOVA with Dunnet’s multiple comparison correction was used. Ratios were log-transformed before analysis, and two-factor designs were analyzed by two-way ANOVA.

##### *Isoform factorial model*

The four CDKL5 isoforms form a complete $2 \times 2$ design in the NLS1-containing segment of Ex11 and in Ex17, so the two elements were analyzed jointly. The response was log2 of the per-dish median N:C ratio, giving 12 points, three dishes per isoform, and 8 residual degrees of freedom. Both the full factorial model and the additive model were fitted by linear regression in R.

Effects are reported as the consequence of including each element, with CDKL5_3 (NLS1 absent, Ex17 absent) as the reference. Under the additive model, NLS1 inclusion increases N:C by 19.0% and Ex17 inclusion decreases it by 23.7%. In the full model, the interaction term is −4.6% (95% CI −9.8% to +0.9%; $P = 0.087$). The additive model reproduces all four isoform means to within 1.2% on the ratio scale. The interaction is reported as an estimate with its confidence interval rather than as a p-value, because with 8 residual degrees of freedom a non-significant interaction is not evidence of additivity; the claim is therefore bounded rather than accepted.

#### Proteomics: interactome

##### *Common statistical treatment*

Two independent proteomic experiments are reported: the proximity interactome of CDKL5–mT against free mT (TMTpro), and the comparison of wild-type with kinase-dead CDKL5-mT (label-free). They were acquired on different instruments, in different facilities, and quantified with different software, so acquisition and search parameters are given separately. The following applies to both.

All analyses were performed in R v4.6.0. Missing values were never imputed: a zero or absent intensity was treated as missing and propagated as such into every subsequent step. Peptides assigned to common contaminants were removed using an extended cRAP list of 201 accessions, which adds human-handling proteins, skin and cornified-envelope proteins, serum proteins, streptavidin (the affinity matrix), the mT bait fusion itself and endogenous biotin-dependent carboxylases; only proteins restricted to the contaminating source were removed. The accessions matched in each dataset are reported in the corresponding **Supplementary Data** files **1** and **3**.

Quantitative values were log2-transformed, centered within each feature by its own median, aggregated to the reporting level by median, and normalized by successive median centering of rows, columns and rows again, within each condition. Filtering always preceded normalization, so the medians were computed on the features actually analyzed.

Differential testing used limma v3.68.5 with empirical Bayes moderation on a two-group design fitted independently for each condition[19]. Ordinary and moderated p-values are both reported. Moderated p-values were converted to q-values by the Storey method (qvalue v2.44.0) within each condition[20]. The hit criterion throughout is $q \leq 0.05$ together with |log2 fold change| > 0.58.

Both experiments were also subjected to pre-ranked gene-set enrichment analysis (fgsea v1.38.0, eps = 0, seed 42) [21,22], but with different ranking statistics appropriate to the question each asks; those parameters are given in the relevant subsections. Annotation packages were org.Hs.eg.db v3.23.1, GO.db v3.23.1 and AnnotationDbi v1.74.0.

##### *Quantification and differential analysis of the proxiomes*

Reporter-ion intensities from the TMTpro 18-plex proximity-labelling experiments were processed as described under common statistical treatment, with the following specifics. Reversed target–decoy entries were removed alongside contaminants. Proteins were retained if identified by at least two peptides, including at least one unique peptide, and if at least 20% of their peptides were unique. Where no member of a peptide-sharing family met the 20% criterion, one member was kept as the group representative, chosen by the highest proportion of unique peptides and, where tied, the largest number of peptides. Spectrum-level intensities were centred within each spectrum and aggregated to protein level by the median.

Protein-level log2 fold changes between the CDKL5-mT bait and the free mT control were estimated with limma as above. Contrasts with fewer than two measured replicates in either group were reported as missing and were not imputed. Proteins were defined as proximal to CDKL5 by the joint criterion $q \leq 0.05$ and log2 fold change > 0.58.

The gene-set analysis of condition-dependent changes in this dataset ranks proteins by the change relative to the basal state and is described under ‘Gene-set analysis of condition-dependent changes in proximity’.

#### STRING network of the basal proxiome

High-confidence basal hits ($q \leq 0.05$, log2 fold change > 1) were mapped onto the STRING human interaction network (v11.5, taxon 9606) using STRINGdb (v2.24.0) with a minimum combined interaction score of 400[23]. Nodes with fewer than two edges were removed from the displayed network, retaining 107 of 164 proteins in the cytosolic dataset and 74 in the nuclear dataset. Node color encodes the representative GO cellular component term, and edge width encodes the STRING combined score. (the STRINGdb R package wraps STRING v11.5; the web-service analyses described below use v12.)

GO cellular component terms annotated to at least three proteins in each network were reduced to non-redundant representative terms by semantic similarity (rrvgo v1.24.0, Rel method, org.Hs.eg.db, threshold 0.6)[24,25]. Each protein was assigned to the representative term of its most specific annotated category; categories with fewer than three proteins were pooled as Unassigned. Network layout was computed per category.

Assignments were then curated. Four cytoskeletal terms (GO:0005856, GO:0005874, GO:0015629, GO:0015630) were forced to a common cytoskeleton representative. Twenty-three cytosolic and seven nuclear proteins were reassigned, collecting tight-junction, adherens-junction and desmosomal proteins into a single cell-junction category, defining a protein-homeostasis category from GO biological process, and setting the remainder to Unassigned. Each reassignment is listed with its original and curated term in **Supplementary Data 1**.

##### Domain enrichment analysis.

InterPro domain enrichment of the high-confidence basal networks was performed with the STRING web service (v12) against the whole human genome as statistical background[23,26]. Enrichment was ranked by the STRING signal metric, a weighted harmonic mean of the observed/expected ratio and −log(false discovery rate). The ten most strongly enriched non-redundant domains are shown, with false discovery rates as reported by STRING. The submitted gene lists are provided with the analysis code.

##### Cross-compartment comparison of cell–cell junction proteins.

All basal hits ($q \leq 0.05$, log2 fold change > 0.58) of the cytosolic and nuclear datasets were submitted separately to the STRING web service (v12)[23] and the resulting protein annotation tables filtered for the GO cellular component term cell–cell junction (GO:0005911). Of 345 cytosolic and 223 nuclear basal hits, 50 and 21 proteins respectively carried this annotation. The two sets were compared by Venn analysis with circle areas proportional to set size.

##### Gene-set analysis of condition-dependent changes in proximity.

For every quantified protein the change relative to the basal state was computed as Δ = log2FC(condition) − log2FC(basal). Proteins were ranked by Δ and tested by pre-ranked gene set enrichment analysis with fgsea (v1.38.0, eps = 0, fixed seed). All quantified proteins entered the ranking (1,779 cytosolic; 871 nuclear). Two analyses were performed, with multiple-testing correction applied to each separately.

The discovery analysis tested Gene Ontology Cellular Component terms. Gene sets were built from the analyzed proteins and restricted to 15–500 members. Terms annotated to more than 2,500 human genes genome-wide (org.Hs.egGO2ALLEGS) or with fewer than five ancestors in the GO graph were excluded, and terms were required to contain at least five proteins that were hits in at least one condition. Redundancy among significant terms was removed with fgsea::collapsePathways, followed by a rule in which terms were ordered by genome-wide annotation size with p-value as tie-break and discarded if they were an ancestor or descendant of a retained term, or if at least 70% of their leading-edge proteins were contained in one. Discarded terms and the reason for removal are reported in **Supplementary Data 2** (cytosolic) and **Supplementary Data 4** (nuclear). Each retained set was cross-checked with a competitive Wilcoxon rank-sum test comparing Δ of set members with all other quantified proteins. The Biological Process and Molecular Function branches were run identically and are reported in full in **Supplementary Data 2** and **Supplementary Data 4**.

The targeted analysis tested gene sets specified in advance: for the cytosolic dataset, the Tier 1 stress-granule and P-body lists of the RNA Granule Database[27] (rnagranuledb.lunenfeld.ca) and the autophagy gene list of the Human Autophagy Database (autophagy.lu); for the nuclear dataset, the Hippo signaling terms GO:0035329, GO:0035330 and GO:0035331, and four terms covering centromere assembly — CENP-A containing chromatin assembly (GO:0034080), inner kinetochore (GO:0000939), outer kinetochore (GO:0000940) and mitotic spindle assembly checkpoint signaling (GO:0007094). Membership was retrieved programmatically from org.Hs.eg.db by term identifier. Benjamini–Hochberg correction was applied across these tests only; no size or specificity filter was applied and results are reported irrespective of significance. Terms with fewer than three quantified members were reported as untested. GO:0000939 annotated none of the quantified proteins and its components are reported individually. All five quantified members of GO:0000940 are also members of GO:0007094. Full membership of each term is given in **Supplementary Data 4**.

A restricted secondary test was applied to the cytosolic reference sets and the nuclear centromere modules. Among proteins that were hits at basal, the median $\Delta$ of set members was compared with that of all other basal hits, separately for stress and recovery, for sets containing at least three basal hits. Significance was assessed by a permutation test on the difference in medians (20,000 permutations, seed 42), with the Wilcoxon rank-sum test reported alongside, and Benjamini–Hochberg correction applied across the tested sets within each contrast. One member of the outer kinetochore set was a basal hit, so that set was not submitted to this test.

Heatmaps display proteins that were hits in at least one condition, ordered by $|\Delta|$, with a minimum of six proteins per set and a maximum of fifty rows in total. Color encodes the log2 fold change in each condition; grey indicates that the protein was not a hit in that condition.

#### Proteomics: differential analysis of wild-type versus kinase-dead CDKL5

##### *Input, sample exclusion and detection rule*

All analyses used the facility’s raw peptide tables (96,575 peptides in the unbiased analysis; 4,192 phosphopeptides), in which a blank cell denotes a peptide not detected in that run. No missing value was imputed at any stage. One biological replicate was excluded before any differential test was run: replicate 1 of the kinase-dead recovery condition, which failed in both portions of the same streptavidin eluate, with 64% of peptides undetected in the unbiased analysis (sample 137837) and 87% in the phosphopeptide analysis (sample 137855), against 4–20% for every other sample. Recovery therefore has $n = 2$ in the kinase-dead arm; basal and stress are unaffected, and no other data were excluded. A peptide was kept only if detected at least once in each arm.

##### *Unbiased proteome*

Peptides were rolled up to protein level and tested as described under common statistical treatment. No protein reached $q \leq 0.05$ with |log2 fold change| > 0.58 in any condition. Proteins tested were 4,726 at basal, 4,659 at stress and 4,682 at recovery; the numbers passing an uncorrected $p \leq 0.05$ with the same fold-change threshold were 175, 216 and 170, that is 3.7%, 4.6% and 3.6%, at or below the 5% expected by chance. The per-protein comparison is reported as negative.

##### *Phosphoproteome*

Only phosphopeptides whose sites with a Spectronaut PTM localization probability above the confident threshold (Local2 = Y; 2,615 of 4,192) were tested. Phosphopeptides were rolled up to site level by protein and residue, taking the median across the peptides carrying that site. Normalization was performed on the phosphopeptide data. To separate a change in phosphorylation from a change in how much of that protein the bait had captured, each site was matched to its protein group in the unbiased analysis of the same streptavidin eluate (98.5% of sites matched) and a protein-corrected fold change was computed as the site log2 fold change minus the log2 fold change of its protein. Removing the protein signal before fitting instead, by subtracting each protein's normalized value in its paired channel from its sites, changes no conclusion: no site reaches $q \leq 0.05$ in any condition either way, the fold changes agree at $r =$ 0.93–0.97, and the sign of the fold change changes only for sites lying near zero (7, 0 and 2 of roughly 660 sites with |log2 fold change| > 0.58 at basal, stress and recovery). The per-site comparison is given in **Supplementary Data 7**.

No site reaches $q \leq 0.05$ with |log2 fold change| > 0.58 in any condition. Sites tested were 2,049 at basal, 1,836 at stress and 2,038 at recovery, of which 86 (4.2%), 147 (8.0%) and 75 (3.7%) reached a nominal $p < 0.05$. At basal and recovery, this is at or below the proportion a complete null produces, so the site-level analysis is uninformative rather than merely underpowered.

*Gene-set analysis*

Proteins were ranked by the limma moderated t and tested by pre-ranked gene-set enrichment analysis with fgsea. All quantified proteins entered the ranking and no cutoff was applied. Gene sets were built from the analyzed proteins and restricted to 15–500 members; terms annotated to more than 2,500 human genes genome-wide (org.Hs.egGO2ALLEGS) or lying fewer than five steps below the ontology root were excluded. Redundancy among significant terms was reduced for display with fgsea::collapsePathways, followed by merging of sets whose Jaccard index exceeded 0.5 or where at least 85% of the smaller set lay inside the larger; each family is named by its strongest member across the three conditions, so a family carries the same label in every panel. Benjamini–Hochberg correction was applied within condition. Cellular Component is the pre-specified primary branch; Biological Process and Molecular Function were run identically, declared secondary, and are reported in full in the **Supplementary Data**.

In the unbiased proteome, 52 Cellular Component terms at basal, 61 at stress and 25 at recovery reached significance. To test whether this reflected protein abundance rather than genotype, the ranking statistic was regressed on log10 summed detected peptide intensity by loess and the analysis repeated on the residuals: of 140 sets significant on the unadjusted ranking, 120 (86%) remained significant after adjustment, the normalized enrichment scores before and after correlated at $r = 0.997$, and no set changed sign. The same analysis applied to the phosphoproteome is essentially flat and no conclusion is drawn from it.

*CDKL5 activation-loop autophosphorylation*

Autophosphorylation of the activation loop was specified in advance as a positive control, since kinase-dead CDKL5 cannot phosphorylate its own activation loop. Y168 and Y171 are the only activation-loop sites with confident localization; T169 and T174 were removed by the localization filter before any testing. At this locus, the site-level roll-up pools a co-eluting precursor whose phosphate cannot be placed on either tyrosine of the TEY motif, so the activation loop was quantified from the uniquely localized precursor; both estimates are given in **Supplementary Data 7**. Phosphorylation of Y171 is higher in wild type in all three conditions (log2 fold change +1.65 basal, +1.42 stress, +1.23 recovery), as is Y168 (+2.05, +1.48, +1.62).

*CDKL5 consensus motif*

Quantified sites were scanned for the CDKL5 consensus R-P-X-S/T[28]. Sequence context was read from the full UniProt sequence at the annotated position rather than from the identified peptide, because the site lies at peptide position 1–3 for 20.7% of scorable rows and the upstream context then falls outside the peptide; sites whose UniProt residue did not match the one reported by the search engine were excluded. Of 2,058 sites with verified context, 24 carry the consensus, approximately 1.2% of those quantified.

No consensus site reaches even a nominal $p < 0.05$ in any condition; the smallest p-values obtained are 0.133, 0.112 and 0.153. Since the consensus accounts for about 1.2% of sites, roughly one such site per condition would be expected to clear that threshold by chance, so this is an absence of statistical power rather than a depletion. Tested as a class, which uses every consensus site rather than waiting for individual sites to cross a threshold, the motif does not shift either: the difference in median log2 fold change between consensus sites and all other quantified sites is +0.057 at basal, +0.141 at stress and −0.053 at recovery (permutation test, 20,000 draws: $p = 0.67$, 0.36 and 0.71). A basophilic control motif R-X-X-S/T and a proline-directed control S/T-P were tested identically and are reported in **Supplementary Data 7**. The motif analysis is reported as negative.

##### *Statistics and reproducibility*

All proteomic experiments comprised three biological replicates per group. No statistical method was used to predetermine sample size. Apart from the contaminant, decoy and peptide-level quality filters described above, the only data excluded were the two portions of a single failed streptavidin eluate: replicate 1 of the kinase-dead recovery condition of the wild-type versus kinase-dead experiment (samples 137837 and 137855), removed on missingness grounds before any differential test was run.

#### **IDR analysis**

##### *FINCHES interaction map and module boundaries of CDKL5_2*

The self-interaction map of the CDKL5 isoform 2 IDR (residues 298–1001; Ensembl ENST00000674046) was computed with FINCHES 0.1.3+3.gbe9269e using the Mpipi forcefield and a 15-residue window[1,29]. Exon coordinates were taken from Ensembl (GRCh38) and mapped to protein residues, a split-codon residue being assigned to the upstream exon.

Chemical transitions were located with an insulation score, as used for domain calling in Hi-C maps[30,31]: at each position, the mean predicted interaction ($\varepsilon$) between the fifteen windows upstream and the fifteen downstream. The score was defined for residues 320–979, which contain all eight exon edges of the IDR.

Module boundaries were local minima with topographic prominence $\geq 0.25\ \varepsilon$ and at least 6 residues apart, the more prominent being kept where two lay closer. This gave 13 boundaries. The prominence cut-off is 3.5 times the residue-to-residue SD of the curve ($0.072\ \varepsilon$) and removes 46 of the 59 minima (median prominence $0.02\ \varepsilon$); it was fixed before this analysis. It yields one boundary per ~51 residues, against a median exon segment of 40 residues; cut-offs of 0.5 and $1.0\ \varepsilon$ give one per 73 and 132 residues.

##### *Coincidence of exon edges with module boundaries*

An exon edge was taken as the last residue of the upstream exon and counted as coinciding with a boundary lying within ±3 residues. The tolerance allows for split codons at three of the eight edges, the arbitrary choice of upstream or downstream residue, and the insulation score being defined between residues rather than at one. Around 13 boundaries, ±3 residues covers 13.8% of the analyzable region.

Three null models were used. (i) The observed number of boundaries placed at random in residues 320–979 under the same spacing rule (10,000 draws). (ii) Boundaries fixed, exon segments re-laid in random order with their lengths preserved (100,000 draws). (iii) Boundaries fixed, the whole set of exon edges translated with wrap-around (all 660 shifts, exact). Nulls (ii) and (iii) leave the interaction map untouched, preserving the uneven spacing of the boundaries. p is the fraction of replicates with at least the observed number of coincidences, computed as $(k+1)/(n+1)$ for (i) and (ii) and exactly for (iii).

Five of the eight edges fell within ±3 residues of a boundary, against 1.1–1.4 expected: $p = 0.0014$, 0.0019 and 0.0091, respectively.

##### *Chemistry of the module boundaries*

The 15 residues on each side of every boundary were compared for amino-acid composition (total-variation distance between composition vectors; primary measure), net charge per residue ($NCPR = (K + R - D - E)/15$)) and fraction of charged residues (FCR). Means over the 13 boundaries were compared with 10,000 random sets of 13 positions drawn under the same spacing rule (one-sided; $(k+1)/(n+1)$). The plan was fixed before the test.

Composition did not differ from that at random positions (0.513 vs 0.524; $p = 0.68$), nor did FCR ($p = 0.80$), but the change in net charge did ($|\Delta NCPR|$ 0.226 vs 0.138; $p = 0.003$). A charge-only map, built as the product of the NCPR of each pair of 15-residue windows, reproduced much of the FINCHES signal ($r = 0.70$ between maps, $r = 0.64$ between insulation profiles).

##### *Exon structure and net charge in kinase IDRs*

474 reviewed human kinases (Pfam PF00069 or PF07714) were retrieved from UniProt and disorder predicted with metapredict V3 (threshold 0.5, minimum IDR 12, minimum folded domain 50, gap closure 10)[32]. A kinase was kept if its longest disordered stretch outside the kinase domain reached 100 residues, giving 221 kinases; within these, every disordered stretch of at least 80 residues was then analyzed as a separate IDR. Ensembl canonical-transcript exons were mapped to UniProt coordinates and checked by translation; KSR1, CAMK2G and OBSCN had no matching isoform and were dropped. After clipping exons to each IDR, 266 IDRs had at least two exon segments, complete exon tiling and at least one charged residue. CDKL5, already examined, was excluded and analyzed separately as an exploratory case.

Residues were charged as above (K, R = +1; D, E = −1; others 0). The primary statistic was the fraction of per-residue charge variance explained by exon membership (one-way ANOVA $R^2$); the secondary was the mean $|\Delta NCPR|$ across exon edges, using 15-residue windows and only edges with both windows inside the IDR. Statistics were averaged over IDRs and compared with 10,000 randomized exon layouts, the sequence held fixed and either the exon order shuffled (lengths preserved), or the layout rotated circularly (segment sizes and edge spacing preserved); every IDR was randomized independently in each replicate (seed 42). p-values are one-sided, $(k+1)/(n+1)$. The analysis was stratified by fraction charged residues, FCR($\geq 0.25$ vs $< 0.25$; [33]), predicting a larger effect in more highly charged IDRs. The plan, including the decision rule (primary statistic $p < 0.05$ under both nulls), was fixed before the run.

Exon membership explained more charge variance than randomized layouts ($R^2$ 0.033 vs 0.028 and 0.027; $p = 1 \times 10^{-4}$ under both nulls, the minimum attainable), and net charge changed more across real than randomized edges ($|\Delta NCPR|$ 0.169 vs 0.155 and 0.152; $p = 0.0013$ and 0.0003; 255 IDRs). Both FCR strata showed the effect, but it was not larger in the more charged one (R2 1.15–1.19-fold for FCR $\geq 0.25$, $n = 121$; 1.19–1.28-fold for FCR $< 0.25$, $n = 145$), so the stratification prediction failed. Twelve of the 266 IDRs were individually significant under both nulls, consistent with chance: the coupling is a population-level tendency rather than strong charge modularity in single proteins.

##### *VastDB*

Percent-spliced-in (PSI) values for the CDKL5 exon 17 cassette event (VastDB event ID HsaEX0014401) were downloaded from VastDB[3] (human assembly hg38) and are reported as published, without recalculation. The event spans chrX:18,623,879–18,624,001 (hg38) and is 123 bp long. It was retrieved at the lowest read-coverage stringency, which returns all 145 RNA-seq samples irrespective of coverage.

VastDB returns a coverage flag for each sample. Samples flagged N or VLOW have insufficient junction coverage for the event to be called and are returned with PSI = 0, which denotes an uncallable rather than a skipped exon; these were excluded (67 of 145 samples), leaving 78 samples flagged OK, SOK or LOW. LOW-coverage samples are shown as open symbols.

The figure shows a selection of 17 tissue and cell groups, pooling related VastDB subgroups: digestive tract (colon, stomach, small intestine), cortical neurons (neurons and the KCl stimulation series), glia/NPC (astrocytes, oligodendrocytes, microglia, neural progenitors) and placenta (placenta and placental epithelium). Each symbol is one sample and the bar is the group mean. Peripheral and neural tissues are colored differently.

##### *GTEx*

Read support for the three junctions flanking exon 17 was obtained from the GTEx portal (v8)[2] for 54 tissues: junctions 16→17 and 17→18 (inclusion) and 16→18 (skipping). Junction values are those displayed by the portal. PSI was computed per tissue as the mean of the two inclusion junctions divided by that mean plus the skipping junction.

The figure shows the seven tissues with any inclusion reads together with four brain regions. The total junction units supporting each value are printed beside it, since coverage at this locus is low: inclusion reads were detected in 7 of the 54 tissues, and 5 tissues had no reads on any of the three junctions.

##### *Conformational ensemble of the CDKL5 IDR*

Conformational ensembles were generated with the residue-level coarse-grained model CALVADOS (calvados v0.9.0) running on OpenMM 8.3.1, in which each residue is one bead placed at its centre of mass. Simulations used the 960-residue human CDKL5 isoform (UniProt O76039), with the kinase domain defined as residues 1–297 and the IDR as residues 298–960. All simulations were run at 298 K, 0.15 M ionic strength and pH 7.4 with charged termini, using a Langevin middle integrator (friction 0.01 $ps^{-1}$, 10 fs time step). Full-length CDKL5 was simulated with the CALVADOS 3 parameters in a 70 nm cubic periodic box, starting from the AlphaFold model AF-O76039-F1. The kinase domain was held folded by harmonic Gō-type restraints between residue pairs within 0.9 nm in the model, scaled by pLDDT and predicted aligned error (force constant 15 kJ $mol^{-1}$ $nm^{-2}$); all 1,394 restrained pairs lay within residues 12–305, leaving the IDR unrestrained. Three independent replicas were run (72.7, 61.1 and 61.6 ns; frames every 30 ps), and the first 10% of each was discarded. The isolated IDR (residues 298–960) was simulated separately with the CALVADOS 2 parameters in a 60 nm box; four independent replicas were run, the first 10 ns of each was discarded, and frames 0.2 ns apart were pooled into an ensemble of 751 conformations. Trajectories were analyzed with mdtraj. We computed the mass-weighted radius of gyration, the end-to-end distance, and the apparent scaling exponent ν from a fit of root-mean-square inter-residue distance against sequence separation ($|i-j|$ = 30–530). Conformational heterogeneity of the isolated IDR was summarized by principal component analysis of inter-residue distances (every fifth residue) followed by k-means clustering ($k = 5$).

##### *Kinome-wide analysis of C-terminal disorder and brain-biased expression.*

Reviewed human kinases assigned to the UniProtKB “protein kinase superfamily” were retrieved with their domain annotations. The C-terminal boundary of the last annotated protein kinase domain defined the kinase-domain end; entries lacking an annotated kinase domain were excluded. Predicted intrinsically disordered regions were obtained from the human IDR table of the GIN resource (MobiDB-lite consensus regions ≥30 residues; Ruff, King et al., 2026). For each kinase, we calculated the cumulative number of disordered residues C-terminal to the kinase domain and the total number across the protein. The C-terminal measure could include multiple disordered segments and did not require a single continuous IDR[34].

Expression data were obtained from the Human Protein Atlas tissue RNA consensus dataset (nTPM) and single-cell type-group dataset (nCPM). UniProt accessions were mapped to Ensembl genes using the HPA annotation table. Kinases lacking expression data in either dataset were excluded, leaving 486 kinases. Those with ≥300 predicted disordered residues C-terminal to the kinase domain formed the long-tail group ($n = 43$, including CDKL5); the remaining kinases formed the comparison group ($n = 443$). Of the comparison kinases, 26 contained ≥300 disordered residues outside the C-terminal tail[35].

For each kinase, a pooled “brain” expression value was defined as the maximum nTPM across eight central nervous system tissues: amygdala, basal ganglia, cerebellum, cerebral cortex, hippocampal formation, hypothalamus, midbrain and spinal cord. The pooled “neural cells” value was the maximum nCPM across neuronal and glial cell-type groups. A kinase was classified as having highest or near-highest brain expression when its pooled brain value was ≥85% of its maximum expression across all tissues. It was classified as highest in neuronal or glial cells when its pooled neural-cell value was its highest cell-type-group value. Both criteria were applied identically to the long-tail and comparison groups, with the latter defining the kinome background frequency.

Group proportions were compared using two-sided Fisher’s exact tests, with odds ratios and 95% confidence intervals. To account for differences in protein length (median 1,244 versus 616 residues), each expression outcome was modeled by logistic regression with tail status and $\log_{10}$ protein length as predictors. A second model additionally included $\log_{10}$ total disordered residues. Associations were also evaluated using Cochran–Mantel–Haenszel tests stratified by protein-length quintile. The association with disorder position was examined by comparing the long-tail group with the 26 kinases containing ≥300 disordered residues outside the tail.

#### *Data and code availability*

Data and code are available at https://github.com/LaskerLab/cdkl5_2026. The repository includes the FINCHES interaction matrix; CDKL5 sequence and exon coordinates; kinase sequences, IDR boundaries and exon maps; analysis scripts; per-edge, per-position and per-IDR results; null-model summaries; run logs; and figures. It also contains the downloaded VastDB PSI and GTEx junction tables, the script used to generate both panels, per-sample and per-tissue results, and the corresponding run log.

#### *IDR analysis: identification of SLIMs*

##### Ortholog retrieval and alignment

CDKL5 orthologs were retrieved from UniProt for eleven jawed vertebrates[36]; six returned a full-length sequence and were used*: Gallus gallus* (A0A8V0XE90), *Apteryx mantelli* (A0ABM4EKD1), *Mus musculus* (full-length isoform 2), *Danio rerio* (B9X2H6), *Xenopus tropicalis* (A0A8J1J6B5) and *Salmo trutta* (A0A674DP35). Up to eight isoforms per species were retrieved and the one sharing the most identical residues with the human reference was retained; sequences shorter than 70% of the reference were discarded. Human CDKL5 isoform 2 (O76039-2, 1001 aa) served as the reference and all coordinates refer to it. Orthologs were aligned pairwise to the reference by global Needleman-Wunsch alignment with affine gaps (BLOSUM62, gap open −11, gap extension −1, the BLASTP defaults), implemented in Python; each column therefore corresponds to a human residue, and per-residue identity is the fraction of orthologs matching that residue. Kiwi lacks exon 17 in all available isoforms; ortholog coverage is reported for each island.

##### Conserved island calling

Identity was smoothed with a 7-residue median filter. Every 12-residue window of the disordered region (residues 298-1001) was ranked by mean smoothed identity, then extended outward while neighboring smoothed identity remained at least equal to that window's own mean. Abutting islands were merged and the top twenty non-overlapping regions retained, giving 19 islands covering 268 residues (38% of the region). Experimentally validated elements take no part in calling or scoring; all seven fall inside an island.

##### Short linear motif identification

All 353 ELM classes were scanned across the whole disordered region[37]. For each match, the residues permitted at every position were measured by substituting all twenty amino acids and recording those that still gave a match of the same length at the same start; a position was defined as specified when no more than half the alphabet was permitted. A motif was retained when every specified position lay within an island, wildcard positions being unrestricted[38]. Of 354 matches,

125 passed, reducing to 109 after collapsing overlapping matches of the same class and forming 20 sites. Chance expectation was the ELM class probability multiplied by the 268 island residues. Sites were represented by their rarest binding or targeting class (LIG_, TRG_), and retention required an expectation at or below 0.342 (i.e. that of NLS1, the weakest validated element) for both the site and the class. Nine sites met this threshold, seven of which carry a validated element. The MLH1 MIP box was excluded from the list of known elements while the interaction was untested, took no part in island calling, motif scoring or threshold setting, and was returned as the rarest motif among the twenty sites (expected 0.017), invariant at all three specified positions across six orthologs. The interaction has since been independently confirmed[5].

##### Proximity partner lookup

Retained classes were mapped to their cognate protein families using a curated table (**Supplementary Data 5**) in which each family is marked as completely or partially enumerated, and looked up in the basal cytosolic and nuclear proximity hit lists. Because the relevant families contain one or two genes, and because proximity labelling shapes the detected proteome itself, presence is reported without a statistical test. Nuclear transport receptors were excluded because the proximity constructs carry an exogenous nuclear localization or export signal.

##### Software and data availability

Analyses used Python 3.13.13 with NumPy 2.5.2 and Matplotlib 3.11.1. Motif definitions and instances were taken from the ELM resource, download version 1.4; sequences were retrieved from UniProt in October 2026.
